# Scalable direct mapping of signal-transduction dynamics using protein-assembly recorders

**DOI:** 10.64898/2026.11.25.769157

**Authors:** Chang Woo Song, Yimei Wang, Jiaxi Lu, Zuohan Zhao, Yuqing Yan, Ruizhe Xu, Jonathan B. Grimm, Yongzhi Sun, Luke D. Lavis, Dwight E. Bergles, Dingchang Lin

## Abstract

The timing and coordination of signaling events within signal-transduction cascades shape cellular behavior. Protein-assembly recorders empower signaling dynamics study by scalable spatiotemporal mapping of downstream transcriptional outputs, yet we still lack a general mechanism to directly write signal-transduction dynamics. Here we introduce SPLITR, a modular strategy that writes protein-protein interactions and associated signaling dynamics directly into growing protein assemblies for retrospective readout, through proximity-mediated split-intein trans-splicing and reconstitution of assembly-competent reporters. SPLITR achieves up to 334-fold dynamic range in a membrane-tethered configuration and functions across structurally distinct scaffolds. Ca^2+^ and multiple kinase activities can be recorded using validated sensing modules. In cultured cells, Ca^2+^ and protein kinase A (PKA) recorders retain transient stimulation events and report signal activation with negligible latency and sub-hour temporal error. In mouse tumors, SPLITR preserves chemically evoked Ca^2+^ activity and resolves its timing. Multiplexed Ca^2+^ and PKA recording writes two signaling histories within a shared scaffold. Coupling the multiplexed recorder to automated laboratory enables scalable profiling of a compound library, revealing differences in response amplitude and temporal features. SPLITR extends assembly recording from transcriptional outputs to molecular interactions and interaction-mediated signaling, unlocking scalable tracking of a broad panel of signal-transduction dynamics in space and time.

## Introduction

Cells coordinate physiological functions through intricate and interconnected signal transduction cascades, in which information is encoded in transient changes in the amplitude and timing of activity at individual pathway nodes^1–3^. A broad range of genetically encoded and chemigenetic tools has been developed and substantially expanded access to these dynamics^4,5^. Real-time fluorescent biosensors provide direct temporal tracking of diverse transient signals including neurotransmitters^6–9^, second messengers^10–15^, kinase activities^16–18^, and metabolites^19,20^. Signal integrators such as CaMPARI, FLARE, FLiCRE, and KINACT^21–24^, together with chemical-labeling approaches such as Caprola and Kinprola^25–27^, convert signal-transduction dynamics into persistent marks for endpoint analysis. These tools have gained broad applications in biological and biomedical research, greatly advancing our understanding of health and disease. Despite the promise, real-time sensing necessitates continuous or repeated optical monitoring, which constrains field of view, tissue coverage, imaging depth, and tracking duration. The integrators and chemical-labeling approaches demonstrate large-scale access to broad tissue regions and preserve activity history during defined periods, but generally compress temporal dynamics into cumulative readouts within each time window.

Protein-assembly recorders offer a promising complementary strategy for scalable, cell-resolved analog recording of signaling dynamics across space and time. These systems use filamentous or particulate intracellular assemblies to encode the dynamic histories of individual cells as fluorescent patterns for retrospective readout^28–32^. As they are genetically encodable and can be read at the endpoint, they can be deployed in virtually all cells of interest within intact tissues and organs while preserving the spatial context of signaling history^30,31^. However, existing protein-assembly recorders have largely relied on transcription-based reporting, in which signal activation drives expression of reporter modules for subsequent incorporation into the recorder. This architecture is effective for capturing transcriptional states, but it reports downstream consequences rather than the biochemical dynamics propagating through a signal transduction cascade (**Fig. 1a**). Using reporter expression as a proxy for upstream signals introduces substantial delays associated with transcription and translation, and may obscure pathway-specific dynamics when multiple inputs converge on a shared transcriptional output. To date, methods that directly write upstream signal-transduction dynamics within protein-assembly recorders have not been established.

**Fig. 1.**
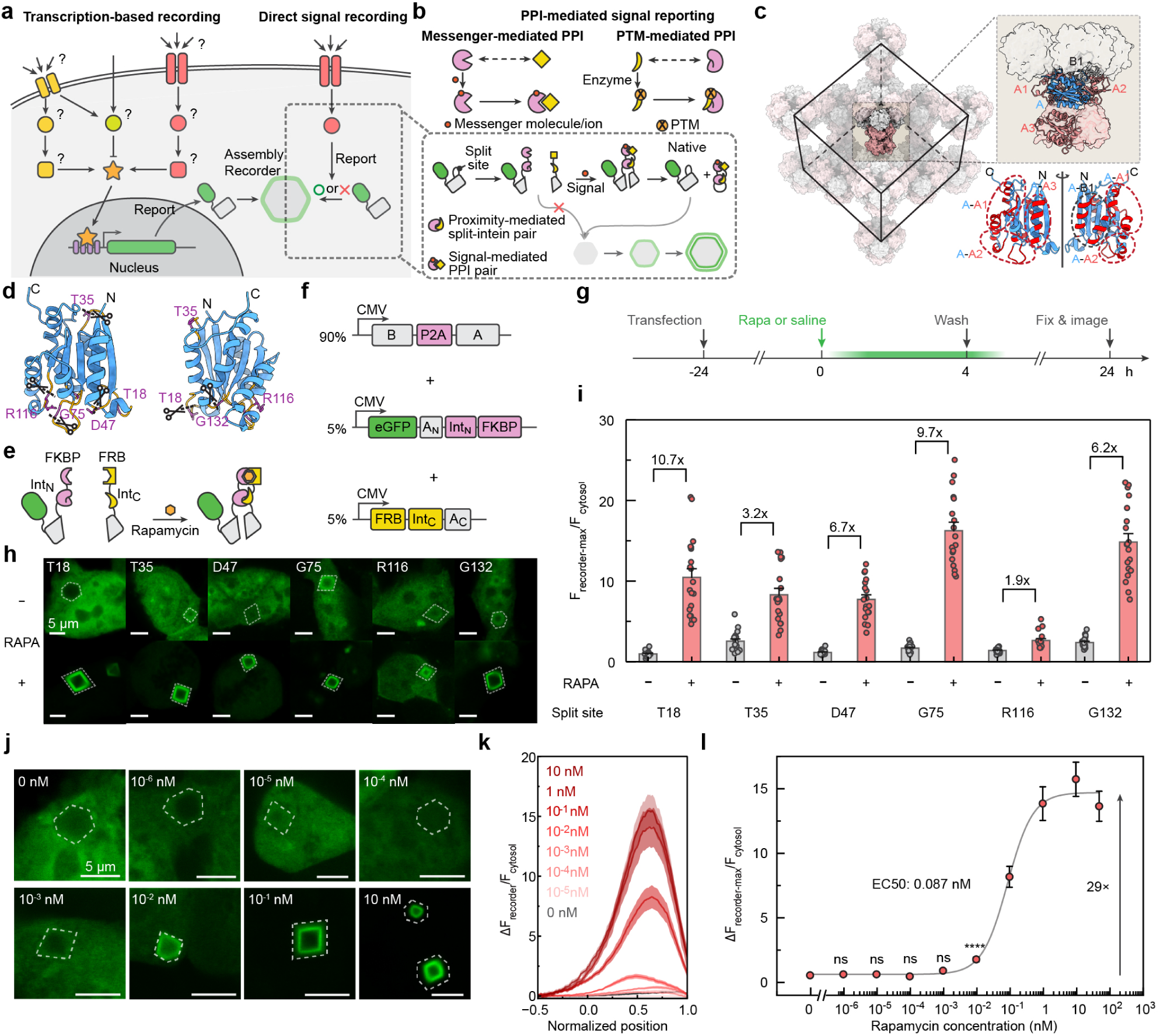
Design and characterization of SPLITR. **a,** Schematic comparing transcription-based recording with direct recording of signal-transduction dynamics. Signal-dependent protein-protein interactions (PPIs) couple biochemical dynamics in signal transduction cascades to reporter incorporation into a growing protein assembly without a transcriptional intermediate. **b,** SPLITR reporting mechanism for messenger-mediated and post-translational modification (PTM)-mediated PPIs. Signal-dependent PPI brings the two fragments of a split intein into proximity, enabling protein trans-splicing to reconstitute an assembly-competent reporter subunit. **c,** Structural model of the GEMINI assembly and magnified views of contacts between neighboring A-A and A-B subunits. **d,** Candidate split sites T18, T35, D47, G75, R116 and G132 mapped onto the structure of subunit A. **e,** Schematic of rapamycin-induced FKBP-FRB dimerization as a model PPI system for SPLITR reporting. **f,** DNA constructs for testing SPLITR through transient transfection. A_N_ and A_C_ denote the N- and C-terminal fragments of subunit A; Int_N_ and Int_C_ denote the N- and C-terminal intein fragments. **g,** Experimental procedure for rapamycin stimulation. **h,** Representative fluorescence images of recorders with or without rapamycin (RAPA) for each split site. Dashed outlines indicate the particles. Scale bars, 5 μm. **i,** Comparison of particle-to-cytosol fluorescence ratios for the six split sites, with and without rapamycin. (n= 19, 19, 18, 19, 17 and 19 particles without rapamycin and n= 20, 19, 18, 18, 17 and 19 particles with rapamycin for the T18, T35, D47, G75, R116 and G132 split sites, respectively) Bars: mean; whiskers: SEM. **j,** Representative fluorescence images of recorders at various rapamycin concentrations. Scale bars, 5 μm. **k,** Fluorescence profiles of recorders at the indicated rapamycin concentrations, plotted against normalized radial position. Solid lines: mean; shaded areas: SEM. (n= 20, 15, 12, 14, 20, 21, 16 and 14 particles for 0, 10^-5^, 10^-4^, 10^-3^, 10^-2^, 10^-1^, 1 and 10 nM rapamycin groups, respectively). **l,** Rapamycin dose response of the recorded fluorescence signal, with a fitted half-maximal effective concentration (EC50) of 0.087 nM and a 29-fold dynamic range. (n= 18, 17, 16, 15, 14, 19, 19, 18, 20 and 21 particles for 0, 10^-6^, 10^-5^, 10^-4^, 10^-3^, 10^-2^, 10^-1^, 1, 10 and 50 nM rapamycin groups, respectively). Circles: mean; error bars: SEM. Significance was determined using a two-sided Dunnett’s multiple-comparisons test: not significant (ns) P ≥ 0.05 and ****P < 0.0001. EC_50_ values were determined by fitting dose–response curves with a four-parameter logistic (4PL) model.

Here, we address this technological gap by introducing **Signal-dependent Protein Ligation for Interaction-Triggered Recording (SPLITR)**, a modular strategy that couples signal-dependent protein-protein interactions (PPIs) directly to protein-assembly recording. We rationally divided the reporter module into two fragments that cannot independently incorporate into the recorder scaffold and fused each to a complementary proximity-mediated split-intein fragment and one member of a signal-responsive PPI pair. Signal-induced association brings the intein fragments intro proximity, triggering rapid protein trans-splicing to reconstitute intact, assembly-competent reporters that incorporate into the growing scaffold as a durable record of the signal (**Fig. 1a**). Regulated PPIs serve as a general molecular language in biology underlying key steps in signal transduction, including receptor activation^33^, effector recruitment^34^, conformational switching^35^, second-messenger sensing^36,37^, and kinase-substrate recognition^38^. Their broad use as the sensing mechanism in genetically encoded biosensors provides a rich toolkit for coupling diverse signal-transduction dynamics to permanent molecular records^4,5^. Using FC1 as a model scaffold, cytoplasmic SPLITR exhibited a 29-fold response upon activation, whereas a membrane-tethered version achieved a dynamic range up to 334 folds. SPLITR preserves signal timing with negligible signal-dependent reporting latency and sub-hour temporal precision. Its modular architecture accommodates diverse PPI-based sensing modules for recording a broad panel of signals including Ca^2+^ dynamics and kinase activities (**Fig. 1b**), and functions across structurally distinct recorder scaffolds in a plug-and-play manner. We further demonstrated in vivo recording of chemically evoked Ca^2+^ events and their timing in mouse melanoma tumors. Multiplexing Ca^2+^ and PKA recording enabled simultaneous recovery of both signals within a shared temporal reference frame. Finally, we advanced SPLITR into an automated, scalable platform for multiplexed single-cell pharmacodynamic profiling that recovered response amplitudes and temporal profiles across a sizable compound library, offering a combination of high throughput and detailed temporal readouts that is otherwise challenging to achieve.

## Results

### Structure guided design and characterization of SPLITR

To establish SPLITR, we first sought to identify split sites that would prevent incorporation of reporter fragments before signal activation while permitting recovery of assembly competency after activity-induced ligation. As ordered protein assemblies depend on the precise geometry of multivalent interaction interfaces^39,40^, we reasoned that splitting an assembly subunit at an appropriate position would disrupt the structural continuity and interfacial integrity required for scaffold incorporation, whereas proximity-dependent trans-splicing would restore the intact subunit and its ability to enter the growing recorder.

We used FC1, a two-component protein-assembly recorder we recently developed, as a model scaffold to establish and evaluate SPLITR^30^. FC1 particles form through hierarchical assembly of O3-33 octahedral protein cages into a three-dimensional lattice^41^. Within each cage, the A subunit contacts neighboring A and B subunits, while an additional A–A contact connects adjacent cages and propagates the lattice (**Fig. 1c**). As the A subunit participates in both cage formation and lattice extension, we reasoned that its incorporation into growing lattice is more sensitive to structural perturbation and thus selected it to construct the split reporter. Candidate split sites were selected from solvent-exposed loops to minimize disruption of crucial secondary structures for subsequent reconstitution. We identified six sites, T18, T35, D47, G75, R116 and G132, for experimental screening (**Fig. 1d**). Each variant is named after the residue immediately preceding the split; for example, T18 denotes a split between T18 and A19. AlphaFold3 models of the corresponding fragments and reconstituted subunits provided a structural framework for evaluating the structural characteristics of the split variants^42^ (**Fig. S1**).

We next established the proximity-dependent ligation module using rapamycin-induced FKBP–FRB dimerization as a model input^43^ (**Fig. 1e**). Two fusion proteins were constructed: one comprising the GFP-tagged N-terminal fragment of A (A_N_), the N-terminal intein fragment (Int_N_), and FKBP; and the other comprising FRB, the C-terminal intein fragment (Int_C_), and the C-terminal fragment of A (A_C_). Using T35 as an initial test site, we compared three existing proximity-mediated caged split-intein systems^44–46^. Among the three, NrdJ-1-based caged split intein exhibited the largest fold change of 10.6× in rapamycin-dependent GFP incorporation. (**Fig. S2**). The large response could be attributed to its nearly scarless splice junction that introduces least conformational alteration in reconstituted reporters and thus their more efficient scaffold incorporation^45^. We therefore chose the NrdJ-1-based caged split intein for SPLITR construction.

With this intein configuration, we screened the six split sites by co-expressing both reporter fragments at an approximately equimolar ratio; label-free A and B subunits were co-expressed to support continued recorder growth (**Fig. 1f**). At 24 h after transient transfection, cells were exposed to rapamycin for 4 h, washed and imaged 24 h after stimulation onset (**Fig. 1g**). All six variants showed increased recorder-associated GFP after stimulation, indicating the robustness of the SPLITR reporting strategy (**Fig. 1h**). To compare their performance, we normalized the maximum GFP intensity within recorders (F_recorder-max_) to their surrounding cytoplasmic fluorescence (F_cyto_). In this measure, T18 and G75 exhibited the largest fold increases among all, at 10.7-fold and 9.7-fold, respectively (**Fig. 1i**). T18 also showed lower basal incorporation and was therefore selected for further establishment of SPLITR.

We then characterized the dose-dependent response in the single-particle recording setting. Increasing rapamycin concentrations produced progressively brighter GFP bands within individual recorders (**Fig. 1j**). Radial fluorescence profiles were used to quantify the recorded signal as ΔF_recorder_/F_cyto_, where ΔF_recorder_ is the fluorescence difference between the designated radial location and the particle core. ΔF_recorder-max_ therefore defines the difference between the band maxima and the particle core. This measurement isolates signal-dependent band contrast from basal core fluorescence and quantifies the single-particle-level recording performance. The results exhibited clear dose-dependent increase, with an EC_50_ of 0.087 nM and a dynamic range of 29 folds (**Fig. 1k,l**). Collectively, the results demonstrate SPLITR effectively restored the incorporation capability of reporter modules and converted the model interaction into a spatially localized record.

### Membrane targeting enhances recording performance

Although cytoplasmic SPLITR (cSPLITR) characterized above already supported robust signal-dependent incorporation with large dynamic range, diffuse cytoplasmic GFP signal from unincorporated reporters complicated particle identification and analysis, while split variants usually retained low but visible signal-independent reporter incorporation. We reasoned that sequestering the GFP-containing reporter fragment at the plasma membrane could further boost the SPLITR performance by lowering cytoplasmic background for easier recorder localization and analysis, and reducing reporter-recorder colocalization for minimal background incorporation. Membrane tethering could also increase the local concentration of the tethered fragment and facilitate encounters with its interaction partner. We therefore appended a CAAX motif to the GFP-containing reporter fragment to generate membrane-tethered SPLITR (mSPLITR). Following stimulation, the GFP–A reporter reconstitutes at the membrane and is released into cytoplasm for incorporation into the recorder (**Fig. 2a**).

**Fig. 2.**
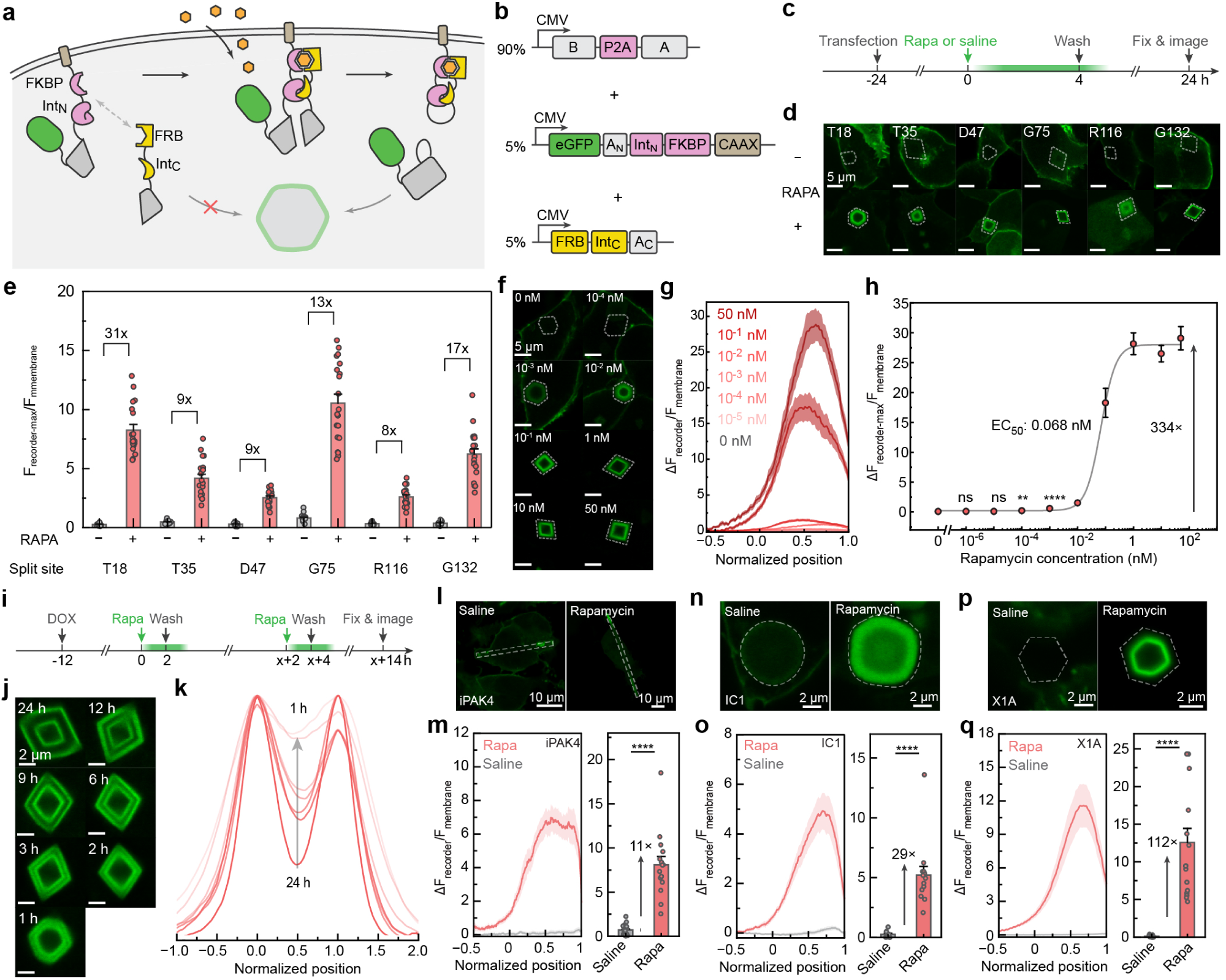
Membrane targeting enhances SPLITR reporting performance. **a,** Schematic of rapamycin-responsive reporting of membrane-targeted SPLITR (mSPLITR). A CAAX motif tethers the GFP-containing reporter fragment to the plasma membrane; rapamycin-induced association with the cytoplasmic fragment enables protein trans-splicing and release of the reconstituted reporter subunit for incorporation into the recorder scaffold. **b,** DNA constructs for testing mSPLITR through transient transfection. **c,d,** Experimental procedure (**c**) and representative fluorescence images (**d**) for comparing the six split sites with and without rapamycin (RAPA). Cells were transfected 24 h before stimulation, exposed to rapamycin or saline for 4 h, washed and fixed at 24 h. Dashed outlines indicate recorders. Scale bars, 5 μm. **e,** Comparison of particle-to-membrane fluorescence ratios for the six split sites, with and without rapamycin. (n= 19, 19, 19, 20, 18 and 19 particles without rapamycin and n= 19, 20, 18, 20, 19 and 20 particles with rapamycin for the T18, T35, D47, G75, R116 and G132 split sites, respectively) Bars: mean; whiskers: SEM. **f,** Representative fluorescence images of recorders at the indicated rapamycin concentrations. Scale bars, 5 μm. **g,** Fluorescence profiles of recorders at the indicated rapamycin concentrations, plotted against normalized radial position. Solid lines indicate the mean, and shaded regions represent SEM. (n= 14, 12, 13, 10, 12, 12 and 12 particles for 0, 10^-5^, 10^-4^, 10^-3^, 10^-2^, 10^-1^ and 50 nM rapamycin groups, respectively) **h,** Rapamycin dose response of the recorded fluorescence signal, with a fitted EC50 of 0.068 nM and a 334-fold dynamic range. (n= 13, 11, 11, 12, 10, 11, 11, 12, 12 and 12 particles for 0, 10^-6^, 10^-5^, 10^-4^, 10^-3^, 10^-2^, 10^-1^, 1, 10 and 50 nM rapamycin groups, respectively). Circles: mean; error bars: SEM. EC_50_ values were determined by fitting dose–response curves with a four-parameter logistic (4PL) model. **i,** Experimental procedure for recording two rapamycin pulses. A first 2-h pulse was introduced at t = 0 h and a second 2-h pulse at t = x+2 h; cells were fixed at t = x + 14 h. **j,k,** Representative recorders reporting two rapamycin pulses at the indicated intervals (**j**), and the corresponding fluorescence profiles (**k**) (n= 8, 7, 18, 11, 15, 9 and 15 particles for 1, 2, 3, 6, 9, 12 and 24 hr, respectively). Scale bars, 2 μm. **l,m,** Representative images of iPAK4-based mSPLITR (split after F40) with saline or rapamycin treatment (**l**), and the corresponding fluorescence profiles and signal quantification (**m**). (n= 21 and 15 particles for without and with rapamycin, respectively). Scale bar**s,** 10 μm. **n,o,** Representative images of IC1-based mSPLITR (split after L17) with saline or rapamycin treatment (**n**), and the corresponding fluorescence profiles and signal quantification (**o**). (n= 10 and 16 particles for without and with rapamycin, respectively). Scale bars, 2 μm. **p,q,** Representative images of X1A-based mSPLITR (split after T18), with saline or rapamycin treatment (**p**), and the corresponding fluorescence profiles and signal quantification (**q**). Solid lines and bars: mean; shaded areas and error bars: SEM. (n= 20 and 14 particles for without and with rapamycin, respectively). Scale bars, 2 μm. Significance was determined using a two-sided Dunnett’s multiple-comparisons test (**h**) and two-sided unpaired Welch’s t-tests comparing control and rapamycin-treated groups (**m, o** and **q**). Not significant (ns) P ≥ 0.05, **P < 0.01, and ****P < 0.0001.

We then re-examined all six split sites in the mSPLITR configuration, using the same stimulation protocol (**Fig. 2b, c**). Without stimulation, GFP fluorescence was concentrated at the membrane, with negligible incorporation into the particles for almost all variants; rapamycin treatment generated prominent GFP bands within recorders (**Fig. 2d**). Normalizing maximal recorder fluorescence (F_recorder-max_) to membrane fluorescence (F_membrane_) revealed stimulus-dependent responses across all six variants, with T18 still exhibiting the largest fold increase, at 31 folds (**Fig. 2e**). We therefore retained this split site and established a clonal HEK293T cell line expressing mSPLITR for further characterization (**Fig. S3**). Fluorescence images and radial mean fluorescence profiles showed increasing band contrast with rapamycin concentration (**Fig. 2f,g**). In the ΔF_recorder-max_/F_membrane_ readout, the dose response yielded an EC_50_ of 0.068 nM and a 334-fold dynamic range (**Fig. 2h**). The large dynamic range is likely due to both reduced basal incorporation after membrane tethering and the optimized expression characteristics of the selected clone. Consistent with improved contrast for weak inputs and more facile reporter encounters, bands became discernible at 10^-4^–10^-3^ nM rapamycin with mSPLITR, compared with a detection limit of 10^-3^–10^-2^ nM with cSPLITR.

We then asked whether mSPLITR can be transferred to alternative cell types. In HeLa cells, we observed similar large and sensitive response, showing an EC_50_ of 0.158 nM and a 100-fold dynamic range (**Fig. S4**). As temporal decoding depends on continued scaffold growth, we further examined whether stimulation altered recorder lattice extension. Single-particle tracing with time-lapse imaging showed normalized recorder volumes increased approximately linearly, and growth rates did not differ significantly between unstimulated cells and cells treated with 100 nM rapamycin (**Fig. S5**), demonstrating mSPLITR reporting does not affect recorder growth. Live/dead staining over three days showed consistently low dead/live cell ratios with and without DOX induction, indicating that the recorder and mSPLITR reporter expression has negligible impact on cell viability (**Fig. S6**).

We next examined mSPLITR’s capability in reporting multiple signals at varied intervals. After expressing recorders for 12 h, cells were exposed successively to two 2-h rapamycin pulses separated by washout intervals ranging from 24 to 1 h (**Fig. 2i**). As expected, longer intervals produced better-separated concentric GFP bands, which progressively approached and overlapped as the washout interval decreased (**Fig. 2j,k**). Two bands remained discernible with a 1-h washout interval, indicating that mSPLITR could distinguish successive stimulation episodes separated by a relatively short OFF period.

### SPLITR is generalizable to other recording scaffolds

Having established the design in FC1, we asked whether the same strategy could be transferred to other assemblies. As lattice assembly generally requires intact multivalent interfaces and initial tests on FC1 showed robust signal reporting across most split sites, we reasoned that the signal-dependent split-subunit reconstitution could be generalizable to additional scaffolds with minimal engineering efforts. We applied structure-guided split-site selection and membrane targeting to three additional recorders: the filamentous iPAK4 scaffold from the protein tickertape system^28^, the two-component particulate IC1 scaffold reported in the GEMINI system^30^, and an unpublished single-component scaffold we recently developed, X1A. We only selected one split site per scaffold, F40, L17, and T18 for iPAK4, IC1, and X1A, respectively. Without extensive screening or linker engineering, all three split variants supported robust rapamycin-dependent GFP incorporation, with dynamic ranges of 11-fold, 29-fold and 112-fold, respectively (**Fig. 2l–q**). These results establish the generality of mSPLITR across filamentous and particulate assemblies in a plug-and-play manner and support its adaptation to existing and future recording scaffolds.

### SPLITR directly records calcium dynamics

Having established a sensitive and generalizable proximity-reporting mechanism, we next sought to record physiologically relevant signal-transduction dynamics. We first investigated the reporting of Ca^2+^ transients, a crucial second messenger that couples input signals such as G protein-coupled receptor (GPCR) activation to broad cellular processes spanning neuronal neurotransmission and plasticity to cardiomyocyte contraction and secretion in endocrine cells^47–49^. In living systems, Ca^2+^ promotes association between calmodulin (CaM) and CaM-binding peptides (CaMBPs), providing a direct link between intracellular Ca^2+^ elevations and PPI-gated reporter reconstitution^36^ (**Fig. 3a**). Such mechanism has also been broadly utilized to engineer genetically encoded Ca^2+^ sensors and integrators^10–13,21–23^. To construct Ca^2+^-reporting mSPLITR, we first replaced FKBP and FRB with CaM and the M2 peptide, respectively, and stimulated cells with 10 mM extracellular CaCl_2_ and 3 μM ionomycin. To examine how sensing-module valency affected recording, we compared one, two and three tandem copies of M2. The corresponding stimulated-to-basal responses were 6-fold, 19-fold and 34-fold, respectively (**Fig. S7a–c**). Increasing the copy number from two to three also shifted the apparent EC_50_ of extracellular Ca^2+^ from 6.9 to 2.5 mM (**Fig. S7d**), identifying the alteration of tandem-copy number as a means of tuning responses. We later selected the two-copy configuration for subsequent reporter construction and characterization.

**Fig. 3.**
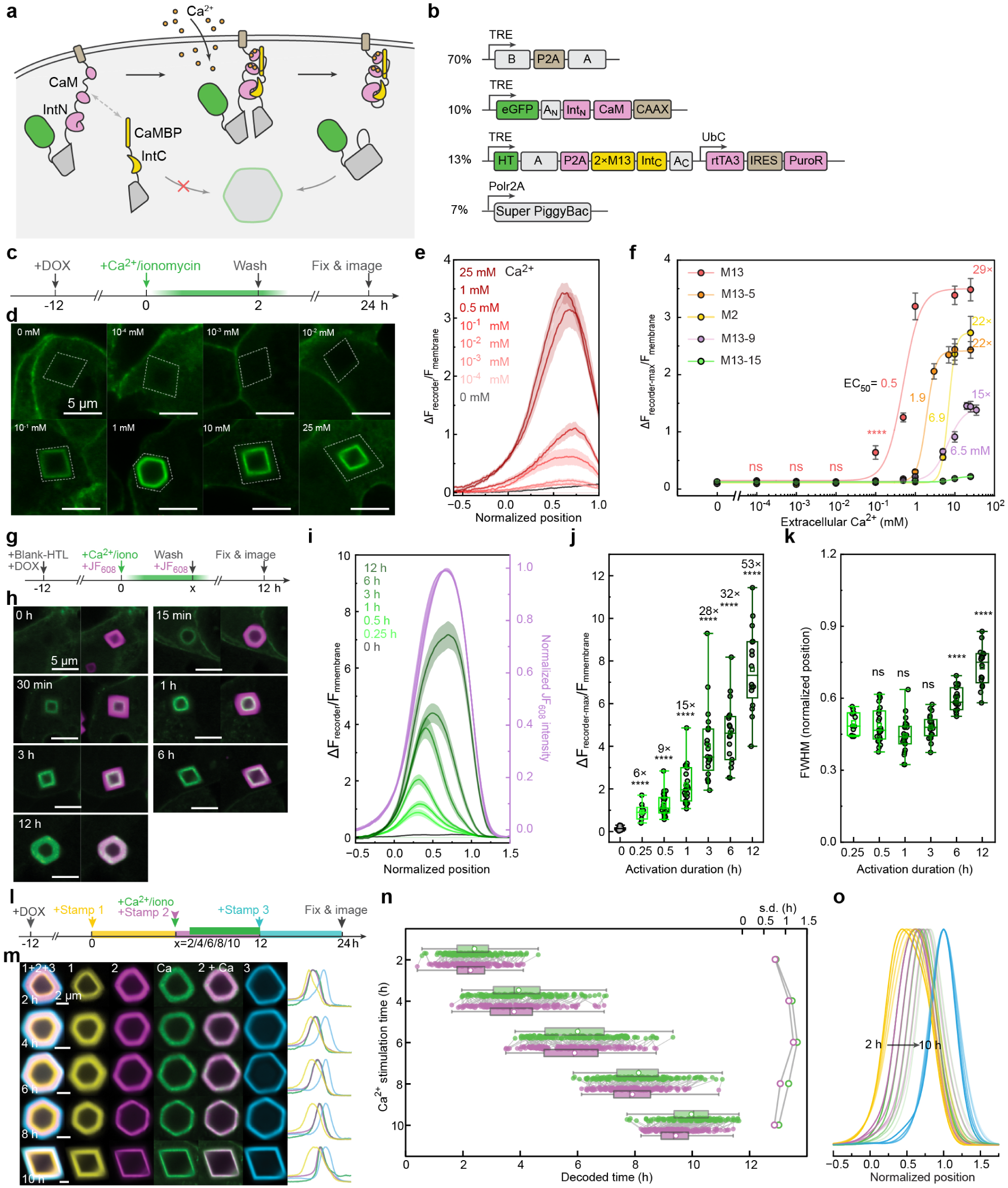
Direct recording of Ca^2+^ signaling. **a,** Schematic of Ca^2+^-responsive mSPLITR (mSPLITR-Ca). Ca^2+^-dependent association between calmodulin (CaM) and M13 brings the split-intein fragments into proximity, enabling protein trans-splicing and release of the reconstituted fluorescent reporter subunit for incorporation into recorders. **b,** DNA constructs for building a cloncal HEK293T cell line with mSPLITR-Ca recorder expression. **c,** Experimental procedure for Ca^2+^ stimulation. Doxycycline (DOX) was added 12 h before stimulation to initiate recording. **d,** Representative fluorescence images of recorders at various extracellular Ca^2+^ concentrations. Ionomycin was added at 3 μM for all conditions. Dashed outlines indicate the recorders. Scale bars, 5 μm. **e,** Mean fluorescence profiles of recorders at the various extracellular Ca^2+^ concentrations. Shade: SEM. (n= 21, 14, 15, 12, 15, 12, 17 and 16 particles for 0, 10^-4^, 10^-3^, 10^-2^, 10^-1^, 0.5, 1 and 25 mM Ca^2+^ treatment groups, respectively). **f,** Ca^2+^ dose responses for recorders using CaM binding pepetide variants M13, M2, M13-5, M13-9 or M13-15. The circles denote the mean and the error bars indicate SEM. (For M13, n= 20, 20, 21, 22, 23, 16, 19, 22 and 20 particles for 0, 10^-4^, 10^-3^, 10^-2^, 10^-1^, 0.5, 1, 10 and 25 mM Ca^2+^ treatment groups, respectively). (For M2, n= 18, 17, 20, 18, 18, 18, 17, 20 and 20 particles for 0, 10^-4^, 10^-3^, 10^-2^, 10^-1^, 1, 5, 10 and 25 mM Ca^2+^ treatment groups, respectively). (For M13-5, n= 18, 17, 15, 16, 18, 17, 18, 19, 16, 16 and 19 particles for 0, 10^-4^, 10^-3^, 10^-2^, 10^-1^, 0.5, 1, 3, 7, 10 and 25 mM Ca^2+^ treatment groups, respectively). (For M13-9, n= 19, 16, 16, 17, 15, 17, 18, 15, 16, 16, 19 and 14 particles for 0, 10^-4^, 10^-3^, 10^-2^, 10^-1^, 0.5, 1, 5, 10, 20, 25 and 35 mM Ca^2+^ treatment groups, respectively). (For M13-15, n= 18, 19, 16, 16, 17, 16, 16, 15 and 16 particles for 0, 10^-4^, 10^-3^, 10^-2^, 10^-1^, 1, 5, 10 and 25 mM Ca^2+^ treatment groups, respectively). **g,** Experimental procedure for recording Ca^2+^ stimulation of various durations. **h,** Representative fluorescence images of recorders reporting Ca^2+^ stimulation of various durations. The reporter and JF_608_ channels are shown in green and magenta, respectively, with GFP channels (*left*) and merged images (*right*). Scale bars, 5 μm. **i,** Mean fluorescence profiles of the reporter channel for the indicated activation durations, overlaid with normalized JF_608_ profiles. **j,k,** Recorded signal amplitude (**j**) and full width at half maximum (FWHM) of the reporter profiles (**k**) as a function of stimulation duration. (n= 23, 11, 22, 23, 20, 18 and 16 particles for 0, 15 min, 30 min, 1 h, 3h, 6h and 12h, respectively) **l,** Experimental procedure for decoding Ca^2+^ stimulation onset. **m,** Representative fluorescence images (*left*) and corresponding profiles (*right*) of recorders reporting Ca^2+^ stimulation at various times. Scale bars, 2 μm. **n,** Decoded onsets (bottom x axis) and s.d. (top x axis) for calcium activation (green) and stamp #2 (magenta), plotted against the Ca^2+^ stimulation onset. **o,** Overlaid normalized fluorescence profiles of the timestamp and Ca^2+^ reporter channels for the groups of various Ca^2+^ stimulation onsets. (n= 165, 165, 171, 168 and 140 particles for 2, 4, 6, 8 and 10 h, respectively). Box bounds: the 25th/75th percentiles; whiskers: min/max; and center lines: median (**j**, **k** and **n**). Open squares (**j** and **k**) and open circles (**n**) within the boxes: mean. Statistical significance was assessed using a two-sided Dunnett’s multiple-comparisons test (**f**). Intensity and FWHM were compared with control and 15 min, respectively, using two-sided unpaired Welch’s t-tests. P values were Holm-adjusted (**j** and **k**). Not significant (ns) P ≥ 0.05, ****P < 0.0001

To construct mSPLITR-Ca, we used M13, a CaMBP variant most used in Ca^2+^ sensors including Cameleon^50^ and various GCaMP versions^10^. To reduce expression variability associated with transient transfection, we established a clonal HEK293T line encoding the recording machinery under doxycycline (DOX) control (**Fig. 3b**). We first characterized the response to varied Ca^2+^ level. After first expressing recorders for 12 h, cells were exposed to different extracellular Ca^2+^ concentrations in the presence of 3 μM ionomycin for 2 h, followed by washing and further recorder growth (**Fig. 3c**). At 10 mM extracellular Ca^2+^, increasing ionomycin from 0.2 to 3 μM increased the recorded signal, whereas 5 μM showed no significance compared to 3 μM, supporting the use of 3 μM for benchmark characterizations (**Fig. S8**). Increasing extracellular Ca^2+^ produced progressively stronger GFP bands in individual particles and mean radial fluorescence profiles (**Fig. 3d,e**). Concentration-dependent analysis measured an apparent EC_50_ of extrtacellular Ca^2+^ at 0.5 mM and a dynamic range of 29 folds, while bright recorded GFP bands can be resolved at 0.1 mM. Substituting 2×M13 with alternative CaMBPs shifted the concentration-response behavior^25^ (**Fig. 3f** and **Fig. S9**). Among variants of differential Ca^2+^-dependent binding affinity tested, the M13-5, M13-9 and M2 variants exhibited extracellular Ca^2+^ EC_50_ values of 1.93, 6.55 and 6.93 mM, respectively, whereas the weakest CaMBP M13-15 showed little response within the tested range (**Fig. S9**). Together with the earlier valency comparison, these results show that the response range can be tuned through modular alteration of the CaM-binding module and the number of tandem copies. It is noteworthy that these extracellular Ca^2+^ titrations establish a proxy for identifying relative operating ranges under ionomycin treatment, as an absolute cell-free calibration of Ca^2+^ dependence is challenging here due to the necessity of intracellular reporting and recorder growth.

We also examined the impact of Ca^2+^/ionomycin stimulation on recorder growth, where no changes in the growth profile and growth rates were observed with stimulation (**Fig. S10**). In cell viability test, the clonal mSPLITR-Ca line also showed no significant differences in dead/live cell ratios between groups with and without recorder and reporter expression over the three-day observation period (**Fig. S11**). These results support that recorder growth during stimulation is unperturbed and impact of mSPLITR-Ca expression on cell survival is negligible during the tested operation window.

We next determined stimulation durations that could generate a detectable record. Ca^2+^/ionomycin exposures were varied from 15 min to 12 h. HaloTag (HT) labeling with Janelia fluors (JFs) provides timestamps for recorder growth and position normalization^28,30,51,52^ (**Fig. 3g**). We observed that a 15-min pulse already produced a bright GFP band 6-fold above the unstimulated baseline (**Fig. 3h–j**). Longer stimulation generally increased the maximal recorded amplitude. The full width at half maximum (FWHM) of the GFP bands changed little among exposures no more than 3 h but increased with prolonged stimulation (**Fig. 3k**). The limited FWHM changes at short durations may reflect a minimum band width set by incorporation kinetics together with optical resolution, which could mask slight differences between brief inputs. Together, the results establish that mSPLITR-Ca successfully retains records of relatively brief Ca^2+^ stimulation, while sustained stimulation produces stronger signals and broader bands.

To further assess mSPLITR-Ca’s capability in reporting multiple events, we applied two Ca^2+^ stimulations at intervals ranging from 24 to 2 h. Similar to the results from rapamycin-dependent reporting, longer intervals generated clearly separated concentric bands, whereas shorter intervals produced progressively overlapping peaks in the mean fluorescence profiles (**Fig. S12**). Two bands corresponding to the two stimulation events are still resolvable at an interval of 2 h.

We then asked whether mSPLITR-Ca reporting could eliminate delay commonly observed in transcriptional reporting mechanism and reduce temporal error. To examine this, we initiated mSPLITR-Ca expression 12 h before recording started (-12 h), and defined a 12-h recording window by two timestamps at 0 and 12 h. Various groups with Ca^2+^ stimulation at 2, 4, 6, 8 or 10 h were examined, each with an accompanying timestamp marking stimulation onset (**Fig. 3l**). Later stimulation generated GFP bands at progressively outer positions, closely aligned with the corresponding timestamps (**Fig. 3m**). Temporal decoding recovered the stimulation times with sub-hour temporal error, and the decoded Ca^2+^ onsets closely match those of the accompanying timestamps (**Fig. 3n**). Both decoded channels also exhibited matched timing standard deviation at sub-hour to 1 h regime, reflecting the intrinsic decoding error depending on the timestamping scheme and the choice of scaffold as the main source of errors. The same correspondence was apparent in overlaid normalized fluorescence profiles, where negligible gap can be observed between the onsets of Ca^2+^ and its accompanying timestamp (**Fig. 3o**). An M2-based recorder likewise recovered the temporal ordering of Ca^2+^ stimulation and showed close correspondence with the paired timestamps, showing that temporal recording robust across the choice of CaMBPs (**Fig. S13**). In contrast, transcriptional reporting generally exhibits substantial latency and much larger timing standard deviation compared to the accompanying timestamp^30^. These results support that mSPLITR directly records Ca^2+^ activation with negligible reporting latency, highlighting its promise over transcription-based strategy in reporting signal-transduction dynamics.

### mSPLITR-Ca records calcium signals in tumors in vivo

The ability to capture brief Ca^2+^ inputs and recover their timing in cultured cells prompted us to further evaluate mSPLITR-Ca in vivo. In this study, we chose subcutaneous B16-F10 melanoma tumor as our model system^53^, where Ca^2+^ dynamics has been reported to play a crucial role in regulating tumor cell motility, proliferation, and microenvironmental interactions^54,55^. We first established B16-F10 clonal cell line expressing mSPLITR-Ca (2×M13) and verified temporal decoding in B16-F10 culture. Similar to results from HEK293T cells, stimulation at 2, 4, 6, 8 or 10 h produced reporter bands closely matched the stimulation timing and the decoded timing of the accompanying timestamps (**Fig. S14**). We then implanted B16-F10 cells carrying mSPLITR-Ca subcutaneously in C57BL/6 mice and administered DOX around 10 days after implantation, when palpable tumors had formed, to initiate recording. Ca^2+^/ionomycin or saline was administered intratumorally 6 days later, designated day 0, and tissues were collected on day 4 for fixation and imaging (**Fig. 4a**). Saline-treated tissues showed little recorder-associated GFP, whereas Ca^2+^/ionomycin treatment generated clear GFP bands within recorders (**Fig. 4b,c**). Mean radial fluorescence profiles confirmed increased reporter incorporation in the stimulated group (**Fig. 4d**), demonstrating that Ca^2+^-dependent reporter reconstitution remained functional in the tumor environment.

**Fig. 4.**
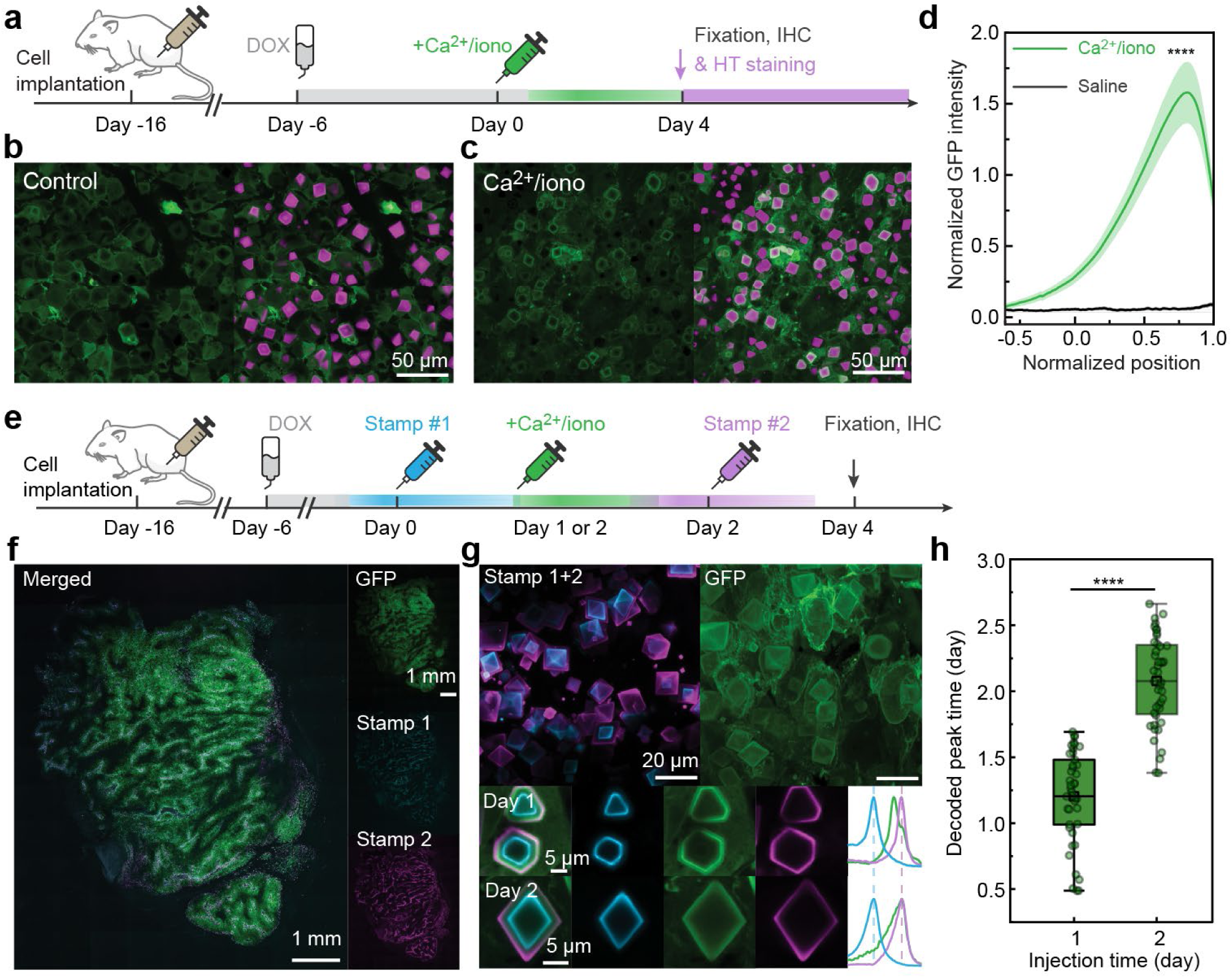
In vivo recording of Ca^2+^ signaling and its timing. **a,** Experimental procedure for recording Ca^2+^ signaling in syngeneic B16-F10 melanoma. **b,c,** Representative fluorescence images of saline-treated tissue (**b**) and tissue treated with Ca^2+^/ionomycin (**c**). Images show the GFP reporter channel (left) and merged with HT staining (magenta; right). Scale bars, 50 μm. **d,** Mean GFP fluorescence profiles of recorders in tumor cells from the Ca^2+^/ionomycin and saline groups. Shaded areas: SEM. (n= 57 and 43 particles for the saline and Ca^2+^ treatment groups, respectively) **e,** Experimental procedure for recording and decoding the timing of Ca^2+^ signaling in vivo. **f,** Representative tissue section showing the merged fluorescence channels (left) and individual GFP, stamp #1 and stamp #2 channels (right). Scale bars, 1 mm. **g,** Magnified images of recorders showing the two timestamps and GFP reporter signal (top), and representative recorders reporting Ca^2+^ stimulation on day 1 or day 2 with the corresponding fluorescence profiles (bottom). Vertical dashed lines indicate the peaks of the timestamps. Scale bars, 20 μm (top) and 5 μm (bottom). **h,** Decoded peak times of the Ca^2+^ reporter signal for stimulation on day 1 or day 2. (n= 41 and 44 particles for day 1and day 2 groups, respectively). Box bounds: the 25th/75th percentiles; whiskers: min/max; squares: mean; and center lines: median. (**h**). P value was calculated using two-sided unpaired Welch’s t-tests (**h**). ****P < 0.0001

To determine the performance of mSPLITR-Ca in preserving temporal information in vivo, we introduced two timestamps through systemic administration of HT ligands on days 0 and 2 and administered Ca^2+^/ionomycin to separate groups on day 1 or day 2 (**Fig. 4e**). After tissue collection on day 4, fluorescence imaging resolved both timestamps and the GFP reporter across tumor sections (**Fig. 4f**). Within individual particles, later stimulation corresponded to a more peripheral GFP band relative to the timestamps (**Fig. 4g**). Decoded reporter peak times formed distinct distributions corresponding to the two stimulation conditions (**Fig. 4h**). Together, these results show that mSPLITR-Ca can resolve chemically induced Ca^2+^ activation events and their timing in vivo, enabling retrospective readout while retaining the spatial locations of recorded cells within tissue.

### SPLITR directly records kinase activities

Protein kinases translate receptor activation and intracellular cues into changes in crucial cellular processes such as metabolism, proliferation, survival and stress responses, making their activity histories important complements to second-messenger dynamics^56^. We therefore asked whether we could also directly capture kinase-dependent phosphorylation through the same PPI-gated mechanism. Previous development of genetically encoded kinase-activity sensors identified phosphopeptide-binding domains (PPBD) that bind specifically with phosphorylated substrate peptides for designated kinases, offering a promising route for coupling enzyme activity to reporter reconstitution^57^ (**Fig. 5a**). Using protein kinase A (PKA) as an initial model, we first paired the PPBD 14-3-3τ with different tandem-copy numbers of a PKA substrate peptide (PKAsub). Upon Forskolin/IBMX stimulation, a single substrate copy produced minimal stimulation-dependent response, whereas two and three copies yielded 11-fold and 12-fold responses, respectively (**Fig. S15a–c**). Similar to the Ca^2+^ reporting system, increasing the copy number from two to three enhanced reporting sensitivity, shifting the forskolin EC_50_ from 32 to 7.6 μM (**Fig. S15d**). The full dose response of the two-copy 14-3-3τ configuration yielded an EC_50_ of 32 μM and a 12-fold dynamic range (**Fig. S16**).

**Fig. 5.**
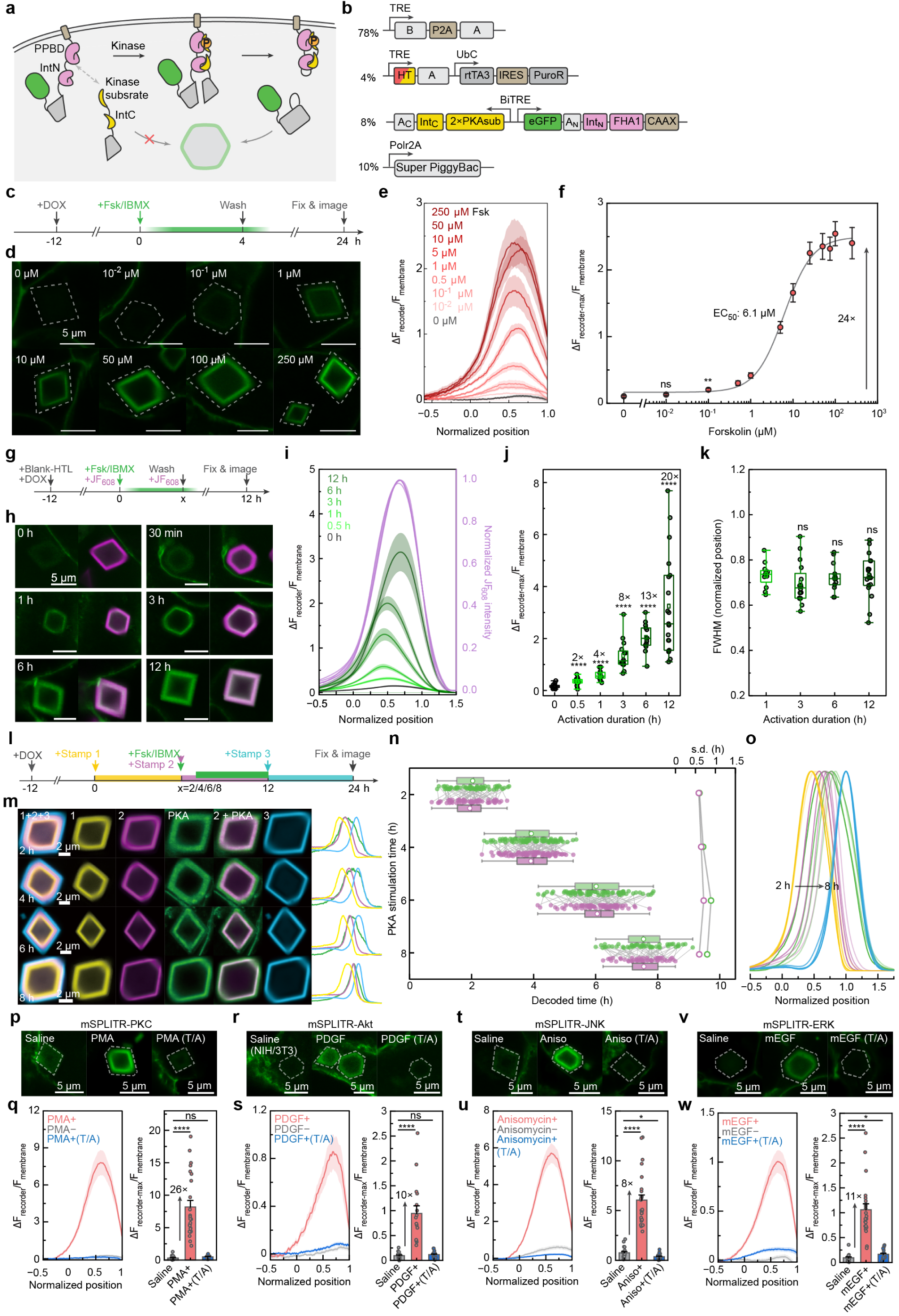
Direct recording of kinase activity. **a,** Schematic of kinase-responsive mSPLITR. Phosphorylation of a kinase substrate promotes association with the phosphothreonine-binding FHA1 domain, bringing the split-intein fragments into proximity and enabling reporter reconstitution and release for incorporation into recorders. **b,** DNA constructs for building a cloncal HEK293T cell line with protein kinase A (PKA)-responsive mSPLITR (mSPLITR-PKA) recorder expression. **c,** Experimental procedure for PKA stimulation. DOX was added 12 h before stimulation. **d,** Representative fluorescence images of recorders at various forskolin concentrations. IBMX was added at 100 μM for all groups. Dashed outlines indicate the recorders. Scale bars, 5 μm. **e,** Mean fluorescence profiles of recorders at various forskolin concentrations. Shaded areas: SEM. (n= 21, 15, 21, 17, 22, 23, 23, 22 and 20 particles for 0, 10^-2^, 10^-1^, 0.5, 1, 5, 10, 50 and 250 μM forskolin treatment groups, respectively). **f,** Forskolin dose response of the recorded fluorescence signal, showing a 24-fold dynamic range. (n= 26, 19, 23, 21, 23, 23, 23, 21, 24, 26, 23 and 22 particles for 0, 10^-2^, 10^-1^, 0.5, 1, 5, 10, 25, 50, 75, 100 and 250 μM forskolin treatment groups, respectively). The circles denote the mean and the error bars indicate SEM. **g,** Experimental procedure for recording PKA activation of different durations. **h,** Representative fluorescence images of recorders reporting PKA stimulation of various durations. **i,** Mean fluorescence profiles of the PKA reporter channel for the indicated activation durations, overlaid with normalized JF_608_ profiles. Shaded areas: SEM. **j,k,** Recorded signal amplitude (**j**) and FWHM of the reporter profiles (**k**) as a function of stimulation duration. (n= 19, 18, 12, 16, 13 and 19 particles for 0, 30 min, 1 h, 3h, 6h and 12h, respectively). Box bounds: the 25th/75th percentiles; whiskers: min/max; squares: mean; and center lines: median. **l,** Experimental procedure for decoding PKA stimulation onset. **m,** Representative fluorescence images and corresponding profiles of recorders reporting PKA stimulation at various times. Scale bar**s,** 2 μm. **n,** Decoded onsets (bottom x axis) and s.d. (top x axis) for PKA stimulation (green) and stamp #2 (magenta), plotted against the ground-truth onset. **o,** Overlaid normalized fluorescence profiles of the timestamp and PKA reporter channels for the onset-recording groups. (n= 61, 83, 75, 52 particles for 2, 4, 6 and 8 h, respectively). Box bounds: the 25th/75th percentiles; whiskers: min/max; and center lines: median (**j**, **k** and **n**). Open squares (**j** and **k**) and open circles (**n**) within the boxes: mean. **p,q,** Representative fluorescence images (**p**), mean fluorescence profiles and signal quantification (**q**) for a PKC responsive mSPLITR (mSPLITR-PKC) recorder stimulated with PMA, compared with saline and a stimulated threonine-to-alanine (T/A) substrate mutant. (n= 24, 24 and 17 particles for without PMA, with PMA and T/A mutant groups, respectively). **r,s,** Representative images (**r**), profiles and quantification (**s**) for a Akt responsive mSPLITR (mSPLITR-Akt) recorder stimulated with platelet-derived growth factor (PDGF), compared with saline and a stimulated threonine-to-alanine (T/A) substrate mutant. (n= 16, 16 and 20 particles for without PDGF, with PDGF and T/A mutant groups, respectively). **t,u,** Representative images (**t**), profiles and quantification (**u**) for a JNK responsive mSPLITR (mSPLITR-JNK) recorder stimulated with anisomycin (aniso), compared with saline and a stimulated threonine-to-alanine (T/A) substrate mutant. (n= 19, 26 and 20 particles for without anisomycin, with anisomycin and T/A mutant groups, respectively). **v,w,** Representative images (**v**), profiles and quantification (**w**) for a ERK responsive mSPLITR (mSPLITR-ERK) recorder stimulated with mouse epidermal growth factor (mEGF), compared with saline and a stimulated threonine-to-alanine (T/A) substrate mutant. S (n= 21, 22 and 19 particles for without EGF, with EGF and T/A mutant groups, respectively). Scale bars, 5 μm (**p,r,t,v**). Bars: mean, shaded areas and error bars: SEM (**q,s,u,w**). Statistical significance was assessed using a two-sided Dunnett’s multiple-comparisons test (**f**) and two-sided unpaired Welch’s t-tests, with P values adjusted for multiple comparisons using Holm’s method (**j**, **k, q, s, u, w**). Not significant (ns) P ≥ 0.05; *P < 0.05; **P < 0.01; ***P < 0.001; ****P < 0.0001.

We next combined two tandem PKAsub copies with an alternative PPBD Forkhead-Associated domain 1 (FHA1) to generate mSPLITR-PKA (**Fig. 5a**) and established a clonal HEK293T line with DOX-inducible recorder expression and timestamping components (**Fig. 5b**). Following DOX induction, cells were exposed to forskolin/IBMX for 4 h, washed and imaged after further recorder growth (**Fig. 5c**). Increasing forskolin concentrations produced progressively brighter GFP bands (**Fig. 5d,e**). The concentration-response curve exhibited an EC_50_ of 6.1 μM and a 24-fold dynamic range (**Fig. 5f**), more sensitive than the reporter constructed using 14-3-3τ. Similar to prior mSPLITR constructs for different sensing targets, forskolin/IBMX treatment did not alter recorder growth (**Fig. S17**), and recorder-expression induction did not affect cell viability over three days (**Fig. S18**). These observations support the further application of the clonal mSPLITR-PKA line for temporal recording.

We next assessed the PKA stimulation durations that could be recorded by varying forskolin/IBMX exposure from 30 min to 12 h (**Fig. 5g**). A 30-min stimulation pulse generated detectable GFP incorporation, and longer exposures increased the recorded amplitude (**Fig. 5h–j**). However, unlike the duration-dependent broadening observed with Ca^2+^ stimulation, the PKA reporter profiles showed no significant FWHM change across 1–12 h exposures (**Fig. 5k**). Two-pulse experiments with varied interval further produced distinct bands across broad stimulation intervals, with progressively greater overlap as the interval was shortened from 24 to 2 h (**Fig. S19**). Thus, PKA activation onset and repeated activation episodes could be recovered even though band width did not scale directly with exposure duration.

We then examined the temporal decoding performance for PKA activation. After initiating recorder expression for 12 h, a 12-h recording window were defined by timestamps at 0 and 12 h and forskolin/IBMX was introduced at 2, 4, 6 or 8 h together with an accompanying timestamp (**Fig. 5l**). GFP bands closely match the expected radial position and their accompanying timestamps (**Fig. 5m**). Negligible reporting latency was observed, in agreement with the direct writing mechanism. Decoded PKA onsets tracked the stimulation times with sub-hour timing deviation, and fluorescence profiles confirmed closely overlapped onset trajectories between the reporter and the accompanying timestamp channels (**Fig. 5n,o**).

To examine kinase activity recording beyond PKA, we exchanged the substrate and recognition modules to write additional targets including protein kinase C (PKC), Akt, c-Jun N-terminal kinase (JNK) and extracellular signal-regulated kinase (ERK). The PKC, Akt and JNK reporters retained FHA1 as the sensing domain, whereas the ERK reporter used the WW PPBD, instead^58^. Phorbol 12-myristate 13-acetate (PMA) stimulation of the PKC reporter produced a 26-fold response (**Fig. 5p,q**). An alternative PKC reporter pairing 2×PKCsub with 14-3-3τ also showed concentration-dependent responses to PMA in HEK293T and HeLa cells, with EC_50_ values of 52.7 and 21.1 nM and dynamic ranges of 15-fold and 7-fold, respectively (**Fig. S20**). These results showed that mSPLITR-PKC reporting can also be constructed by various sensing modules and is generalizable to diverse cellular types. For Akt, we implemented the FHA1-based reporter in 3T3 cells and stimulated the pathway with platelet-derived growth factor (PDGF), yielding a 10-fold increase in reporter incorporation (**Fig. 5r,s**). The FHA1-based JNK reporter responded to anisomycin with an 8-fold increase (**Fig. 5t,u**), while the WW-based ERK reporter responded to mouse epidermal growth factor (mEGF) with an 11-fold increase (**Fig. 5v,w**). Mutating the substrate threonine into alanine eliminates the stimulation-dependent responses, supporting phosphorylation-dependent reporter reconstitution (**Fig. 5p–w**). Together, these results extend SPLITR platform to multiple kinase pathways by simply exchanging the sensing modules, confirming the robustness and modularity of the SPLITR reporting mechanism.

### Multiplexed recording of Ca^2+^ and PKA activity

Having established direct recording of Ca^2+^ dynamics and kinase activity, we next asked whether these modules could be combined to capture these distinct biochemical events simultaneously within the same cell. We generated a clonal HEK293T line expressing GFP-tagged mSPLITR-Ca and mTagBFP2-tagged mSPLITR-PKA together with the FC1 scaffold and HT timestamping components (**Fig. 6a**). The two sensing modules retained the single-channel mSPLITR-Ca (CaM–2×M13) and mSPLITR-PKA (FHA1–2×PKAsub) configurations established earlier. Their reconstituted reporters incorporated into the same growing assemblies, allowing the two fluorescence profiles to be compared within a shared spatial and temporal reference frame.

**Fig. 6.**
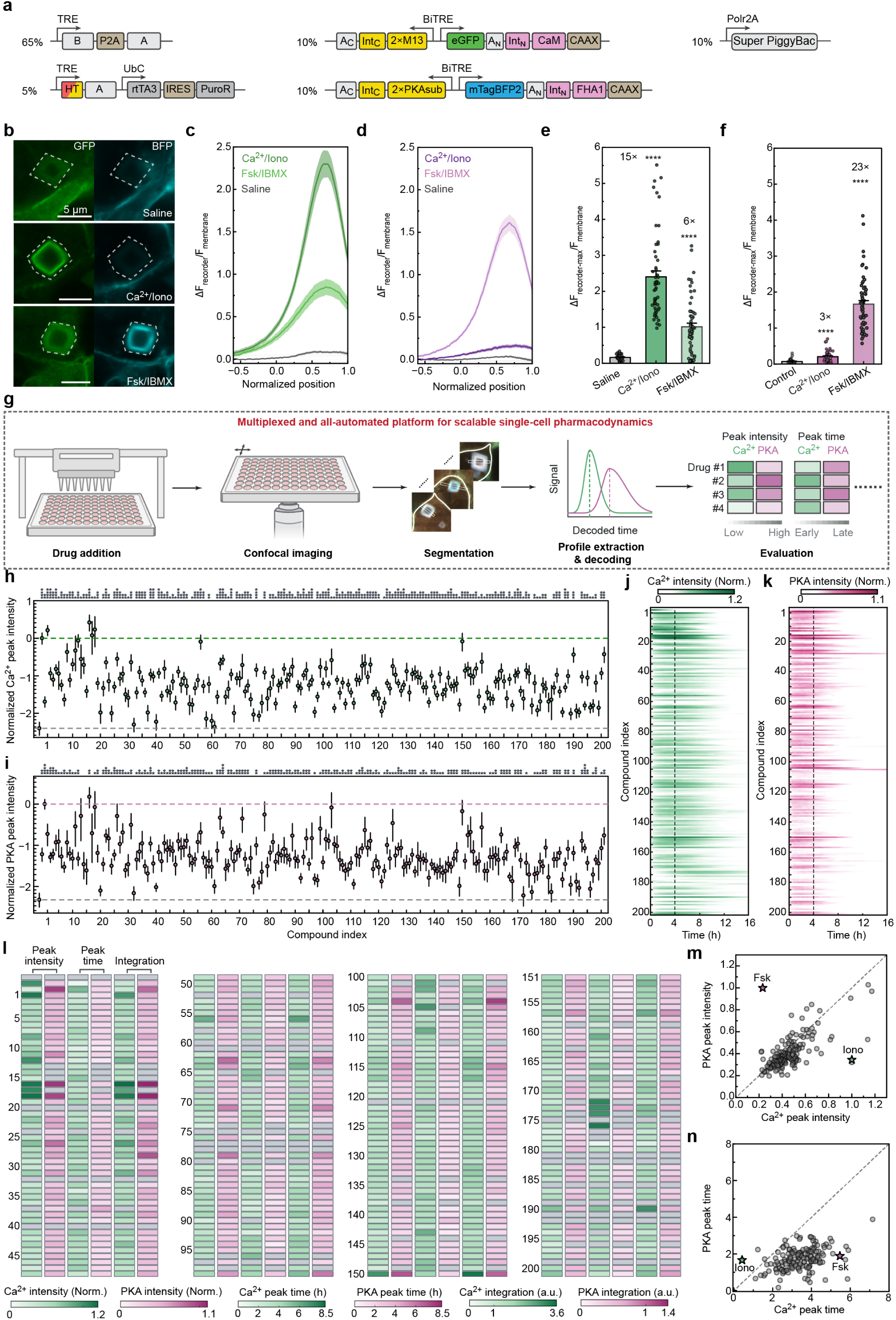
Multiplexed mSPLITR-Ca/PKA recording enables scalable single-cell pharmacodynamic screening. **a,** DNA constructs used to generate a HEK293T clonal cell line for multiplexed Ca^2+^ and PKA recording. **b,** Representative GFP and BFP fluorescence images showing responses to Ca^2+^/ionomycin, Fsk/IBMX, or saline treatment. Scale bar, 5 μm. **c,d,** Mean fluorescence profiles of the Ca^2+^ (**c**) and PKA (**d**) recording channels. Shaded areas: SEM. **e,f,** Quantification of the Ca^2+^ (**e**) and PKA (**f**) responsive signals to Ca^2+^/ionomycin, Fsk/IBMX, or saline treatment. Error bars: SEM. **g,** Schematic of the fully automated, scalable single-cell pharmacodynamic screening workflow, including robotic compound addition, confocal imaging, cell segmentation, profile extraction and decoding, and evaluation of dynamic response. **h,i,** Maximum-amplitude responses in the Ca^2+^ (**h**) and PKA (**i**) channels across 201 custom compounds, normalized to the responses of the negative and positive controls. The first three plotted points are the negative control, ionomycin, and forskolin, respectively; ionomycin and forskolin are positive controls. **j,k,** Time-resolved Ca^2+^ (**j**) and PKA (**k**) response maps for each compound. Drug was added at 0 h; the dashed line marks drug removal at 4 h. **l,** Compound-level heat maps of Ca^2+^ and PKA response intensity, peak time, and integrated response. The first three compounds without indices are the negative control, ionomycin and forskolin positive controls, respectively. Grey filling indicates value not determined. **m,n,** Cross-compound comparisons of response amplitude (**m**) and peak time (**n**) between the Ca^2+^ and PKA channels. Each point represents one compound; stars indicate positive controls, and dashed lines indicate the line of identity (y = x). Statistical significance was assessed using two-sided unpaired Welch’s t-tests, with P values adjusted using the Benjamini–Hochberg procedure (**e** and **f**). Not significant (ns) P ≥ 0.05; *P < 0.05; **P < 0.01; ***P < 0.001; ****P < 0.0001. Non-significant differences are not indicated (**h** and **i**)

We first evaluated the multiplexed mSPLITR-Ca/PKA recorder using Ca^2+^/ionomycin and forskolin/IBMX stimulation. Saline-treated cells showed little reporter incorporation in either channel, whereas both stimulation conditions generated robust records with different relative channel amplitudes (**Fig. 6b–d**). Ca^2+^/ionomycin increased the Ca^2+^- and PKA-channel signals by 15-fold and 3-fold, respectively, relative to the saline control. Forskolin/IBMX produced corresponding increases of 6-fold and 23-fold (**Fig. 6e,f**). Both channels therefore retained substantial stimulus-dependent contrast in the multiplexed configuration, comparable to those measured in the single-channel configurations (**Fig. 3f** and **Fig. 5f**). These results demonstrate robust dual-channel recording supporting further applications resolving and comparing signaling dynamics at the cellular level. It is noteworthy that simultaneous Ca^2+^ and PKA readout also resolved responses in the reciprocal channel: forskolin/IBMX increased the Ca^2+^ record, while Ca^2+^/ionomycin increased the PKA record. These reciprocal responses are consistent with previously reported interactions between G_s_- and G_q_-coupled pathways and thus crosstalk between Ca^2+^ and cAMP/PKA signaling. G_s_-driven signaling can engage Ca^2+^-mobilization machinery and cAMP can potentiate IP_3_-dependent Ca^2+^ release^59,60^, while elevations in intracellular Ca^2+^ can promote cAMP production through Ca^2+^-sensitive adenylyl cyclases^61,62^. The multiplexed format therefore provides a basis for examining joint Ca^2+^ and PKA responses to cellular perturbations.

### Scalable and multiplexed pharmacodynamics screening

We next applied the mSPLITR-Ca/PKA recorder cells to establishing scalable compound-response profiling in multi-well format. By writing signaling histories within cells for endpoint imaging, this approach allows many treatment conditions to be recorded in parallel without continuous optical monitoring, offering throughput and scalability otherwise difficult to obtain. To achieve this, we integrated robotic compound addition, automated confocal imaging, as well as quality-controlled, unsupervised recorder segmentation, profile extraction and temporal decoding (**Fig. 6g**). In the proof-of-concept, the system was utilized to evaluate a custom library of 201 compounds (**Table S1**), where cells first expressed recorders for 12 h, then were incubated with the compounds for 4 h, followed by washout and a further 12 h recording before fixation.

The screen revealed a broad range of response amplitudes relative to the negative and positive controls (**Fig. 6h,i**). The complete mean fluorescence profiles, including the timestamp for profile normalization and temporal decoding, revealed variation in signal strength and in the relative amplitudes of the two channels (**Figs. S21-S24**): for example, compound 12 produced a prominent Ca^2+^ profile with a smaller PKA response, whereas compound 16 produced strong signals in both channels. Temporal decoding added additional dimensions to these amplitude measurements. The reconstructed profiles revealed variation in the timing and distribution of recorded Ca^2+^ and PKA signals over the 16-h recording period (**Fig. 6j, k**). We summarized the screening dataset using response intensity, peak time and integrated recorded response in both channels, yielding a multidimensional view of compound responses (**Fig. 6l**).

The combined amplitude and timing analyses provide additional insights into the activation characteristics of Ca^2+^ and PKA signaling. First, the Ca^2+^ and PKA amplitudes across compounds, normalized to the positive controls, showed an overall positive association (**Fig. 6m**), illustrating a generic cross-activation between the two pathways in the tested conditions. Comparing the decoded peak times further showed that the two channels frequently reached their recorded maxima at different times. Although peak times could vary by hours across compounds, PKA peaks generally precede Ca^2+^ peaks under the screening conditions, highlighting distinct activation dynamics of the two signals (**Fig. 6n**).

Together, these results extend SPLITR from recording individual biochemical signals to multiplexed, automated profiling of compound responses. Recovering paired response amplitudes and temporal profiles from endpoint images unlocks scalable pharmacodynamic measurements with cellular-level readout.

## Discussion

SPLITR establishes a direct interface between signal-transduction dynamics and the spatial memory of protein-assembly recorders. Its central advance is to make signal-dependent PPIs mediate the assembly competence of reporter proteins. In this design, PPIs and their associated signals are converted into a durable record through protein ligation and incorporation into a growing scaffold. Through the SPLITR platform, we expand the information encodable by assembly recorders from transcriptional outputs to a broad panel of upstream biochemical events. By coupling direct biochemical recognition to temporal recording, we circumvent temporal latency observed in transcription-based recording due to transcription and translation, and unlock direct access to pathway-specific upstream signals that transcriptional output fails to distinguish.

SPLITR’s modular design provides a general route to recording diverse PPI-mediated signals across different assembly architectures. Our demonstrations on recording Ca^2+^ and multiple kinase activities show that established PPI-based sensing modules can be repurposed for SPLITR recording, while transferring across filamentous and particulate assemblies illustrates flexibility in scaffold choice. This modularity allows future advances on both components to be combined: new sensing modules could broaden the range of recordable signals, and improved scaffolds could enhance temporal resolution or compatibility across cell types.

Recording histories of signal-transduction dynamics within tissues is meaningful for explaining how signaling dynamics contribute to divergent cellular outcomes in vivo. Our demonstration of chemically evoked Ca^2+^ recording in tumors provides an initial foundation for approaching this in cancer biology. Studies in culture have established that the temporal organization of oncogenic signaling can influence proliferation and treatment adaptation, but these relationships must also be understood within the tumor microenvironment, where cells encounter different growth factors, stromal interactions and metabolic conditions^63^. Applying SPLITR recording in intact tumors could reveal whether cells that continue proliferating or persist after treatment experienced distinct patterns of pathway activation, and whether these histories are associated with particular tumor niches. Combining such records with microenvironmental perturbations and endpoint measurements of pathological markers could help determine how local cues shape signaling trajectories and cellular adaptation, allowing mechanisms identified in culture to be tested across heterogeneous tumor populations in vivo. In addition, SPLITR could also gain broad applications in studying the central nervous system. Although neuronal deployment has not been explored in this work, Ca^2+^ and kinase signaling are both closely related to neuronal activities, synaptic plasticity, and longer-term changes in neuronal function^64,65^. Future deployment of SPLITR to record these signals, combined with behavioral assessments and therapeutic interventions, could help reveal how signal-transduction dynamics relate to behavioral outcomes and treatment responses in health and disease.

Multiplexed recording further expands SPLITR’s utility toward resolving temporal relationships among signal-transduction events within individual cells. Protein-assembly recorders are naturally suited to this task: reporters bearing distinct fluorescent labels can encode different signals within the same growing scaffold, preserving their histories in a shared spatial and temporal reference frame. This provides a basis for asking how pathways are coordinated, whether their responses occur together or in sequence, and how such relationships vary across cells or perturbations. Our concurrent Ca^2+^ and PKA recordings illustrate the potential of such capability, capturing reciprocal responses and interactions between these pathways. Extending this approach to additional signaling nodes could help reveal how cells integrate multiple inputs and how pathway coordination changes during adaptation or drug treatment. Although demonstrated here with two signals, the architecture could support more channels through additional compatible sensing modules and fluorescent labels distinguishable during post hoc imaging. Reporter-specific molecular barcodes decoded through sequential labeling and imaging could further expand multiplexing beyond the availability of spectrally separable colors, offering an avenue toward reconstructing signaling dynamics of intricate signaling networks within the same cell^66^.

Applying SPLITR to compound screening enables scalable, multiplexed analysis of single-cell pharmacodynamics for drug discovery. Real-time and time-lapse imaging require repeated acquisition across conditions and channels, placing substantial demands on microscope access as screening scale and multiplexing increase^67^. By writing signal-transduction histories for endpoint retrieval, SPLITR enables parallel screening of broader compound libraries, dose series, and treatment schedules while preserving sub-hour temporal information about biochemical responses. This approach also simplifies multiplexing via modular introduction of additional reporter components. Automation further supports scalability: robotic dispensing handles compound administration, while programmed imaging and quality-controlled, unsupervised analysis deliver results on the scale of seconds per compound during signal retrieval. Together, these capabilities offer the potential to expand screening by orders of magnitude beyond the present proof of concept.

In all, SPLITR broadens protein-assembly recording into a platform covering signal-transduction histories within cells. Its combination of modular signal recognition, shared-recorder multiplexing, and retrospective temporal readout creates opportunities to connect pathway dynamics to cellular outcomes across large perturbation panels and spatially organized tissues. Combining direct signal-transduction records with transcriptional readout could further link signaling events to their downstream consequences within the same cell population.

## Methods

### Cloning and molecular biology

Protein assembly-forming constructs were cloned into PiggyBac (Addgene, #104454) and adeno-associated virus (AAV; Addgene, #100854) plasmid backbones for clonal cell line generation and transient transfection. Plasmids were generated using Gibson assembly. Briefly, plasmid backbones were linearized by double restriction enzyme digestion and subsequently purified using the GeneJET Gel Extraction Kit (Thermo Fisher Scientific, K0691). DNA fragments were amplified by polymerase chain reaction (PCR) using the ProFlex PCR System (Thermo Fisher Scientific, 4484073) and assembled with the corresponding linearized backbones via Gibson assembly. DNA sequences encoding the protein assembly variants and split-intein components were synthesized by Twist Bioscience. The rtTA3G and HaloTag sequences were obtained from Addgene plasmids #120309 and #177882, respectively. The BiTRE sequence was derived from Addgene plasmids #133730. DNA sequences encoding the M13 peptide variants and their corresponding calmodulin (CaM) sequences were designed based on the protein sequences available from Addgene plasmids #194681, #194683, #194685, and #194676, and synthesized by Twist Bioscience. Similarly, DNA sequences encoding the M2 peptide and its corresponding CaM sequence were designed using the protein sequences associated with Addgene plasmids #92213 and #92214, followed by synthesis by Twist Bioscience. DNA sequences encoding the caged inteins, CAAX membrane-targeting motif, FKBP, and FRB were cloned from plasmids kindly provided by Prof. Tom Muir (Princeton University). For the construction of plasmid designed to record diverse kinase activities, sequence encoding kinase-specific peptide substrates and phospho-binding domains (14-3-3τ and FHA1) were obtained from previously published studies^17,68–70^ and synthesized by Twist Bioscience. All assembled plasmids were verified by full-length plasmid sequencing.

### Cell culture and transfection

HEK293T cells (ATCC, CRL-3216), Hela cells (ATCC, CCL-2), and NIH/3T3 cells (ATCC, CRL-1658) were maintained in Dulbecco’s modified Eagle’s medium (DMEM; Corning, 15-017-CV) supplemented with 10% fetal bovine serum (FBS; VWR, 97068-104), 1% penicillin–streptomycin (Sigma-Aldrich, P4333), and 1% GlutaMAX (Thermo Fisher Scientific, 35050061) at 37°C in a humidified incubator containing 5% CO_2_. Cells were routinely passaged and used within ten passages. For transfection experiments, cells were plated at approximately 30% confluency in 60-mm tissue culture dishes (STEMCELL Technologies, 38070) or 24-well polystyrene plates (Corning, 351147) containing glass coverslips (CITOGLAS) pre-coated with 0.1 wt% gelatin (VWR, 9764). Upon reaching 50%-70% confluency, cells were transfected with the indicated plasmids using 40-kDa linear polyethyleneimine (PEI MAX; YEASEN Biotechnology, 40816ES) or Lipofectamine 3000 transfection kit (Thermo, L3000015). Following transfection, cells were maintained under standard culture conditions for an additional 8-24 h before subsequent experiments.

### Generation of clonal cell lines

Stable HEK293T cell lines expressing FC1 assembly-forming proteins were established using the PiggyBac transposon system. Briefly, HEK293T cells were co-transfected with PiggyBac transposon plasmids encoding the proteins assembly fragments fused to intein and fluorescent protein domain, and a puromycin resistance marker, together with a Super PiggyBac transposase expression plasmid (NovoPro). Transfection was carried out using polyethyleneimine (PEI; 1 mg/mL stock solution). At 48 h post-transfection, cells were subjected to puromycin selection (Gibco, A1113803), with the concentration gradually increased from 2 to 10 μg/mL over 1-2 weeks to enrich for stably integrated cells. Monoclonal populations were subsequently isolated by limiting dilution into 96-well plates, followed by expansion of individual cell-derived colonies. Established clones were screened for transgene expression and further evaluated for their functional performance. Selected clones were expanded and cryopreserved for subsequent experiments. Unless otherwise specified, FC1 assembly formation was induced in stable cell lines by treatment with 2 μg/mL doxycycline (DOX; GoldBio, D-500-1).

### Chemical stimulation

In general, clonal cell lines expressing FC1A split-fragment constructs designed to undergo activator-dependent dimerization in response to rapamycin, Ca^2+^, or various kinase activities were seeded onto gelatin-coated glass coverslips placed in 24-well plates. Upon reaching approximately 70% confluency, DOX was added to induce the production of FC1 scaffold and their corresponding split A-fragments capable of activator dependent dimerization. At 12 h after DOX induction, cells were treated with the indicated activators, including rapamycin (AmBeed, A656002), CaCl_2_ (Sigma-Aldrich, C4901) supplemented with ionomycin (calcium salt, Cayman Chemical, 11932), forskolin (MedChemExpress, HY-15371) combined with IBMX (MedChemExpress, HY-12318), Human platelet-derived growth factor (PDGF, GenScript, Z03707), mouse epidermal growth factor (EGF, GenScript, Z02972), phorbol 12-myristate 13-acetate (PMA, MedChemExpress, HY-18739), or phorbol 12,13-dibutyrate (PDBu, MedChemExpress, HY-18985). Unless otherwise specified, the final concentrations of the activators were as follows: 10 nM rapamycin for induced FKBP-FRB dimerization, 10 mM Ca^2+^/3 µM ionomycin for Ca^2+^ activation, 50 µM forskolin/100 µM IBMX for PKA activation, 100 nM PMA for PKC activation, 100 ng/mL PDGF for Akt activation, and 5 µM anisomycin for JNK activation. For Ca^2+^ recording experiments, Ca^2+^-free DMEM (Crystalgen, 226-021) supplemented with 2.5% fetal bovine serum (FBS) was used during stimulation to minimize background signals arising from residual Ca^2+^ in the culture medium and serum. For Ca^2+^ and PKA dose-response experiments, ionomycin (3 µM) and IBMX (100 µM) concentrations were held constant, respectively, while Ca^2+^ and forskolin concentrations were varied. When HTL timestamps are to be applied, recorders were incubated with JF_608_ or JF_669_ HTL dyes. All JF dyes were initially dissolved in DMSO to prepare 1 mM stock solutions and subsequently diluted in DMEM to a final concentration of 1 µM for in vitro experiments.

### High-throughput compound library screening

Clonal cell lines expressing both Ca^2+^- and PKA-responsive FC1 constructs were seeded in 96-well plates with glass-like polymer bottoms (Cellvis, P96-1.5P). Cells were treated with DOX and a nonfluorescent HaloTag ligand (Blank-HTL; Ambeed, A1197707) for 12 h to induce the formation of FC1 scaffold and their corresponding Ca^2+^- and PKA-responsive dimerization fragments. Following induction, cells were incubated with targeted compound library (25 μM, TargetMol, customized) diluted in JF_608_-containing DMEM for 4 h. All treatment conditions were supplemented with 5 mM CaCl_2_ and 50 μM IBMX to support extracellular Ca^2+^ availability and promote cAMP-dependent PKA signaling, respectively. After compound treatment, cells were washed three times with 1× PBS and incubated for an additional 12 h in DMEM containing JF_608_ at 37°C under 5% CO_2_, followed by fixation with 4% paraformaldehyde (PFA).

### Confocal imaging

Confocal fluorescence imaging was performed using Zeiss LSM 780 or LSM 980 confocal microscopes (Carl Zeiss). For four-color imaging of fluorescently labeled FC1 assemblies in cultured cells and tissues collected from in vivo experiments, spectral imaging was conducted using the lambda scanning mode. Fluorescent proteins and dyes were excited using 405 nm (Hoechst 33342 and BFP), 488 nm (GFP), 561 nm (JF_552_ and JF_608_), and 633 nm (JF_669_) laser lines. Images of individual FC1s were acquired using 63× oil-immersion or 40× water-immersion objectives. During lambda scanning, fluorescence emission spectra were simultaneously collected across 32 spectral channels spanning 410–695 nm using a QUASAR detector. Spectral separation of overlapping fluorescence signals was performed using the linear unmixing function implemented in ZEN Blue or ZEN Black software (Carl Zeiss). Reference emission spectra were collected from samples containing individual fluorescent labels under identical imaging conditions and subsequently used to resolve the corresponding fluorescence contributions in multispectral datasets.

### Vertebrate animals

C57BL/6 mice (The Jackson Laboratory, strain #000664, 4-8 weeks old) were used to establish syngeneic B16F10 melanoma models. Animals were maintained under controlled housing conditions at 22 ± 1°C and 30%–70% relative humidity, with a 12-h light/12-h dark cycle. All procedures involving animals were performed in compliance with institutional animal welfare policies and were approved by the Johns Hopkins University Animal Care and Use Committee (protocol numbers MO21E409 and MO24E325).

### In vivo timestamping

Temporal labeling of FC1 recorders in vivo was achieved through retro-orbital administration of blood-brain-barrier-permeable HTL dyes. JF_608_ or JF_552_ (kindly provided by the Lavis laboratory, Howard Hughes Medical Institute) were prepared by dissolving 100 nmol of dye in 100 μL of DMSO containing 10% Pluronic F127, followed by dilution with 400 μL of sterile saline to obtain a final concentration of 200 μM. Prior to dye administration, mice were anesthetized with isoflurane (3% for induction and 1.5% for maintenance), and adequate anesthesia was confirmed by the absence of a toe-pinch response. Under anesthesia, the eyelid was gently retracted to expose the eye, and 100 μL of the dye solution was administered into the retro-orbital venous sinus using a 31-gauge needle. Following administration, mice were returned to their home cages and monitored until full recovery from anesthesia, with particular attention to any signs of discomfort or adverse effects.

### B16F10 syngeneic melanoma model

To evaluate intracellular Ca^2+^ sensing in vivo, a syngeneic melanoma model was established using B16F10 clonal cells stably expressing the Ca^2+^-responsive FC1 A split fragment. Cells were harvested, resuspended in phosphate-buffered saline (PBS), and combined with Matrigel (Corning, 356231) at a 1:2 volume ratio. A total of 5 × 10^6^ cells were subcutaneously implanted into the flanks of C57BL/6 mice. Following implantation, tumor growth was monitored regularly, and mice were randomly allocated to experimental groups. Tumors used in this study were typically smaller than 1 cm in each dimension. Beginning 10 days after implantation, FC1 recorder formation was induced by intraperitoneal administration of doxycycline (DOX; 40 mg/kg) every 2 days, together with continuous supplementation of doxycycline (1 mg/mL) in the drinking water. To stimulate intracellular Ca^2+^ signaling, CaCl_2_ and ionomycin diluted in 1× PBS were administered via intratumoral and peritumoral injections at the indicated time points using a 31-gauge needle. Unless otherwise specified, CaCl_2_ (5 mM) and ionomycin (3 µM) were co-administered by injection into and around the tumors in a total volume of 200 µL. The solution was administered at five or more distinct injection sites spanning the tumor, with 5-min intervals between successive injections to allow the reagents to diffuse into the tumor tissue. During the procedure, mice were anesthetized with 4% isoflurane in air for induction, and anesthesia was maintained with 1-2% isoflurane throughout the procedure. For tumor collection, mice were euthanized by CO_2_ inhalation at a displacement rate of 50% of the chamber volume per minute for 10 min. Animals were subsequently transcardially perfused with 40 mL of ice-cold phosphate-buffered saline (PBS), followed by 40 mL of 4% paraformaldehyde (PFA) in PBS. After removal of the overlying skin, tumors were carefully dissected and post-fixed in 4% PFA overnight at 4°C. For fluorescence imaging, fixed tumor tissues were sectioned into 150-μm-thick slices using a vibratome (Leica) and subsequently stained with JF dyes when necessary.

### Image processing and data analysis

Fluorescence image processing and visualization were performed using Python, MATLAB, Fiji/ImageJ, and ZEN Blue software. Fluorescence intensity profiles were extracted manually or computationally along directions perpendicular to the edges of individual protein assemblies or the cell plasma membrane. Fluorescence intensities were averaged across a defined width perpendicular to the direction of each profile. Unless otherwise specified, the onset of each fluorescence band was defined as the intersection between the baseline and a tangent drawn at 50% of the maximum intensity on the rising edge of the fluorescence profile. Fluorescence peak positions were identified as the locations of maximum intensity. To correct spatial variations in fluorescence intensity, raw confocal images, particularly those acquired in the Hoechst channel, were processed using the BaSiC plugin in Fiji/ImageJ. For large-area tissue imaging in in vivo experiments, stitching artifacts and misalignments between adjacent image tiles were corrected using the stitching function in ZEN Blue software. Shading correction was subsequently applied to minimize intensity discontinuities across tile boundaries and improve image uniformity.

### Automatic profiling

#### Protein assembly detection and profile extraction

FC1 particles were segmented from the HT channel after Gaussian smoothing (σ = 1 pixel), triangle thresholding, and morphological grayscale reconstruction. Connected regions smaller than 0.5 µm² were excluded; no circularity cutoff was applied. Each assembly contour was refined with a morphological active contour, and its orientation was estimated with a Hough transform. Line profiles from HT and the GFP and BFP recording channels were sampled along this orientation using a 0.75-µm-wide strip with 500 longitudinal samples. Intensities were averaged across the strip width. Unsmoothed sampled profiles were retained for intensity analysis; companion profiles smoothed at σ = 0.08 µm were used to locate profile features.

#### Assembly-associated cell and membrane measurement

Each profiled FC1 assembly was matched to its CZI image by its segmentation identifier. The BFP recording channel was used to infer the surrounding cell boundary through wall enhancement, seeded watershed segmentation, and boundary refinement. Boundary segments lacking a supported wall signal were excluded, and a 0.9-µm region around assemblies was omitted to avoid signal contamination. Along each accepted boundary, perpendicular intensity profiles were sampled at approximately 0.1-µm intervals and searched within ±1 µm for a membrane peak. For each recording channel, the median of the peak intensities from complete profiles defined that assembly’s assigned-cell membrane reference. Membrane measurements used images smoothed with a 0.1-µm Gaussian filter. Cell assignments and boundary-quality measures were retained for review.

#### Assembly-core measurement and intensity correction

For each FC1 assembly, a core region was defined by the dim center regions within individual particles, retaining pixels at least 0.50 µm inside the segmented boundary of the core. The median intensity of the unsmoothed image pixels in this region provided an assembly-specific baseline for each recording channel. This baseline was subtracted from every point of the corresponding line profile. The resulting profile was divided by the same channel’s membrane intensity measured from the cell assigned to that assembly:

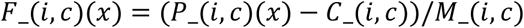

where *P*_(*i*, *c*)(*x*) is the intensity profile of assembly, *i* in recording channel, *C*_(*i*, *c*) is the median core intensity of that assembly in the same channel, and *M*_(*i*, *c*) is the corresponding membrane intensity of its assigned cell.

Following the assembly detection and profile extraction procedures described above, profiles from several in cellulo FC1 experiments, including the time-decoding experiments, were processed using a feature-based workflow. For each extracted intensity profile, a critical point was identified on the rising or falling edge at the intersection of a locally fitted tangent with a selected baseline. For analyses of relative timing, two user-selected reference channels defined Timestamp 1 and Timestamp 2. The position of each signal feature relative to these references was calculated using the cubic spatial model (r^3^ – r_1_^3^)/(r_2_^3^ – r_1_^3^). Left and right feature positions were analyzed separately or averaged before this calculation. When channel-centering correction was applied, each channel profile was shifted so that the midpoint of its two detected features coincided with the profile center.

### Statistics and reproducibility

Sample sizes for individual experiments are specified in the corresponding figure legends. No statistical power analysis was performed to determine sample sizes, which were chosen based on previous studies. Unless otherwise indicated, in vitro experiments included three independent cell cultures per group, whereas animal experiments involved three mice per group. Animals were randomly allocated to experimental groups. The investigators were not blinded to experimental group assignments during data collection and analysis. Statistical comparisons between two independent groups were performed using two-sided Welch’s t-tests. When multiple pairwise comparisons were conducted using Welch’s t-tests, P values were adjusted using the Holm method, unless otherwise indicated. For experiments involving multiple treatment groups and a shared control, one-way ANOVA followed by Dunnett’s multiple-comparisons test was performed. For the GPCR compound screen, per-image mean top-5% intensities were compared with the negative control using two-sided Welch’s t-tests. For large-scale multiplexed compound screening, the resulting P values were adjusted separately for GFP and BFP across 204 comparisons per channel using the Benjamini-Hochberg procedure, with a 5% false discovery rate threshold. A positive response required a BH-adjusted q value < 0.05 and a group mean top-5% intensity greater than the negative-control mean. Statistical significance was defined as P < 0.05, with significance levels indicated as follows: *P < 0.05, **P < 0.01, ***P < 0.001, and ****P < 0.0001; ns, not significant. Representative microscopy images were selected from experiments involving at least three independent cell cultures or two individual animals and are presented throughout the main and supplementary figures.

## Acknowledgments

We thank Dr. Marc Ostermeier for helpful discussion. This work is supported by National Institutes of Health (NIH) National Institute of General Medical Sciences (NIGMS) grant R35GM147274 (D.L., Y.W., J.L., Y.Y., Z.Z.), Department of Defense (DoD) Air Force Office of Scientific Research (AFOSR) Young Investigator Program (YIP) grant FA9550-23-1-0174 (D.L., Y.W.), National Science Foundation (NSF) Division of Materials Research (DMR) Award 2348276 (D.L. and J.L.), NIH BRAIN Initiative grant R21EY035955 (D.L., Y.S., Z.Z.), David and Lucile Packard Foundation (D.L.), Kavli Neuroscience Discovery Institute Distinguished Graduate Fellowship (Y.Y., Y.S.), Johns Hopkins Discovery Award (D.L., D.E.B.).

## Author contributions

D.L. conceived the project. D.L., C.S., and Y.W. designed the experiments. C.S. and Y.W. designed and cloned the plasmids and performed the screening in culture cells. C.S. developed the clonal cell lines, performed reporter characterizations in cultured cells and acquired the imaging data. C.S. and J.L established the B16-F10 tumor model, performed the *in vivo* experiments in tumor and acquired the data. C.S. established the compound screening platform. Z.Z. developed codes for segmentation, profile extraction, and data analysis. J.B.G. and L.D.L synthesized the JF dyes. J.L., Y.Y, R.X. Y.S. assisted on other characterizations. D.L. and C.S. wrote the paper. All authors participated in the revision of the manuscript.

