## Supplementary materials for "Scalable direct mapping of signal-transduction dynamics using protein-assembly recorders"

[1]Department of Materials Science and Engineering, Whiting School of Engineering, Johns Hopkins University, Baltimore, MD, USA. [2]Institute for NanoBiotechnology, Whiting School of Engineering, Johns Hopkins University, Baltimore, MD, USA. [3]Kavli Neuroscience Discovery Institute, Johns Hopkins University, Baltimore, MD, USA. [4]Janelia Research Campus, Howard Hughes Medical Institute, Ashburn, VA, USA. [5]Solomon H. Snyder Department of Neuroscience, School of Medicine, Johns Hopkins University, Baltimore, MD, USA. [6]Center for Cell Dynamics, School of Medicine, Johns Hopkins University, Baltimore, MD, USA.

### Email: dclin@jhu.edu

### Supplementary Methods

#### Time-lapse imaging

To characterize the growth kinetics of intracellular protein crystals, cells expressing the indicated constructs were cultured in 8-well glass-bottom chambers (Cellvis, C8-1.5H-N) and subjected to time-lapse fluorescence imaging using a Zeiss Axio Observer wide-field epifluorescence microscope (Carl Zeiss). Throughout image acquisition, cells were maintained at 37°C in a humidified atmosphere containing 5% $CO_2$. Focal stability was automatically maintained using the Definite Focus 3 system to minimize focus drift during prolonged imaging.

#### Cell viability assay

To evaluate the effects of FC1 recorder growth on cell viability, clonal cell lines expressing rapamycin, $Ca^{2+}$, or PKA-responsive FC1-based constructs were subjected to live/dead staining at 1, 2, and 3 days following DOX induction. Cells were stained with Calcein-AM (2 μM, Invitrogen, C34852) and ethidium homodimer-1 (2 μM, EthD-1; chemodex, E0012) to identify viable and nonviable cells, respectively. Hoechst staining was additionally performed to determine the total number of cells. Cell viability was calculated by subtracting the number of EthD-1-positive cells from the total number of Hoechst-positive nuclei.

#### Protein assembly growth dynamics

Time-lapse fluorescence images were computationally analyzed to quantify the growth dynamics of individual protein assemblies. FC1 boundaries were initially enhanced using adaptive thresholding and Sobel edge detection, followed by distance transformation to identify particle centers through local intensity maxima. Protein assembly regions were subsequently segmented based on estimated particle radii, fluorescence intensity cutoffs, and background thresholds. To reconstruct individual FC1 trajectories, particles were tracked backward in time, beginning with the final frame of each image sequence. Correspondence between particles in consecutive frames was established using a linear assignment algorithm that minimized a cost function incorporating differences in centroid position, projected area, and fluorescence intensity. The resulting trajectories were inspected, and tracks exhibiting incorrect particle assignments were excluded from subsequent analyses. FC1 growth was quantified from the two-dimensional projected area (A, in pixels) using a volume index proportional to $A^{3/2}$. The volume index was subsequently normalized to compare protein assembly growth dynamics in the presence or absence of sensing activators.

### Protein constructs in this study

#### GFP–6XGGS–FC1AN[T18]–NrdJ-1$N^{Cage}$–FKBP–CAAX

SKGEELFTGVVPILVELDGDVNGYKFSVSGEGEGDATYGKLTLKFICTTGKLPVPWPTL
VTTLTYGVQCFSRYPDHMKRHDFFKSAMPEGYVQERTIFFKDDGNYKTRAEVKFEGD
TLVNRIELKGIDFKEDGNILGHKLEYNYNSHNVYIMADKQKNGIKANFKTRHNIEDGGVQ
LADHYQQNTPIGDDPVLLPDNHYLSTQSALSKDPNEKRDHMVILEFVTAAGITHGMDEL
YKGGSGGSGGSGGSGGSGGSSKAKIGIVTVSDRASAGITNPCCLVGSSEIITRNYGKT
TIKEVVEIFDNDKNIQVLAFNTHTDNIEWAPIKAAQLTRPNAELVELEIDTLHGVKTIRCTP
DHPVYTKNRGYVRADELTDDDELVVAIENLYGDEVDGYFQGMEAETYIGKLKSRKIVSN
EDTYDIQTSTHNFFANDNSAGGVQVETISPGDGRTFPKRGQTCVVHYTGMLEDGKKF
DSSRDRNKPFKFMLGKQEVIRGWEEGVAQMSVGQRAKLTISPDYAYGATGHPGIIPPH
ATLVFDVELLKLEGSGSGSKKKKKKSKTKCVIM

#### FRB–NrdJ-1$C^{Cage}$–FC1AC[T18]

RVAILWHEMWHEGLEEASRLYFGERNVKGMFEVLEPLHAMMERGPQTLKETSFNQAY
GRDLMEAQEWCRKYMKSGNVKDLTQAWDLYYHVFRRISGNGNGNAELVELEIKTLHG
VKTIRCTPDHPVYTKNRGYVRADELTDDDELVVAIENLYGDEVDGYFQGMEAKTYIGKL
KSRKIVSNEDTYDIQTSTHNFFANDILVHNSADISGKAIILALNLYLTSEWEPIYQVIPDEQ
KVIERTLIKMADIQDCCLIVTTGGTGPAKRDVTPEATEAVCDRMMPGFGELMRAESLKE
VPTAILSRQTAGLRGDSLIVNLPGDPASISDCLLAVFPAIPYCIDLMEGPYLECNEAMIKP
FRPKAK

#### GFP–6XGGS–FC1AN[T18]–NrdJ-1$N^{Cage}$–CaM [M2]–CAAX

SKGEELFTGVVPILVELDGDVNGYKFSVSGEGEGDATYGKLTLKFICTTGKLPVPWPTL
VTTLTYGVQCFSRYPDHMKRHDFFKSAMPEGYVQERTIFFKDDGNYKTRAEVKFEGD
TLVNRIELKGIDFKEDGNILGHKLEYNYNSHNVYIMADKQKNGIKANFKTRHNIEDGGVQ
LADHYQQNTPIGDDPVLLPDNHYLSTQSALSKDPNEKRDHMVILEFVTAAGITHGMDEL
YKGGSGGSGGSGGSGGSGGSSKAKIGIVTVSDRASAGITCLVGSSEIITRNYGKTTIKE
VVEIFDNDKNIQVLAFNTHTDNIEWAPIKAAQLTRPNAELVELEIDTLHGVKTIRCTPDHP
VYTKNRGYVRADELTDDDELVVAIENLYGDEVDGYFQGMEAETYIGKLKSRKIVSNEDT
YDIQTSTHNFFANDNSAGMDQLTEEQIAEFKEAFSLLDKDGDGTITTKELGTGMRSLGQ
NPTEAELQDMINEVDADGDGTIDFPEFLTMMARKMKYTDSEEEIREAFRVFDKDGNGY
ISAAELRHVMTNLGEKLTDEEVDEMIREADIDGDGQVNYEEFVQMMTAKGSGSGSKKK
KKKSKTKCVIM

**1×M2–NrdJ-1$C^{Cage}$–FC1AC[T18]**

FNARRKLAGAILFTMLATRNFSSGNGNGNAELVELEIKTLHGVKTIRCTPDHPVYTKNRGYVRADELTDDDELVVAIENLYGDEVDGYFQGMEAKTYIGKLKSRKIVSNEDTYDIQTSTHNFFANDILVHNSADISGKAIILALNLYLTSEWEPIYQVIPDEQKVIERTLIKMADIQDCCLIVTTGGTGPAKRDVTPEATEAVCDRMMPGFGELMRAESLKEVPTAILSRQTAGLRGDSLIVNLPGDPASISDCLLAVFPAIPYCIDLMEGPYLECNEAMIKPFRPKAK

**2×M2–NrdJ-1$C^{Cage}$–FC1AC[T18]**

FNARRKLAGAILFTMLATRNFSGSFNARRKLAGAILFTMLATRNFSSGNGNGNAELVELEIKTLHGVKTIRCTPDHPVYTKNRGYVRADELTDDDELVVAIENLYGDEVDGYFQGMEAKTYIGKLKSRKIVSNEDTYDIQTSTHNFFANDILVHNSADISGKAIILALNLYLTSEWEPIYQVIPDEQKVIERTLIKMADIQDCCLIVTTGGTGPAKRDVTPEATEAVCDRMMPGFGELMRAESLKEVPTAILSRQTAGLRGDSLIVNLPGDPASISDCLLAVFPAIPYCIDLMEGPYLECNEAMIKPFRPKAK

**3×M2–NrdJ-1$C^{Cage}$–FC1AC[T18]**

FNARRKLAGAILFTMLATRNFSGSFNARRKLAGAILFTMLATRNFSGSFNARRKLAGAILFTMLATRNFSSGNGNGNAELVELEIKTLHGVKTIRCTPDHPVYTKNRGYVRADELTDDDELVVAIENLYGDEVDGYFQGMEAKTYIGKLKSRKIVSNEDTYDIQTSTHNFFANDILVHNSADISGKAIILALNLYLTSEWEPIYQVIPDEQKVIERTLIKMADIQDCCLIVTTGGTGPAKRDVTPEATEAVCDRMMPGFGELMRAESLKEVPTAILSRQTAGLRGDSLIVNLPGDPASISDCLLAVFPAIPYCIDLMEGPYLECNEAMIKPFRPKAK

**GFP–6XGGS–FC1AN[T18]–NrdJ-1$N^{Cage}$–CaM [M13]–CAAX**

SKGEELFTGVVPILVELDGDVNGYKFSVSGEGEGDATYGKLTLKFICTTGKLPVPWPTLVTTLTYGVQCFSRYPDHMKRHDFFKSAMPEGYVQERTIFFKDDGNYKTRAEVKFEGDTLVNRIELKGIDFKEDGNILGHKLEYNYNSHNVYIMADKQKNGIKANFKTRHNIEDGGVQLADHYQQNTPIGDDPVLLPDNHYLSTQSALSKDPNEKRDHMVILEFVTAAGITHGMDELYKGGSGGSGGSGGSGGSGGSSKAKIGIVTVSDRASAGITCLVGSSEIITRNYGKTTIKEVVEIFDNDKNIQVLAFNTHTDNIEWAPIKAAQLTRPNAELVELEIDTLHGVKTIRCTPDHPVYTKNRGYVRADELTDDDELVVAIENLYGDEVDGYFQGMEAETYIGKLKSRKIVSNEDTYDIQTSTHNFFANDNSAGMDQLTEEQIAEFKEAFSLFDKDGDGTITTKELGTVMRSLGQNPTEAELQDMINEVDADGDGTIDFPEFLTMMARKMKDTDSEEEIREAFRVFDKDGNGYISAAELRHVMTNLGEKLTDEEVDEMIREADIDGDGQVNYEEFVVMMTAKGGSGGSKKKKKKSKTKCVIM

**2×M13 [Caprola1]–NrdJ-1C$^{Cage}$–FC1AC[T18]**

RVDSSRRKWNKTGHALRAIGRLSSLEGSRVDSSRRKWNKTGHALRAIGRLSSLESGNGNGNAELVELEIKTLHGVKTIRCTPDHPVYTKNRGYVRADELTDDDELVVAIENLYGDEVDGYFQGMEAKTYIGKLKSRKIVSNEDTYDIQTSTHNFFANDILVHNSADISGKAIILALNLYLTSEWEPIYQVIPDEQKVIERTLIKMADIQDCCLIVTTGGTGPAKRDVTPEATEAVCDRMMPGFGELMRAESLKEVPTAILSRQTAGLRGDSLIVNLPGDPASISDCLLAVFPAIPYCIDLMEGPYLECNEAMIKPFRPKAK

**2×M13 [Caprola5]–NrdJ-1C$^{Cage}$–FC1AC[T18]**

RVDSSRRKFNKTAHALRAIGRLSSLEGSRVDSSRRKFNKTAHALRAIGRLSSLESGNGNGNAELVELEIKTLHGVKTIRCTPDHPVYTKNRGYVRADELTDDDELVVAIENLYGDEVDGYFQGMEAKTYIGKLKSRKIVSNEDTYDIQTSTHNFFANDILVHNSADISGKAIILALNLYLTSEWEPIYQVIPDEQKVIERTLIKMADIQDCCLIVTTGGTGPAKRDVTPEATEAVCDRMMPGFGELMRAESLKEVPTAILSRQTAGLRGDSLIVNLPGDPASISDCLLAVFPAIPYCIDLMEGPYLECNEAMIKPFRPKAK

**2×M13 [Caprola9]–NrdJ-1C$^{Cage}$–FC1AC[T18]**

RVDSSRRKMNKTGHALRAIGRLSSLEGSRVDSSRRKMNKTGHALRAIGRLSSLESGNGNGNAELVELEIKTLHGVKTIRCTPDHPVYTKNRGYVRADELTDDDELVVAIENLYGDEVDGYFQGMEAKTYIGKLKSRKIVSNEDTYDIQTSTHNFFANDILVHNSADISGKAIILALNLYLTSEWEPIYQVIPDEQKVIERTLIKMADIQDCCLIVTTGGTGPAKRDVTPEATEAVCDRMMPGFGELMRAESLKEVPTAILSRQTAGLRGDSLIVNLPGDPASISDCLLAVFPAIPYCIDLMEGPYLECNEAMIKPFRPKAK

**2×M13 [Caprola15]–NrdJ-1C$^{Cage}$–FC1AC[T18]**

RVDSSRRKFNKDGHALRAIGRLSSLEGSRVDSSRRKFNKDGHALRAIGRLSSLESGNGNGNAELVELEIKTLHGVKTIRCTPDHPVYTKNRGYVRADELTDDDELVVAIENLYGDEVDGYFQGMEAKTYIGKLKSRKIVSNEDTYDIQTSTHNFFANDILVHNSADISGKAIILALNLYLTSEWEPIYQVIPDEQKVIERTLIKMADIQDCCLIVTTGGTGPAKRDVTPEATEAVCDRMMPGFGELMRAESLKEVPTAILSRQTAGLRGDSLIVNLPGDPASISDCLLAVFPAIPYCIDLMEGPYLECNEAMIKPFRPKAK

**GFP–6XGGS–FC1AN[T18]–NrdJ-1N$^{Cage}$–14-3-3τ–CAAX**

SKGEELFTGVVPILVELDGDVNGYKFSVSGEGEGDATYGKLTLKFICTTGKLPVPWPTL
VTTLTYGVQCFSRYPDHMKRHDFFKSAMPEGYVQERTIFFKDDGNYKTRAEVKFEGD
TLVNRIELKGIDFKEDGNILGHKLEYNYNSHNVYIMADKQKNGIKANFKTRHNIEDGGVQ
LADHYQQNTPIGDDPVLLPDNHYLSTQSALSKDPNEKRDHMVILEFVTAAGITHGMDEL
YKGGSGGSGGSGGSGGSGGSSKAKIGIVTVSDRASAGITCLVGSSEIITRNYGKTTIKE
VVEIFDNDKNIQVLAFNTHTDNIEWAPIKAAQLTRPNAELVELEIDTLHGVKTIRCTPDHP
VYTKNRGYVRADELTDDDELVVAIENLYGDEVDGYFQGMEAETYIGKLKSRKIVSNEDT
YDIQTSTHNFFANDNSAGMEKTELIQKAKLAEQAERYDDMATCMKAVTEQGAELSNEE
RNLLSVAYKNVVGGRRSAWRVISSIEQKTDTSDKKLQLIKDYREKVESELRSICTTVLEL
LDKYLIANATNPESKVFYLKMKGDYFRYLAEVACGDDRKQTIDNSQGAYQEAFDISKKE
MQPTHPIRLGLALNFSVFYYEILNNPELACTLAKTAFDEAIAELDTLNEDSYKDSTLIMQL
LRDNLTLWTSDSGSGSGSKKKKKKSKTKCVIM

**1×PKAsub[14-3-3τ]–NrdJ-1$C^{Cage}$–FC1AC[T18]**

AGGTGGSLRRASLPGTGGSELSGNGNGNAELVELEIKTLHGVKTIRCTPDHPVYTKNR
GYVRADELTDDDELVVAIENLYGDEVDGYFQGMEAKTYIGKLKSRKIVSNEDTYDIQTST
HNFFANDILVHNSADISGKAIILALNLYLTSEWEPIYQVIPDEQKVIERTLIKMADIQDCCLI
VTTGGTGPAKRDVTPEATEAVCDRMMPGFGELMRAESLKEVPTAILSRQTAGLRGDSL
IVNLPGDPASISDCLLAVFPAIPYCIDLMEGPYLECNEAMIKPFRPKAK

**2×PKAsub[14-3-3τ]–NrdJ-1$C^{Cage}$–FC1AC[T18]**

AGGTGGSLRRASLPGTGGSELGSAGGTGGSLRRASLPGTGGSELSGNGNGNAELVE
LEIKTLHGVKTIRCTPDHPVYTKNRGYVRADELTDDDELVVAIENLYGDEVDGYFQGME
AKTYIGKLKSRKIVSNEDTYDIQTSTHNFFANDILVHNSADISGKAIILALNLYLTSEWEPIY
QVIPDEQKVIERTLIKMADIQDCCLIVTTGGTGPAKRDVTPEATEAVCDRMMPGFGELM
RAESLKEVPTAILSRQTAGLRGDSLIVNLPGDPASISDCLLAVFPAIPYCIDLMEGPYLEC
NEAMIKPFRPKAK

**3×PKAsub[14-3-3τ]–NrdJ-1$C^{Cage}$–FC1AC[T18]**

AGGTGGSLRRASLPGTGGSELGSAGGTGGSLRRASLPGTGGSELGSAGGTGGSLRR
ASLPGTGGSELSGNGNGNAELVELEIKTLHGVKTIRCTPDHPVYTKNRGYVRADELTD
DDELVVAIENLYGDEVDGYFQGMEAKTYIGKLKSRKIVSNEDTYDIQTSTHNFFANDILV
HNSADISGKAIILALNLYLTSEWEPIYQVIPDEQKVIERTLIKMADIQDCCLIVTTGGTGPA
KRDVTPEATEAVCDRMMPGFGELMRAESLKEVPTAILSRQTAGLRGDSLIVNLPGDPA
SISDCLLAVFPAIPYCIDLMEGPYLECNEAMIKPFRPKAK

**GFP–6XGGS–FC1AN[T18]–NrdJ-1N$^{Cage}$–FHA1–CAAX**

SKGEELFTGVVPILVELDGDVNGYKFSVSGEGEGDATYGKLTLKFICTTGKLPVPWPTL
VTTLTYGVQCFSRYPDHMKRHDFFKSAMPEGYVQERTIFFKDDGNYKTRAEVKFEGD
TLVNRIELKGIDFKEDGNILGHKLEYNYNSHNVYIMADKQKNGIKANFKTRHNIEDGGVQ
LADHYQQNTPIGDDPVLLPDNHYLSTQSALSKDPNEKRDHMVILEFVTAAGITHGMDEL
YKGGSGGSGGSGGSGGSGGSSKAKIGIVTVSDRASAGITCLVGSSEIITRNYGKTTIKE
VVEIFDNDKNIQVLAFNTHTDNIEWAPIKAAQLTRPNAELVELEIDTLHGVKTIRCTPDHP
VYTKNRGYVRADELTDDDELVVAIENLYGDEVDGYFQGMEAETYIGKLKSRKIVSNEDT
YDIQTSTHNFFANDNSAGKFSQEQIGENIVCRVICTTGQIPIRDLSADISQVLKEKRSIKK
VWTFGRNPACDYHLGNISRLSNKHFQILLGEDGNLLLNDISTNGTWLNGQKVEKNSNQ
LLSQGDEITVGVGVESDILSLVIFINDKFKQCLEQNKVDRGSGSGSKKKKKKSKTKCVIM

**GFP–6XGGS–FC1AN[T18]–NrdJ-1N$^{Cage}$–WW–CAAX**

SKGEELFTGVVPILVELDGDVNGYKFSVSGEGEGDATYGKLTLKFICTTGKLPVPWPTL
VTTLTYGVQCFSRYPDHMKRHDFFKSAMPEGYVQERTIFFKDDGNYKTRAEVKFEGD
TLVNRIELKGIDFKEDGNILGHKLEYNYNSHNVYIMADKQKNGIKANFKTRHNIEDGGVQ
LADHYQQNTPIGDDPVLLPDNHYLSTQSALSKDPNEKRDHMVILEFVTAAGITHGMDEL
YKGGSGGSGGSGGSGGSGGSSKAKIGIVTVSDRASAGITCLVGSSEIITRNYGKTTIKE
VVEIFDNDKNIQVLAFNTHTDNIEWAPIKAAQLTRPNAELVELEIDTLHGVKTIRCTPDHP
VYTKNRGYVRADELTDDDELVVAIENLYGDEVDGYFQGMEAETYIGKLKSRKIVSNEDT
YDIQTSTHNFFANDNSAGMADEEKLPPGWEKRMSRSSGRVYYFNHITNASQWERPS
GNSSSGGKNGQGEPARGSGSGSKKKKKKSKTKCVIM

**2×PKAsub[FHA1]–NrdJ-1C$^{Cage}$–FC1AC[T18]**

LRRATLVDGGTGGSELGSLRRATLVDGGTGGSELSGNGNGNAELVELEIKTLHGVKTIR
CTPDHPVYTKNRGYVRADELTDDDELVVAIENLYGDEVDGYFQGMEAKTYIGKLKSRKI
VSNEDTYDIQTSTHNFFANDILVHNSADISGKAIILALNLYLTSEWEPIYQVIPDEQKVIER
TLIKMADIQDCCLIVTTGGTGPAKRDVTPEATEAVCDRMMPGFGELMRAESLKEVPTAI
LSRQTAGLRGDSLIVNLPGDPASISDCLLAVFPAIPYCIDLMEGPYLECNEAMIKPFRPKA
K

**2×AKTsub–NrdJ-1C$^{Cage}$–FC1AC[T18]**

PRPRSCTWPDPRPEFGGTGGSELGSPRPRSCTWPDPRPEFGGTGGSELSGNGNGN
AELVELEIKTLHGVKTIRCTPDHPVYTKNRGYVRADELTDDDELVVAIENLYGDEVDGYF
QGMEAKTYIGKLKSRKIVSNEDTYDIQTSTHNFFANDILVHNSADISGKAIILALNLYLTSE

WEPIYQVIPDEQKVIERTLIKMADIQDCCLIVTTGGTGPAKRDVTPEATEAVCDRMMPGFGELMRAESLKEVPTAILSRQTAGLRGDSLIVNLPGDPASISDCLLAVFPAIPYCIDLMEGPYLECNEAMIKPFRPKAK

#### 2×PKCsub[FHA1]–NrdJ-1$C^{Cage}$–FC1AC[T18]

RFRRFQTLKDKAKAGGTGGSELGSRFRRFQTLKDKAKAGGTGGSELSGNGNGNAELVELEIKTLHGVKTIRCTPDHPVYTKNRGYVRADELTDDDELVVAIENLYGDEVDGYFQGMEAKTYIGKLKSRKIVSNEDTYDIQTSTHNFFANDILVHNSADISGKAIILALNLYLTSEWEPIYQVIPDEQKVIERTLIKMADIQDCCLIVTTGGTGPAKRDVTPEATEAVCDRMMPGFGELMRAESLKEVPTAILSRQTAGLRGDSLIVNLPGDPASISDCLLAVFPAIPYCIDLMEGPYLECNEAMIKPFRPKAK

#### 2×ERKsub[WW]–NrdJ-1$C^{Cage}$–FC1AC[T18]

PDVPRTPVGKAKLSFQFPRARGGTGGSELGSPDVPRTPVGKAKLSFQFPRARGGTGGSELSGNGNGNAELVELEIKTLHGVKTIRCTPDHPVYTKNRGYVRADELTDDDELVVAIENLYGDEVDGYFQGMEAKTYIGKLKSRKIVSNEDTYDIQTSTHNFFANDILVHNSADISGKAIILALNLYLTSEWEPIYQVIPDEQKVIERTLIKMADIQDCCLIVTTGGTGPAKRDVTPEATEAVCDRMMPGFGELMRAESLKEVPTAILSRQTAGLRGDSLIVNLPGDPASISDCLLAVFPAIPYCIDLMEGPYLECNEAMIKPFRPKAK

#### 2×JNKsub–NrdJ-1$C^{Cage}$–FC1AC[T18]

DSVKTPEDEGNPLLEQLEKKGGTGGSELGSDSVKTPEDEGNPLLEQLEKKGGTGGSELSGNGNGNAELVELEIKTLHGVKTIRCTPDHPVYTKNRGYVRADELTDDDELVVAIENLYGDEVDGYFQGMEAKTYIGKLKSRKIVSNEDTYDIQTSTHNFFANDILVHNSADISGKAIILALNLYLTSEWEPIYQVIPDEQKVIERTLIKMADIQDCCLIVTTGGTGPAKRDVTPEATEAVCDRMMPGFGELMRAESLKEVPTAILSRQTAGLRGDSLIVNLPGDPASISDCLLAVFPAIPYCIDLMEGPYLECNEAMIKPFRPKAK

#### 2×PKCsub-1[14-3-3τ]–NrdJ-1$C^{Cage}$–FC1AC[T18]

AGGTGGSRRSHSLPGTGGSELGSAGGTGGSRRSHSLPGTGGSELSGNGNGNAELVELEIKTLHGVKTIRCTPDHPVYTKNRGYVRADELTDDDELVVAIENLYGDEVDGYFQGMEAKTYIGKLKSRKIVSNEDTYDIQTSTHNFFANDILVHNSADISGKAIILALNLYLTSEWEPIYQVIPDEQKVIERTLIKMADIQDCCLIVTTGGTGPAKRDVTPEATEAVCDRMMPGFGELM

RAESLKEVPTAILSRQTAGLRGDSLIVNLPGDPASISDCLLAVFPAIPYCIDLMEGPYLEC
NEAMIKPFRPKAK

**2×PKCsub-2[14-3-3τ]–NrdJ-1$C^{Cage}$–FC1AC[T18]**

AGGTGGSLKKRSASLPKKGTGGSELGSAGGTGGSLKKRSASLPKKGTGGSELSGNG
NGNAELVELEIKTLHGVKTIRCTPDHPVYTKNRGYVRADELTDDDELVVAIENLYGDEVD
GYFQGMEAKTYIGKLKSRKIVSNEDTYDIQTSTHNFFANDILVHNSADISGKAIILALNLYL
TSEWEPIYQVIPDEQKVIERTLIKMADIQDCCLIVTTGGTGPAKRDVTPEATEAVCDRMM
PGFGELMRAESLKEVPTAILSRQTAGLRGDSLIVNLPGDPASISDCLLAVFPAIPYCIDLM
EGPYLECNEAMIKPFRPKAK

**GFP–iPAK4N[F40]–NrdJ-1$N^{Cage}$–FKBP–CAAX**

SKGEELFTGVVPILVELDGDVNGYKFSVSGEGEGDATYGKLTLKFICTTGKLPVPWPTL
VTTLTYGVQCFSRYPDHMKRHDFFKSAMPEGYVQERTIFFKDDGNYKTRAEVKFEGD
TLVNRIELKGIDFKEDGNILGHKLEYNYNSHNVYIMADKQKNGIKANFKTRHNIEDGGVQ
LADHYQQNTPIGDDPVLLPDNHYLSTQSALSKDPNEKRDHMVILEFVTAAGITHGMDEL
YKSGGSEAEDWTAALLNRGRSRQPLVLGDNCFADLVHNWMELPEEFCLVGSSEIITRN
YGKTTIKEVVEIFDNDKNIQVLAFNTHTDNIEWAPIKAAQLTRPNAELVELEIDTLHGVKTI
RCTPDHPVYTKNRGYVRADELTDDDELVVAIENLYGDEVDGYFQGMEAETYIGKLKSR
KIVSNEDTYDIQTSTHNFFANDNSAGGVQVETISPGDGRTFPKRGQTCVVHYTGMLED
GKKFDSSRDRNKPFKFMLGKQEVIRGWEEGVAQMSVGQRAKLTISPDYAYGATGHPGI
IPPHATLVFDVELLKLEGSGSGSKKKKKKSKTKCVIM

**FRB–NrdJ-1$C^{Cage}$–iPAK4C[F40]**

RVAILWHEMWHEGLEEASRLYFGERNVKGMFEVLEPLHAMMERGPQTLKETSFNQAY
GRDLMEAQEWCRKYMKSGNVKDLTQAWDLYYHVFRRISGNGNGNAELVELEIKTLHG
VKTIRCTPDHPVYTKNRGYVRADELTDDDELVVAIENLYGDEVDGYFQGMEAKTYIGKL
KSRKIVSNEDTYDIQTSTHNFFANDILVHNSPAAPAVPGPPGPRSPQREPQRVSHEQFR
AALQLVVDPGDPRSYLDNFIKIGEGSTGIVCIATVRSSGKLVAVKKMDLRKQQRRELLFN
EVVIMRDYQHENVVEMYNSYLVGDELWVVMEFLEGGALTDIVTHTRMNEEQIAAVCLA
VLQALSVLHAQGVIHRDIKSDSILLTHDGRVKLSDFGFCAQVSKEVPRRKSLVGTPYWM
APELISRLPYGPEVDIWSLGIMVIEMVDGEPPYFNEPPLKAMKMIRDNLPPRLKNLHKV
SPSLKGFLDRLLVRDPAQRATAAELLKHPFLAKAGPPASIVPLMRQNRTR

**GFP–IC1N[L17]–NrdJ-1$N^{Cage}$–FKBP–CAAX**

SKGEELFTGVVPILVELDGDVNGYKFSVSGEGEGDATYGKLTLKFICTTGKLPVPWPTL
VTTLTYGVQCFSRYPDHMKRHDFFKSAMPEGYVQERTIFFKDDGNYKTRAEVKFEGD
TLVNRIELKGIDFKEDGNILGHKLEYNYNSHNVYIMADKQKNGIKANFKTRHNIEDGGVQ
LADHYQQNTPIGDDPVLLPDNHYLSTQSALSKDPNEKRDHMVILEFVTAAGITHGMDEL
YKGGSGGSGGSGGSGGSGGSALAYVMLGLLLSLLNRLCLVGSSEIITRNYGKTTIKEVV
EIFDNDKNIQVLAFNTHTDNIEWAPIKAAQLTRPNAELVELEIDTLHGVKTIRCTPDHPVY
TKNRGYVRADELTDDDELVVAIENLYGDEVDGYFQGMEAETYIGKLKSRKIVSNEDTYD
IQTSTHNFFANDNSAGGVQVETISPGDGRTFPKRGQTCVVHYTGMLEDGKKFDSSRD
RNKPFKFMLGKQEVIRGWEEGVAQMSVGQRAKLTISPDYAYGATGHPGIIPPHATLVFD
VELLKLEGSGSGSKKKKKKSKTKCVIM

**FRB–NrdJ-1C$^{Cage}$–IC1C[L17]**

RVAILWHEMWHEGLEEASRLYFGERNVKGMFEVLEPLHAMMERGPQTLKETSFNQAY
GRDLMEAQEWCRKYMKSGNVKDLTQAWDLYYHVFRRISGNGNGNAELVELEIKTLHG
VKTIRCTPDHPVYTKNRGYVRADELTDDDELVVAIENLYGDEVDGYFQGMEAKTYIGKL
KSRKIVSNEDTYDIQTSTHNFFANDILVHNSLAAEAYKKAIELDPNDALAWLLLGSVLEKL
KRLDEAAEAYKKAIELKPNDASAWKELGKVLEKLGRLDEAAKAYAEAIKLDPSDAEAAK
ELGKVLEKLGQLELAERAYQLAIELDPND

**GFP–6XGGS–FC1AN[T35]–NrdJ-1N$^{Cage}$–FKBP–CAAX**

SKGEELFTGVVPILVELDGDVNGYKFSVSGEGEGDATYGKLTLKFICTTGKLPVPWPTL
VTTLTYGVQCFSRYPDHMKRHDFFKSAMPEGYVQERTIFFKDDGNYKTRAEVKFEGD
TLVNRIELKGIDFKEDGNILGHKLEYNYNSHNVYIMADKQKNGIKANFKTRHNIEDGGVQ
LADHYQQNTPIGDDPVLLPDNHYLSTQSALSKDPNEKRDHMVILEFVTAAGITHGMDEL
YKGGSGGSGGSGGSKAKIGIVTVSDRASAGITADISGKAIILALNLYLTCLVGSSEIITRNY
GKTTIKEVVEIFDNDKNIQVLAFNTHTDNIEWAPIKAAQLTRPNAELVELEIDTLHGVKTIR
CTPDHPVYTKNRGYVRADELTDDDELVVAIENLYGDEVDGYFQGMEAETYIGKLKSRKI
VSNEDTYDIQTSTHNFFANDNSAGGVQVETISPGDGRTFPKRGQTCVVHYTGMLEDG
KKFDSSRDRNKPFKFMLGKQEVIRGWEEGVAQMSVGQRAKLTISPDYAYGATGHPGII
PPHATLVFDVELLKLEGSGSGSKKKKKKSKTKCVIM

**FRB–NrdJ-1C$^{Cage}$–FC1AC[T35]**

RVAILWHEMWHEGLEEASRLYFGERNVKGMFEVLEPLHAMMERGPQTLKETSFNQAY
GRDLMEAQEWCRKYMKSGNVKDLTQAWDLYYHVFRRISGNGNGNAELVELEIKTLHG
VKTIRCTPDHPVYTKNRGYVRADELTDDDELVVAIENLYGDEVDGYFQGMEAKTYIGKL
KSRKIVSNEDTYDIQTSTHNFFANDILVHNSEWEPIYQVIPDEQKVIERTLIKMADIQDCC

LIVTTGGTGPAKRDVTPEATEAVCDRMMPGFGELMRAESLKEVPTAILSRQTAGLRGD
SLIVNLPGDPASISDCLLAVFPAIPYCIDLMEGPYLECNEAMIKPFRPKAK

**GFP–6XGGS–FC1AN[D47]–NrdJ-1N$^{Cage}$–FKBP–CAAX**

SKGEELFTGVVPILVELDGDVNGYKFSVSGEGEGDATYGKLTLKFICTTGKLPVPWPTL
VTTLTYGVQCFSRYPDHMKRHDFFKSAMPEGYVQERTIFFKDDGNYKTRAEVKFEGD
TLVNRIELKGIDFKEDGNILGHKLEYNYNSHNVYIMADKQKNGIKANFKTRHNIEDGGVQ
LADHYQQNTPIGDDPVLLPDNHYLSTQSALSKDPNEKRDHMVILEFVTAAGITHGMDEL
YKGGSGGSGGSGGSGGSGGSSKAKIGIVTVSDRASAGITADISGKAIILALNLYLTSEW
EPIYQVIPDNPCCLVGSSEIITRNYGKTTIKEVVEIFDNDKNIQVLAFNTHTDNIEWAPIKA
AQLTRPNAELVELEIDTLHGVKTIRCTPDHPVYTKNRGYVRADELTDDDELVVAIENLYG
DEVDGYFQGMEAETYIGKLKSRKIVSNEDTYDIQTSTHNFFANDNSAGGVQVETISPG
DGRTFPKRGQTCVVHYTGMLEDGKKFDSSRDRNKPFKFMLGKQEVIRGWEEGVAQM
SVGQRAKLTISPDYAYGATGHPGIIPPHATLVFDVELLKLEGSGSGSKKKKKKSKTKCVI
M

**FRB–NrdJ-1C$^{Cage}$–FC1AC[D47]**

RVAILWHEMWHEGLEEASRLYFGERNVKGMFEVLEPLHAMMERGPQTLKETSFNQAY
GRDLMEAQEWCRKYMKSGNVKDLTQAWDLYYHVFRRISGNGNGNAELVELEIKTLHG
VKTIRCTPDHPVYTKNRGYVRADELTDDDELVVAIENLYGDEVDGYFQGMEAKTYIGKL
KSRKIVSNEDTYDIQTSTHNFFANDILVHNSEQKVIERTLIKMADIQDCCLIVTTGGTGPA
KRDVTPEATEAVCDRMMPGFGELMRAESLKEVPTAILSRQTAGLRGDSLIVNLPGDPA
SISDCLLAVFPAIPYCIDLMEGPYLECNEAMIKPFRPKAK

**GFP–6XGGS–FC1AN[G75]–NrdJ-1N$^{Cage}$–FKBP–CAAX**

SKGEELFTGVVPILVELDGDVNGYKFSVSGEGEGDATYGKLTLKFICTTGKLPVPWPTL
VTTLTYGVQCFSRYPDHMKRHDFFKSAMPEGYVQERTIFFKDDGNYKTRAEVKFEGD
TLVNRIELKGIDFKEDGNILGHKLEYNYNSHNVYIMADKQKNGIKANFKTRHNIEDGGVQ
LADHYQQNTPIGDDPVLLPDNHYLSTQSALSKDPNEKRDHMVILEFVTAAGITHGMDEL
YKGGSGGSGGSGGSGGSGGSSKAKIGIVTVSDRASAGITADISGKAIILALNLYLTSEW
EPIYQVIPDEQKVIERTLIKMADIQDCCLIVTTGGTGNPCCLVGSSEIITRNYGKTTIKEVV
EIFDNDKNIQVLAFNTHTDNIEWAPIKAAQLTRPNAELVELEIDTLHGVKTIRCTPDHPVY
TKNRGYVRADELTDDDELVVAIENLYGDEVDGYFQGMEAETYIGKLKSRKIVSNEDTYD
IQTSTHNFFANDNSAGGVQVETISPGDGRTFPKRGQTCVVHYTGMLEDGKKFDSSRD
RNKPFKFMLGKQEVIRGWEEGVAQMSVGQRAKLTISPDYAYGATGHPGIIPPHATLVFD
VELLKLEGSGSGSKKKKKKSKTKCVIM

**FRB–NrdJ-1C$^{Cage}$–FC1AC[G75]**

RVAILWHEMWHEGLEEASRLYFGERNVKGMFEVLEPLHAMMERGPQTLKETSFNQAY
GRDLMEAQEWCRKYMKSGNVKDLTQAWDLYYHVFRRISGNGNGNAELVELEIKTLHG

VKTIRCTPDHPVYTKNRGYVRADELTDDDELVVAIENLYGDEVDGYFQGMEAKTYIGKL
KSRKIVSNEDTYDIQTSTHNFFANDILVHNSPAKRDVTPEATEAVCDRMMPGFGELMRA
ESLKEVPTAILSRQTAGLRGDSLIVNLPGDPASISDCLLAVFPAIPYCIDLMEGPYLECNE
AMIKPFRPKAK

**GFP–6XGGS–FC1AN[R116]–NrdJ-1$N^{Cage}$–FKBP–CAAX**

SKGEELFTGVVPILVELDGDVNGYKFSVSGEGEGDATYGKLTLKFICTTGKLPVPWPTL
VTTLTYGVQCFSRYPDHMKRHDFFKSAMPEGYVQERTIFFKDDGNYKTRAEVKFEGD
TLVNRIELKGIDFKEDGNILGHKLEYNYNSHNVYIMADKQKNGIKANFKTRHNIEDGGVQ
LADHYQQNTPIGDDPVLLPDNHYLSTQSALSKDPNEKRDHMVILEFVTAAGITHGMDEL
YKGGSGGSGGSGGSGGSGGSSKAKIGIVTVSDRASAGITADISGKAIILALNLYLTSEW
EPIYQVIPDEQKVIERTLIKMADIQDCCLIVTTGGTGPAKRDVTPEATEAVCDRMMPGFG
ELMRAESLKEVPTAILSRNPCCLVGSSEIITRNYGKTTIKEVVEIFDNDKNIQVLAFNTHT
DNIEWAPIKAAQLTRPNAELVELEIDTLHGVKTIRCTPDHPVYTKNRGYVRADELTDDDE
LVVAIENLYGDEVDGYFQGMEAETYIGKLKSRKIVSNEDTYDIQTSTHNFFANDNSAGG
VQVETISPGDGRTFPKRGQTCVVHYTGMLEDGKKFDSSRDRNKPFKFMLGKQEVIRG
WEEGVAQMSVGQRAKLTISPDYAYGATGHPGIIPPHATLVFDVELLKLEGSGSGSKKKK
KKSKTKCVIM

**FRB–NrdJ-1$C^{Cage}$–FC1AC[R116]**

RVAILWHEMWHEGLEEASRLYFGERNVKGMFEVLEPLHAMMERGPQTLKETSFNQAY
GRDLMEAQEWCRKYMKSGNVKDLTQAWDLYYHVFRRISGNGNGNAELVELEIKTLHG
VKTIRCTPDHPVYTKNRGYVRADELTDDDELVVAIENLYGDEVDGYFQGMEAKTYIGKL
KSRKIVSNEDTYDIQTSTHNFFANDILVHNSQTAGLRGDSLIVNLPGDPASISDCLLAVFP
AIPYCIDLMEGPYLECNEAMIKPFRPKAK

**GFP–6XGGS–FC1AN[G132]–NrdJ-1$N^{Cage}$–FKBP–CAAX**

SKGEELFTGVVPILVELDGDVNGYKFSVSGEGEGDATYGKLTLKFICTTGKLPVPWPTL
VTTLTYGVQCFSRYPDHMKRHDFFKSAMPEGYVQERTIFFKDDGNYKTRAEVKFEGD
TLVNRIELKGIDFKEDGNILGHKLEYNYNSHNVYIMADKQKNGIKANFKTRHNIEDGGVQ
LADHYQQNTPIGDDPVLLPDNHYLSTQSALSKDPNEKRDHMVILEFVTAAGITHGMDEL
YKGGSGGSGGSGGSGGSGGSSKAKIGIVTVSDRASAGITADISGKAIILALNLYLTSEW
EPIYQVIPDEQKVIERTLIKMADIQDCCLIVTTGGTGPAKRDVTPEATEAVCDRMMPGFG
ELMRAESLKEVPTAILSRQTAGLRGDSLIVNLPGNPCCLVGSSEIITRNYGKTTIKEVVEI
FDNDKNIQVLAFNTHTDNIEWAPIKAAQLTRPNAELVELEIDTLHGVKTIRCTPDHPVYTK
NRGYVRADELTDDDELVVAIENLYGDEVDGYFQGMEAETYIGKLKSRKIVSNEDTYDIQ
TSTHNFFANDNSAGGVQVETISPGDGRTFPKRGQTCVVHYTGMLEDGKKFDSSRDRN
KPFKFMLGKQEVIRGWEEGVAQMSVGQRAKLTISPDYAYGATGHPGIIPPHATLVFDVE
LLKLEGSGSGSKKKKKKSKTKCVIM

**FRB–NrdJ-1$C^{Cage}$–FC1AC[G132]**

RVAILWHEMWHEGLEEASRLYFGERNVKGMFEVLEPLHAMMERGPQTLKETSFNQAY
GRDLMEAQEWCRKYMKSGNVKDLTQAWDLYYHVFRRISGNGNGNAELVELEIKTLHG
VKTIRCTPDHPVYTKNRGYVRADELTDDDELVVAIENLYGDEVDGYFQGMEAKTYIGKL
KSRKIVSNEDTYDIQTSTHNFFANDILVHNSDPASISDCLLAVFPAIPYCIDLMEGPYLEC
NEAMIKPFRPKAK

**BFP–6XGGS–FC1AN[T18]–NrdJ-1$N^{Cage}$–FHA1–CAAX**

MASELIKENMHMKLYMEGTVDNHHFKCTSEGEGKPYEGTQTMRIKVVEGGPLPFAFDI
LATSFLYGSKTFINHTQGIPDFFKQSFPEGFTWERVTTYEDGGVLTATQDTSLQDGCLIY
NVKIRGVNFTSNGPVMQKKTLGWEAFTETLYPADGGLEGRNDMALKLVGGSHLIANAK
TTYRSKKPAKNLKMPGVYYVDYRLERIKEANNETYVEQHEVAVARYCDLPSKLGHKLN
GGSGGSGGSGGSGGSGGSSKAKIGIVTVSDRASAGITCLVGSSEIITRNYGKTTIKEVV
EIFDNDKNIQVLAFNTHTDNIEWAPIKAAQLTRPNAELVELEIDTLHGVKTIRCTPDHPVY
TKNRGYVRADELTDDDELVVAIENLYGDEVDGYFQGMEAETYIGKLKSRKIVSNEDTYD
IQTSTHNFFANDNSAGKFSQEQIGENIVCRVICTTGQIPIRDLSADISQVLKEKRSIKKVW
TFGRNPACDYHLGNISRLSNKHFQILLGEDGNLLLNDISTNGTWLNGQKVEKNSNQLLS
QGDEITVGVGVESDILSLVIFINDKFKQCLEQNKVDRGSGSGSKKKKKKSKTKCVIM

### Supplementary Tables

#### Table S1. The identities of compounds within the custom library

| No. | Compound | No. | Compound |
| --- | --- | --- | --- |
| 1 | Carbachol | 52 | AZD1283 |
| 2 | Trospium chloride | 53 | Ifenprodil Tartrate |
| 3 | Azilsartan | 54 | Diphenylpyraline hydrochloride |
| 4 | Propantheline bromide | 55 | Tizanidine hydrochloride |
| 5 | Osthole | 56 | Procaine |
| 6 | Ritodrine hydrochloride | 57 | Aliskiren |
| 7 | PD 123319 ditrifluoroacetate | 58 | Irbesartan |
| 8 | Bethanechol chloride | 59 | Reboxetine mesylate |
| 9 | Mirabegron | 60 | Ki16425 |
| 10 | Histamine Phosphate | 61 | Amodiaquine dihydrochloride dihydrate |
| 11 | Salbutamol hemisulfate | 62 | NBQX |
| 12 | Angiotensin II human | 63 | Olmesartan |
| 13 | Isoprenaline hydrochloride | 64 | TRIA-662 |
| 14 | Acetylcholine iodide | 65 | Betaxolol hydrochloride |
| 15 | Azilsartan Medoxomil | 66 | Benzethonium chloride |
| 16 | Salbutamol | 67 | Nicotinamide |
| 17 | Pilocarpine Hydrochloride | 68 | PHTPP |
| 18 | Terbutaline Sulfate | 69 | Estropipate |
| 19 | EPI-001 | 70 | Roxatidine Acetate hydrochloride |
| 20 | EHT 1864 2HCl | 71 | Azaperone |
| 21 | Vismodegib | 72 | Fenspiride hydrochloride |
| 22 | Mecamylamine hydrochloride | 73 | Naftopidil |
| 23 | 5-Iodotubercidin | 74 | Idalopirdine Hydrochloride |
| 24 | Clozapine | 75 | Etonogestrel |
| 25 | Phenylephrine | 76 | Naloxone hydrochloride |
| 26 | Irsogladine | 77 | CID 2011756 |
| 27 | Tropicamide | 78 | Nicergoline |
| 28 | Pregnenolone | 79 | Pyridostigmine bromide |
| 29 | Ozagrel hydrochloride | 80 | Evodiamine |
| 30 | Nitenpyram | 81 | Ziprasidone hydrochloride |
| 31 | Bemegride | 82 | Venlafaxine hydrochloride |
| 32 | Mepyramine maleate | 83 | Maprotiline hydrochloride |
| 33 | Tolterodine tartrate | 84 | Neostigmine methyl sulfate |
| 34 | ABT-702 dihydrochloride | 85 | Tetrahydrozoline hydrochloride |
| 35 | BW-A 78U | 86 | Betamethasone |
| 36 | BQCA | 87 | Sacubitril |
| 37 | Naltrexone hydrochloride | 88 | Cisatracurium besylate |
| 38 | PD 123319 | 89 | Cetirizine dihydrochloride |
| 39 | Choline chloride | 90 | Amiodarone hydrochloride |
| 40 | Alosetron hydrochloride | 91 | Triamcinolone |
| 41 | Bosentan | 92 | Risperidone |
| 42 | Pralidoxime Chloride | 93 | Dapoxetine hydrochloride |
| 43 | Indacaterol maleate | 94 | Sarpogrelate hydrochloride |
| 44 | PNU-120596 | 95 | MPTP hydrochloride |
| 45 | DL-Adrenalin | 96 | Paroxetine hydrochloride |
| 46 | Mavorixafor | 97 | Isosorbide dinitrate |
| 47 | Carteolol hydrochloride | 98 | Tranilast |
| 48 | Decamethonium bromide | 99 | Racanisodamine |
| 49 | Bestatin | 100 | Betamethasone valerate |
| 50 | Carbetapentane citrate | 101 | Quinapril hydrochloride |
| 51 | Cyclobenzaprine hydrochloride | 102 | Lycorine hydrochloride |

### Table S1 continued

| No. | Compound | No. | Compound |
| --- | --- | --- | --- |
| 103 | Betahistine mesylate | 153 | WAY-100635 |
| 104 | Brimonidine Tartrate | 154 | Suramin Sodium Salt |
| 105 | BMS-833923 | 155 | Esmolol hydrochloride |
| 106 | Sulpiride | 156 | Astragaloside IV |
| 107 | Paliperidone | 157 | Epiandrosterone |
| 108 | Alcaftadine | 158 | 5-Methoxytryptamine |
| 109 | Pancuronium dibromide | 159 | Phloretin |
| 110 | Nicotinamide N-oxide | 160 | Lificiguat |
| 111 | Tiotropium bromide | 161 | p-Hydroxycinnamic acid |
| 112 | Atracurium besylate | 162 | Hydrocortisone |
| 113 | Ipratropium Bromide | 163 | Betahistine dihydrochloride |
| 114 | Pentostatin | 164 | Sotrastaurin |
| 115 | Myricitrin | 165 | Ingenol |
| 116 | Citric acid | 166 | Opaganib |
| 117 | Estriol | 167 | Tryptamine |
| 118 | Tripelennamine hydrochloride | 168 | Ro-3306 |
| 119 | Piceatannol | 169 | Rivastigmine |
| 120 | Icatibant Acetate | 170 | Cytisinicline |
| 121 | Allantoin | 171 | Ginkgolide A |
| 122 | Clomipramine hydrochloride | 172 | Ethynodiol diacetate |
| 123 | Candesartan | 173 | Netupitant |
| 124 | Dicyclomine hydrochloride | 174 | Candesartan Cilexetil |
| 125 | Ferulic acid sodium | 175 | Metoprolol tartrate |
| 126 | Ethisterone | 176 | Doxepin hydrochloride |
| 127 | Lafutidine | 177 | Gabapentin |
| 128 | Pizotifen | 178 | L-Lysine hydrochloride |
| 129 | Zafirlukast | 179 | Citicoline |
| 130 | Blonanserin | 180 | L-Glutamic acid monosodium salt |
| 131 | ADL-5859 | 181 | Gabapentin hydrochloride |
| 132 | Kynurenic acid | 182 | Aminophylline |
| 133 | Acetylcholine chloride | 183 | Lisinopril dihydrate |
| 134 | Clomiphene citrate | 184 | O-Phospho-L-serine |
| 135 | PF3274167 | 185 | Acamprosate calcium |
| 136 | CX516 | 186 | Plerixafor octahydrochloride |
| 137 | Scopolamine | 187 | Pemirolast potassium |
| 138 | MK 0893 | 188 | Angiotensin (1-7) |
| 139 | Rotundine | 189 | γ-Aminobutyric acid |
| 140 | AM095 | 190 | Nedaplatin |
| 141 | Darifenacin hydrobromide | 191 | L-Glutamine |
| 142 | AR 231453 | 192 | L-Lysine |
| 143 | Pindolol | 193 | Eprazinone dihydrochloride |
| 144 | (S)-Timolol Maleate | 194 | Methylene Blue |
| 145 | Decanoic Acid | 195 | Miltefosine |
| 146 | (-)-Dizocilpine maleate | 196 | D-glutamine |
| 147 | Sotalol hydrochloride | 197 | (R)-baclofen |
| 148 | NMDA | 198 | Lithium carbonate |
| 149 | Endoxifen (Z-isomer) | 199 | L-Glutamic acid |
| 150 | Biperiden Hydrochloride | 200 | L-DOPA |
| 151 | NSC 23766 trihydrochloride | 201 | ProstaglandinE2 |
| 152 | ZCL278 | | |

### Supplementary Figures

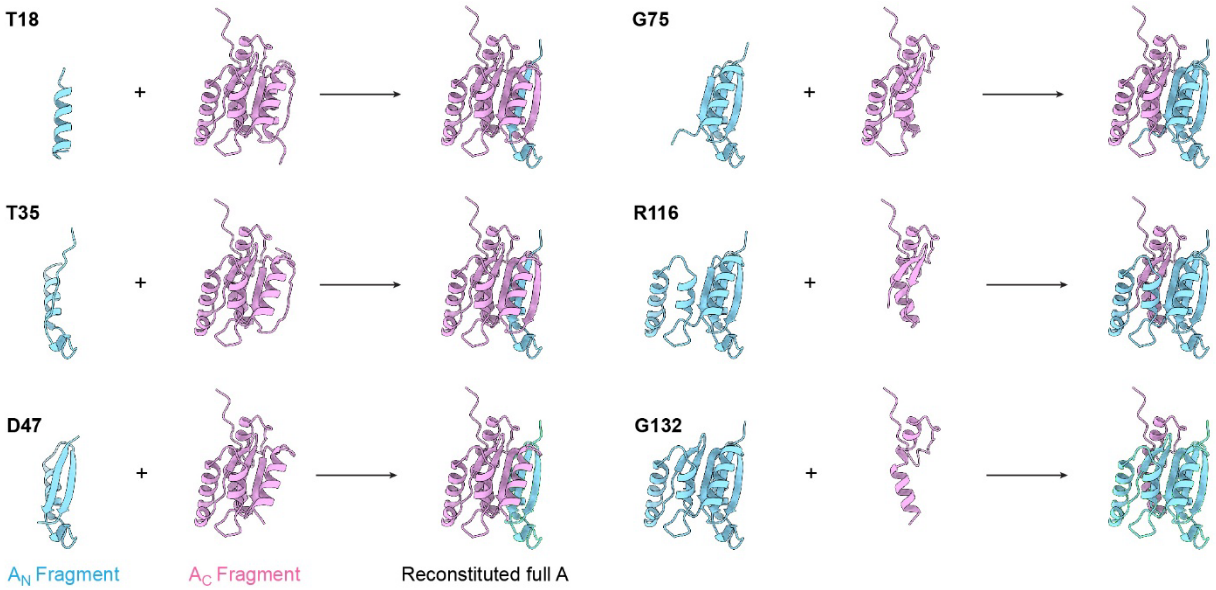


**Fig. S1| Structure prediction of FC1A split fragments for different variants and their reconstitution.** AlphaFold3 prediction of T18, T35, D47, G75, R116, and G132 FC1A split variants for SPLITR construction.

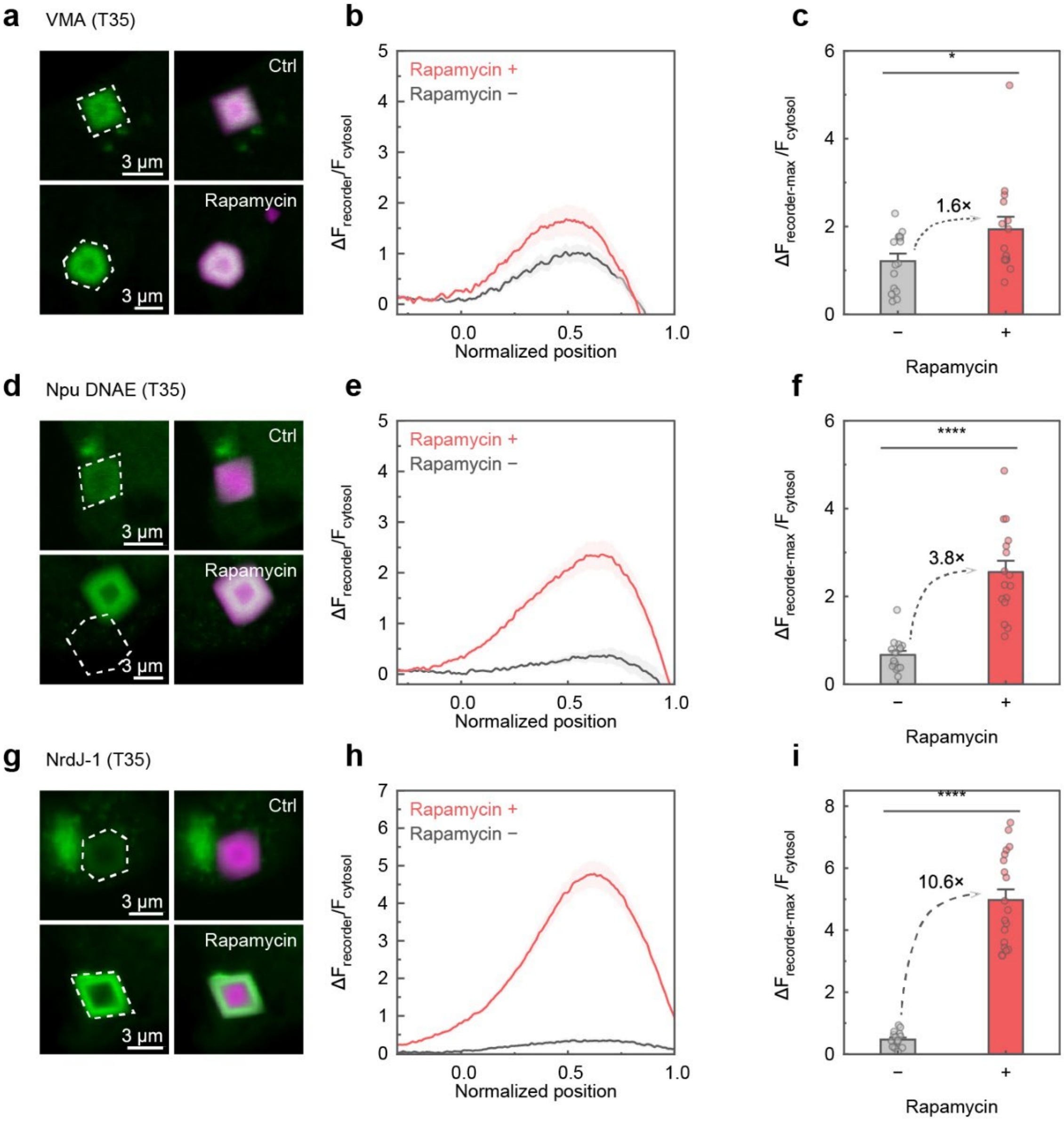


**Fig. S2 | Comparison of alternative inteins for SPLITR construction.** Constructs incorporating VMA, Npu DNAE, or NrdJ-1 based proximity-mediated inteins were evaluated using the T35 reporter split site. **a,d,g,** Representative fluorescence images under control conditions or following rapamycin treatment for VMA (**a**), Npu DNAE (**d**), and NrdJ-1 (**g**). Scale bars, 3 μm. **b,e,h,** Corresponding fluorescence profiles plotted against normalized position, with reporter fluorescence normalized to cytosolic fluorescence ($\Delta F_{GEMINI}/F_{cytosol}$). Red and grey indicate rapamycin-treated and control conditions, respectively. $*P < 0.05$; $****P < 0.0001$. Solid lines (**b,e,h**) and bars (**c,f,i**): mean; shaded areas and error bars: SEM.

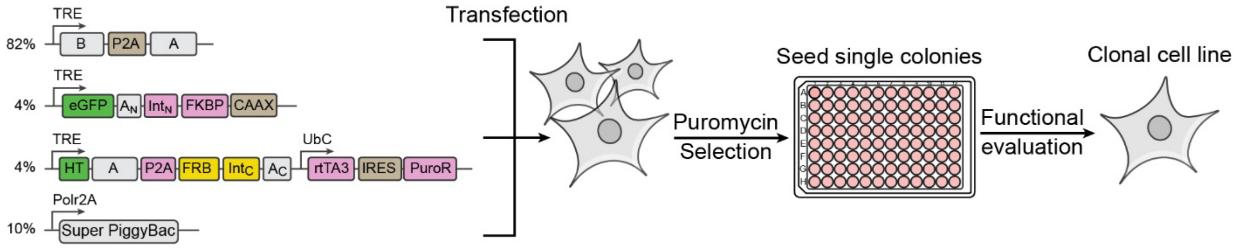



**Fig. S3 | Procedures to establish FKBP-FRB based mSPLITR clonal HEK293T cell line.** Plasmids encoding blank, timestamp, mSPLITR, and Super PiggyBac transposase were co-transfected at the designated ratio. Cells underwent puromycin antibiotic selection, single colony seeding, and functional evaluation to identify the clonal cell line used in this study.

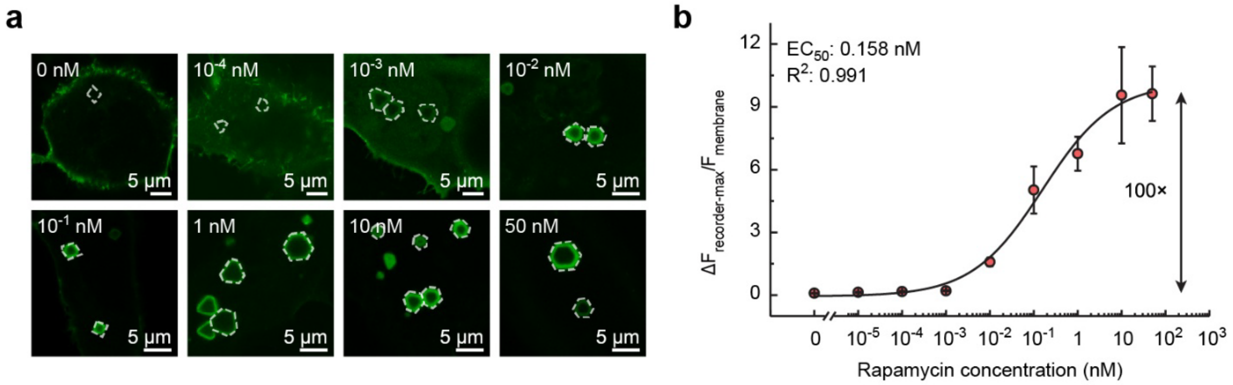


**Fig. S4| mSPLITR rapamycin dose response in HeLa cells. a,** Representative fluorescence images of rapamycin-responsive mSPLITR recorders in HeLa cells at various rapamycin concentrations. Dashed outlines indicate recorders. Scale bars, 5 µm. **b,** Rapamycin dose response of the recorded GFP signal, with a fitted half-maximal effective concentration (EC50) of 0.158 nM and a 100-fold dynamic range. Circles: mean; error bars: SEM.

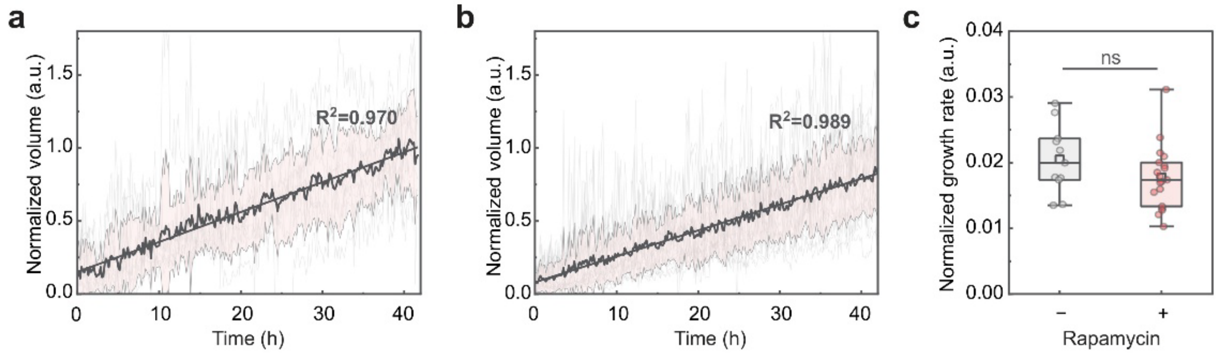


**Fig. S5 | Impact of rapamycin stimulation on recorder growth. a,b,** Normalized recorder volume as a function of time without (**a**) and with (**b**) stimulation with 100 nM rapamycin. Individual trajectories and population traces are shown. Population traces: mean; shaded areas: s.d.. **c,** Comparison of normalized recorder growth rates without (−) and with (+) rapamycin. Not significant (ns), $P \geq 0.05$. Box bounds: the 25th/75th percentiles; whiskers: minimum/maximum; center lines: median; open squares: mean; dots: individual recorder particles.

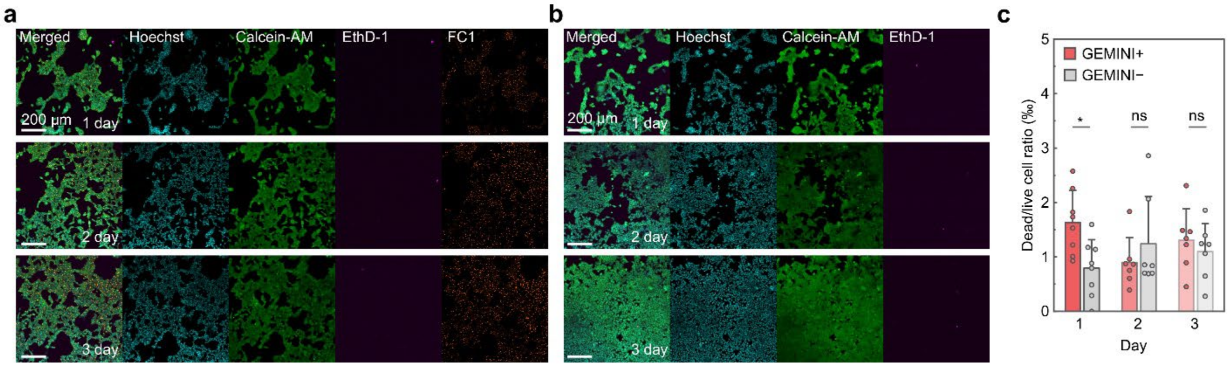


**Fig. S6| Cell viability test of the rapamycin-responsive mSPLITR cell line. a,b,** Representative fluorescence images from cell viability test of rapamycin-responsive mSPLITR cell line with (**a**) and without (**b**) the induction of recorder expression. Images show merged channels and individual Hoechst, calcein-AM and ethidium homodimer-1 (EthD-1) channels; the recorder channel is additionally shown in a. Scale bars, 200 µm. **c,** Dead/live cell ratios for groups with and without recorder expression at the indicated days, expressed in per mille (‰). Statistical comparisons are indicated above each pair of groups. Not significant (ns), $P \geq 0.05$; *$P < 0.05$. Bars: mean; error bars: s.d..

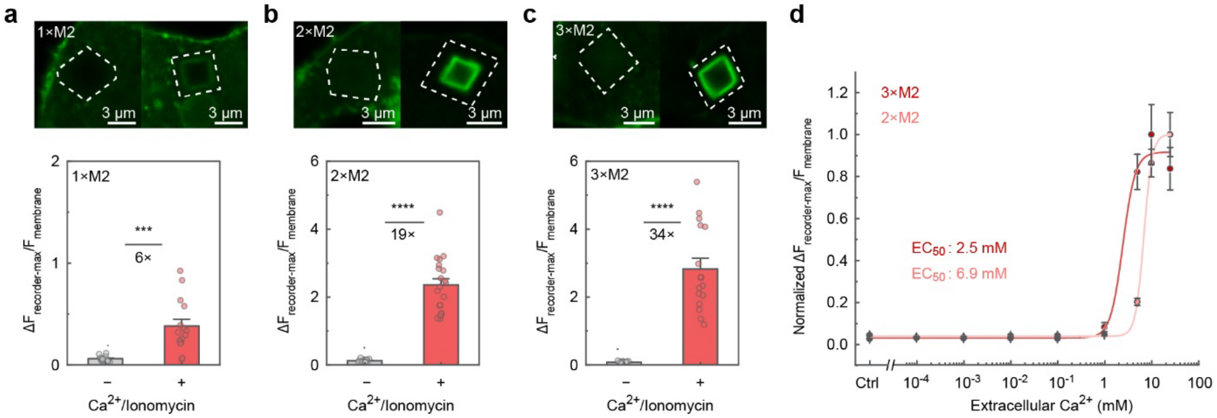


**Fig. S7| Effect of M2 tandem copy number on $Ca^{2+}$ recording. a–c,** Representative fluorescence images (top) and quantification of membrane-normalized recorder fluorescence (bottom) for mSPLITR-Ca containing one (**a**), two (**b**) or three (**c**) tandem copies of the CaM-binding peptide M2, without (−) or with (+) $Ca^{2+}$/ionomycin stimulation. Dashed outlines indicate recorders. Scale bars, 3 µm. **d,** Extracellular $Ca^{2+}$ dose responses for the two-copy and three-copy M2 variants, normalized to their respective response ranges. Bars (**a–c**) and circles (**d**): mean; error bars: SEM. ***$P < 0.001$; ****$P < 0.0001$.

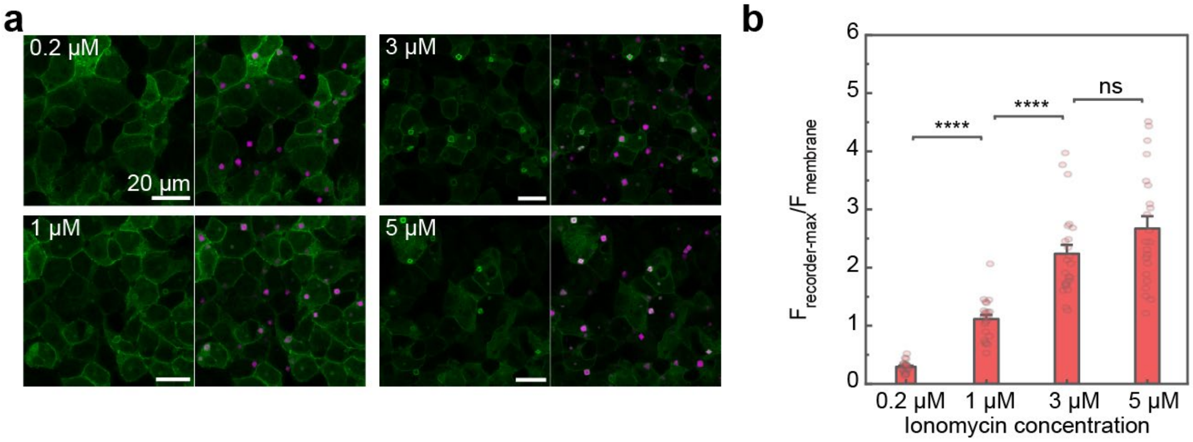


**Fig. S8| Dependence of mSPLITR-Ca recording on ionomycin concentration. a,** Representative fluorescence images from the $Ca^{2+}$ recorder experiment at ionomycin concentrations of 0.2, 1, 3 and 5 µM. Green: mSPLITR-Ca reporter; Magenta: recorders. Scale bars, 20 µm. **b,** Quantification of the recorded signal at various ionomycin concentrations. Statistical comparisons between adjacent concentrations are indicated. Not significant (ns), $P \geq 0.05$; ****$P < 0.0001$. An extracellular $Ca^{2+}$ concentration of 10 mM was used in these tests. The test utilized the mSPLITR-Ca (2×M13) cloncal cell line. Bars: mean; error bars: SEM.

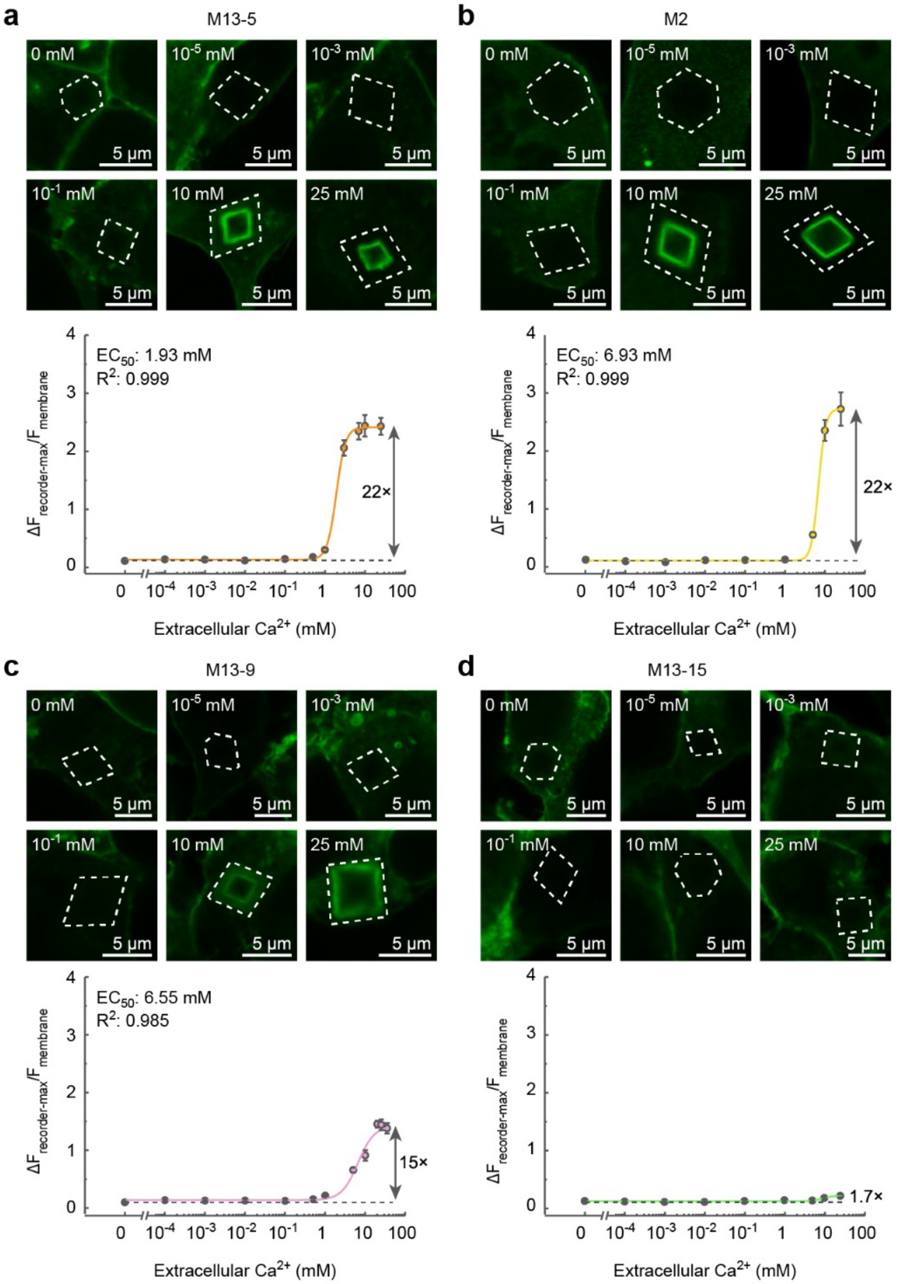


**Fig. S9| $Ca^{2+}$ dose responses of alternative CaM binding peptides. a–d,** Representative fluorescence images at various extracellular $Ca^{2+}$ level (top) and extracellular $Ca^{2+}$ dose responses (bottom) for mSPLITR-Ca constructed using M13-5 (**a**), M2 (**b**), M13-9 (**c**) or M13-15 (**d**). Recorded fluorescence is normalized to membrane fluorescence. Dashed outlines indicate recorders. Scale bars, 5 µm. Circles: mean; error bars: SEM.

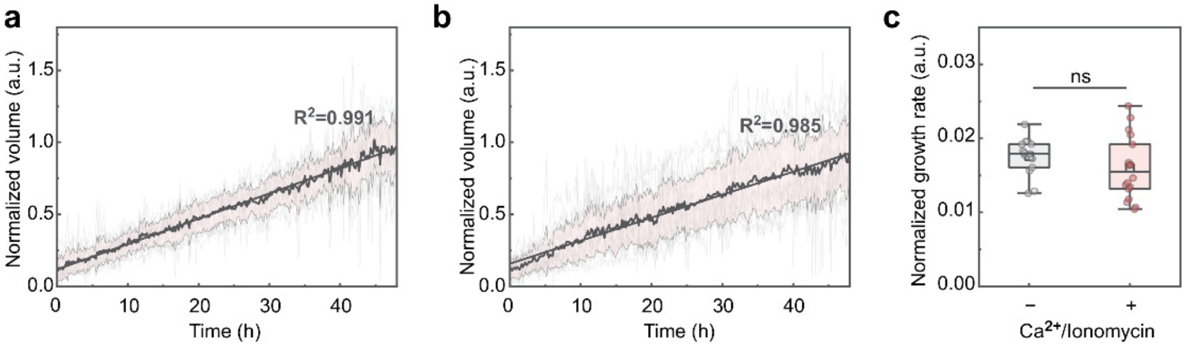


**Fig. S10| Impact of $Ca^{2+}$/ionomycin stimulation on recorder growth. a,b,** Normalized recorder volume as a function of time without (a) and with (b) $Ca^{2+}$/ionomycin stimulation. Individual trajectories and population traces are shown. Population traces: mean; shaded areas: s.d.. **c,** Comparison of normalized recorder growth rates without (−) and with (+) $Ca^{2+}$/ionomycin. Not significant (ns), $P \geq 0.05$. The test utilized the mSPLITR-Ca (2×M13) cloncal cell line. Box bounds: the 25th/75th percentiles; whiskers: minimum/maximum; center lines: median; open squares: mean.

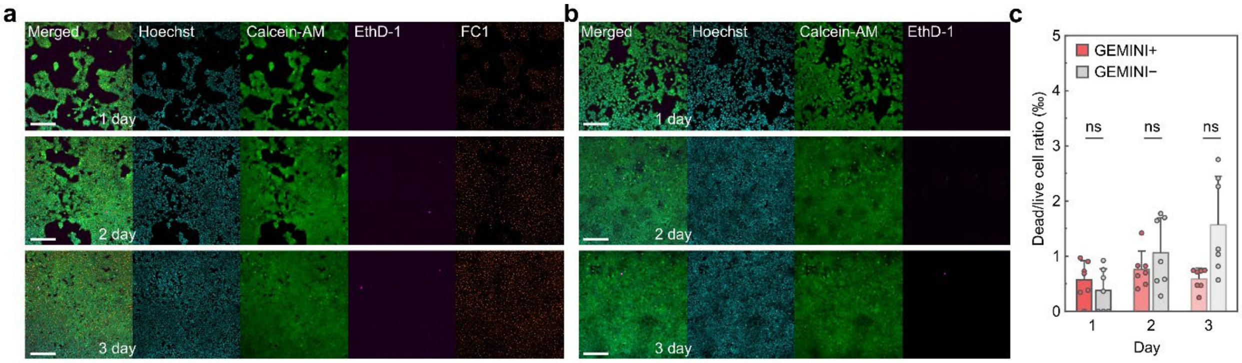


**Fig. S11| Cell viability test of the mSPLITR-Ca cell line. a,b,** Representative fluorescence images from cell viability test of the mSPLITR-Ca (2×M13) cell line with (**a**) and without (**b**) the induction of recorder expression. Images show merged channels and individual Hoechst, calcein-AM and ethidium homodimer-1 (EthD-1) channels; the recorder channel is additionally shown in a. **c,** Dead/live cell ratios for groups with and without recorder expression at the indicated days, expressed in per mille (‰). Not significant (ns), $P \geq 0.05$. Bars: mean; error bars: s.d..

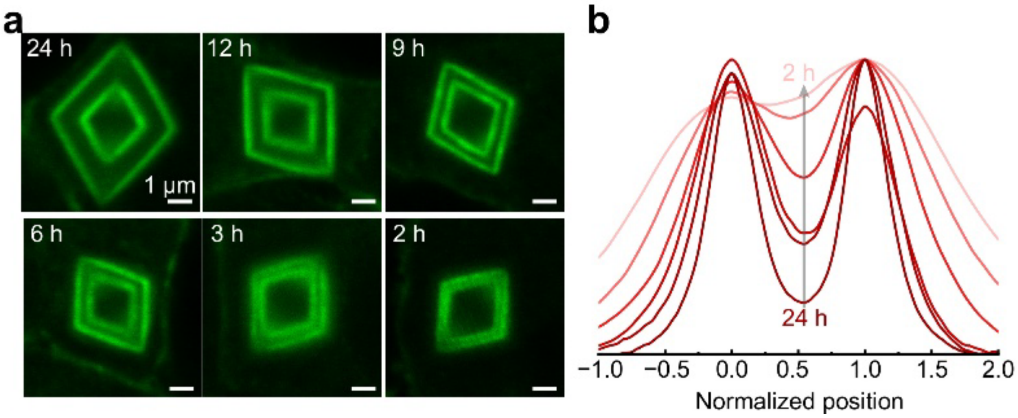


**Fig. S12| mSPLITR-Ca Reporting two $Ca^{2+}$ stimulation events with various intervals.** **a,** Representative fluorescence images of mSPLITR-Ca (2×M13) reporting two $Ca^{2+}$ stimulation events at the indicated intervals of 24, 12, 9, 6, 3, or 2 h. Scale bars, 1 µm. **b,** Mean normalized fluorescence profiles showing the trend of peak separability at various intervals. The color gradient indicates the interval between stimulation events, from 24 h to 2 h.

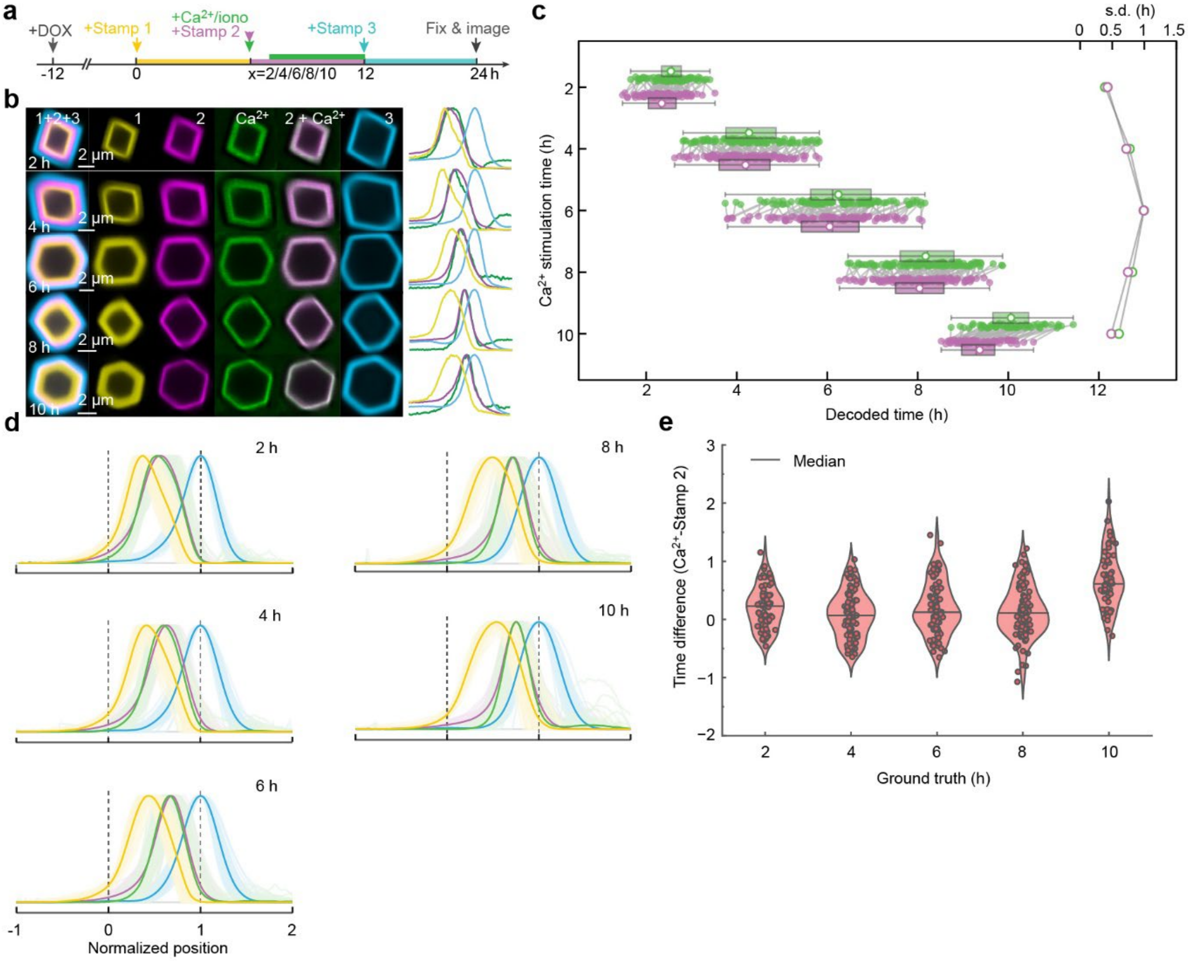


**Fig. S13 | Temporal decoding of $Ca^{2+}$ stimulation with M2 based mSPLITR-Ca. a,** Experimental procedure for recording $Ca^{2+}$ stimulation onset using the M2-based mSPLITR-Ca. A cloncal HEK293T cell line was established for the study. DOX was added at $t = -12$ h to induce recorder growth. Timestamps #1 and #3 were applied at $t = 0$ h and 12 h, respectively, while $Ca^{2+}$/ionomycin together with stamp #2 were introduced at $t = 2$, 4, 6, 8 or 10 h. Cells were fixed and imaged at $t = 24$ h. **b,** Representative fluorescence images and corresponding profiles of recorders reporting various stimulation onsets. Individual timestamp and $Ca^{2+}$ reporter channels are shown alongside merged views. Scale bars, 2 μm. **c,** Decoded times (bottom x axis) and s.d. (top x axis) for the $Ca^{2+}$ reporter (green) and stamp #2 (magenta), plotted against $Ca^{2+}$ stimulation timing. Box bounds: the 25th/75th percentiles; whiskers: min/max; center lines: median; open circles within boxes: mean. **d,** Overlaid normalized fluorescence profiles of the timestamp and $Ca^{2+}$ reporter channels for each onset group. **e,** Violin plot showing distributions of the difference between decoded GFP and paired stamp #2 times for each onset group. Horizontal lines: median; dots: individual recorders; violin width: distribution density.

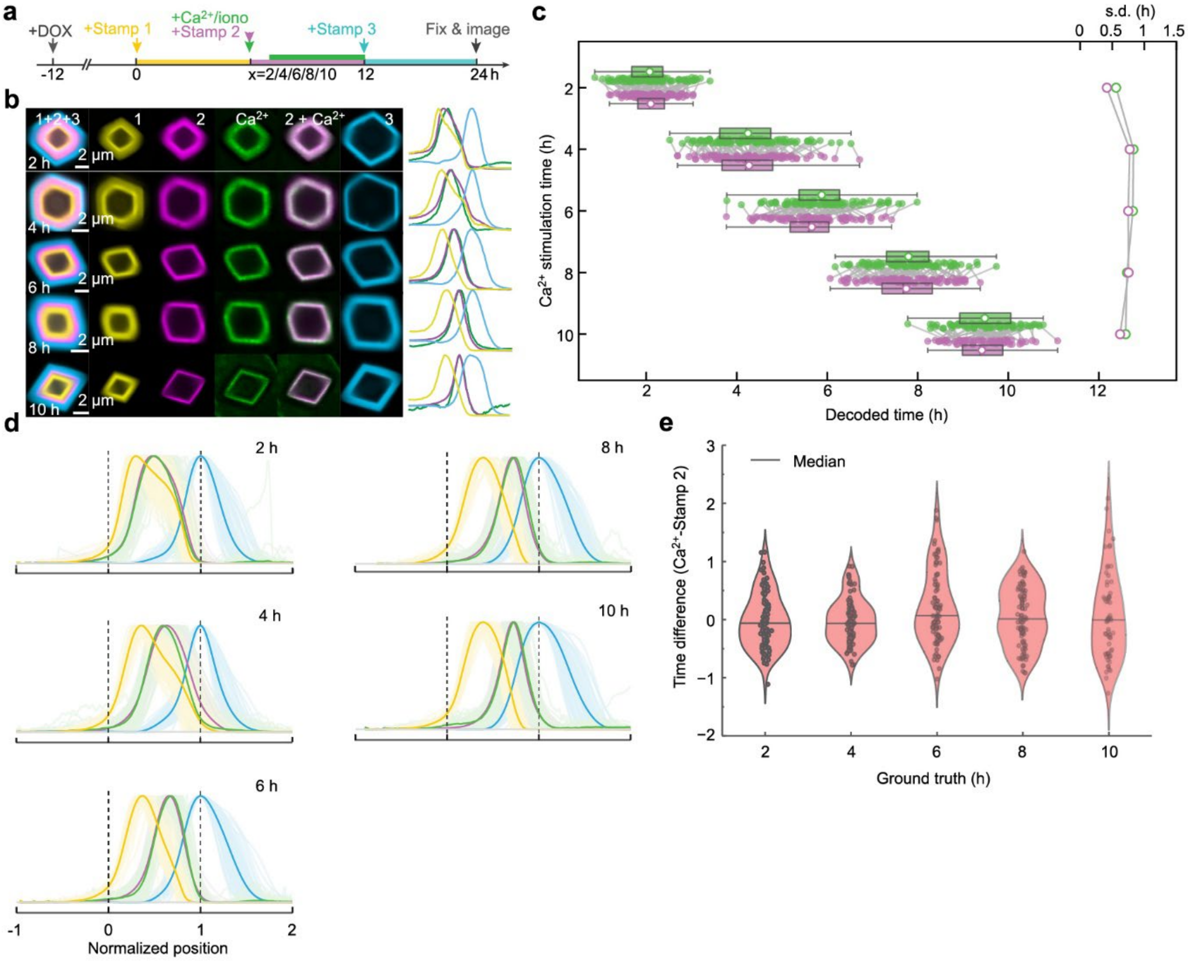



**Fig. S14| Temporal decoding of $Ca^{2+}$ stimulation with mSPLITR-Ca (2×M13) in B16-F10 cells.** **a,** Experimental procedure for recording $Ca^{2+}$ stimulation onset using mSPLITR-Ca (2×M13) in B16-F10 cells. DOX was added at t = −12 h to induce recorder growth. Timestamps #1 and #3 were applied at t = 0 h and 12 h, respectively, while $Ca^{2+}$ (5 mM)/ionomycin (3 μM) together with stamp #2 were introduced at t = 2, 4, 6, 8 or 10 h. Cells were fixed and imaged at t = 24 h. **b,** Representative fluorescence images and corresponding profiles of recorders reporting various stimulation onsets. Individual timestamp and $Ca^{2+}$ reporter channels are shown alongside merged views. Scale bars, 2 μm. **c,** Decoded times (bottom x axis) and s.d. (top x axis) for the $Ca^{2+}$ reporter (green) and stamp #2 (magenta), plotted against $Ca^{2+}$ stimulation timing. Box bounds: the 25th/75th percentiles; whiskers: min/max; center lines: median; open circles within boxes: mean. Solid lines: mean; shaded areas: SEM. **d,** Overlaid normalized fluorescence profiles of the timestamp and $Ca^{2+}$ reporter channels for each onset group. **e,** Violin plot showing distributions of the difference between decoded GFP and paired stamp #2 times for each onset group. Horizontal lines: median; violin width: distribution density.

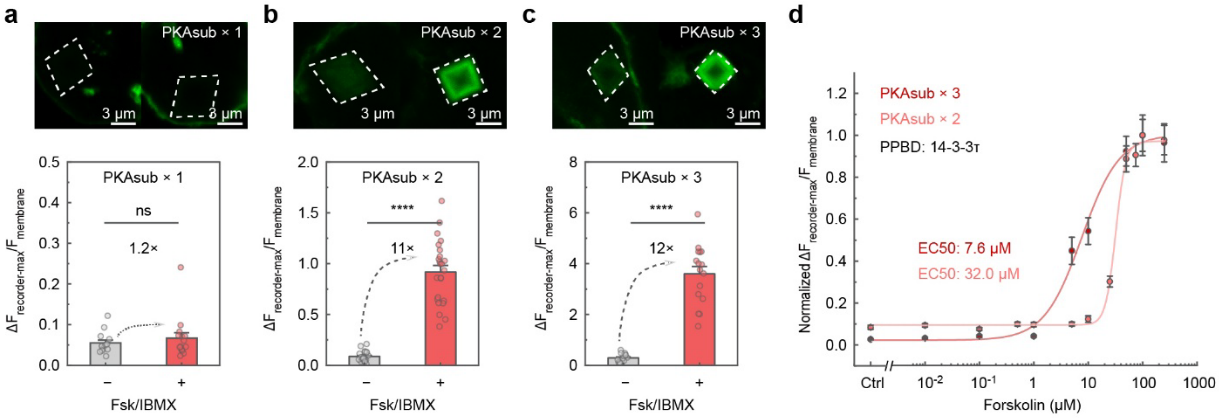


**Fig. S15| Effect of PKA substrate tandem copy number on PKA recording. a–c,** Representative fluorescence images (top) and quantification of membrane-normalized recorder fluorescence (bottom) for mSPLITR-PKA containing one (**a**), two (**b**) or three (**c**) tandem copies of the PKA substrate peptide, without (−) or with (+) forskolin/IBMX stimulation. Dashed outlines indicate recorders. Scale bars, 3 µm. **d,** Forskolin dose responses for the two-copy and three-copy substrate variants using the 14-3-3τ phosphopeptide-binding domain (PPBD), normalized to their respective response ranges. Not significant (ns), $P \geq 0.05$; ****$P < 0.0001$. Bars (**a–c**) and circles (**d**): mean; error bars: SEM.

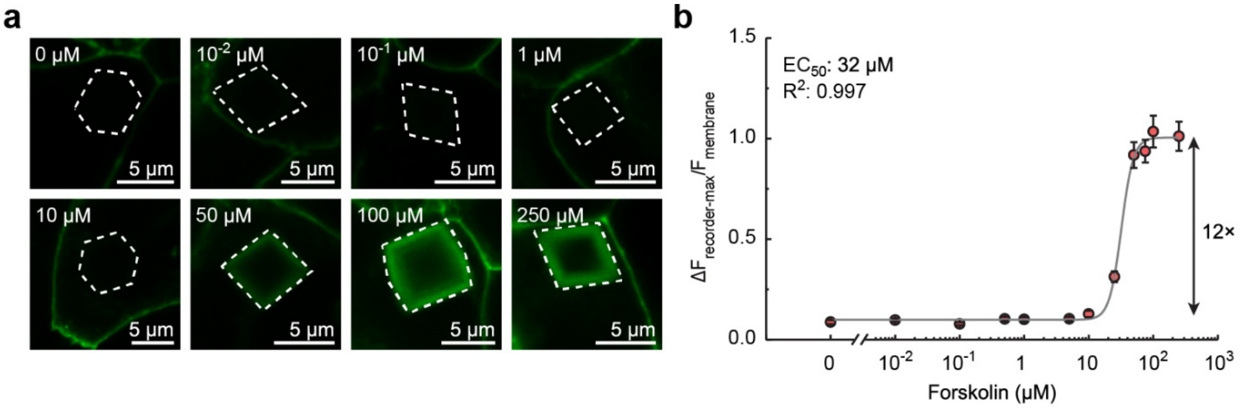


**Fig. S16| Forskolin dose response of mSPLITR-PKA (2×PKAsub) using a 14-3-3τ. a,** Representative fluorescence images of mSPLITR-PKA constructed using a 14-3-3τ PPBD at various forskolin concentrations. Dashed outlines indicate recorders. Scale bars, 5 μm. **b,** Forskolin dose response of the recorded GFP signal, with a fitted half-maximal effective concentration ($EC_{50}$) of 32 μM and a 12-fold dynamic range. Circles: mean; error bars: SEM.

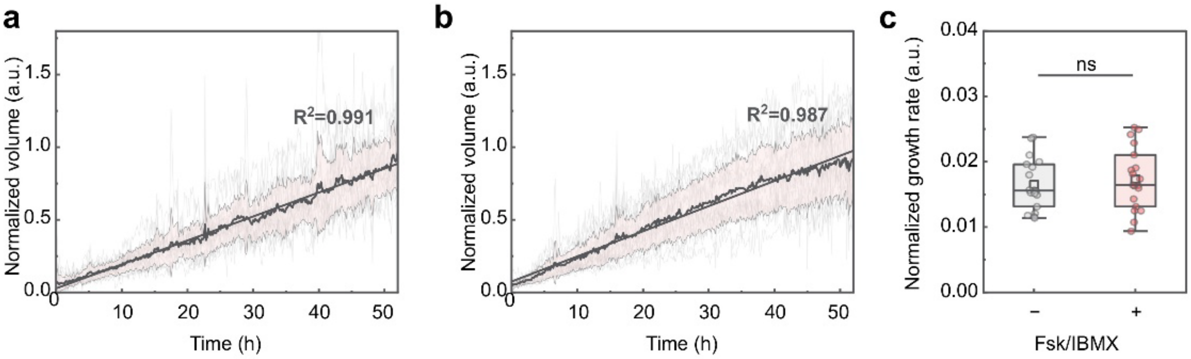


**Fig. S17| Impact of forskolin/IBMX stimulation on recorder growth.** **a,b,** Normalized recorder volume as a function of time without (**a**) and with (**b**) forskolin/IBMX stimulation. Individual trajectories and population traces are shown. Population traces: mean; shaded areas: s.d.. **c,** Comparison of normalized recorder growth rates without (−) and with (+) forskolin/IBMX. Not significant (ns), $P \geq 0.05$. The test utilized the mSPLITR-PKA (2×PKAsub) cloncal cell line. Box bounds: the 25th/75th percentiles; whiskers: minimum/maximum; center lines: median; open squares: mean.

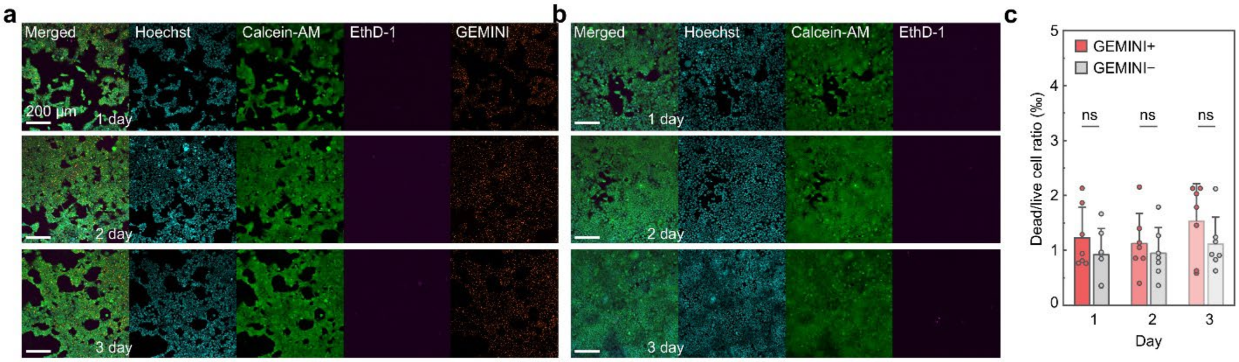


**Fig. S18| Cell viability test of the mSPLITR-PKA (2×PKAsub) cell line. a,b,** Representative fluorescence images from cell viability test of the mSPLITR-PKA cell line with (**a**) and without (**b**) the induction of recorder expression. Images show merged channels and individual Hoechst, calcein-AM and ethidium homodimer-1 (EthD-1) channels; the recorder channel is additionally shown in a. Scale bars, 200 μm. **c,** Dead/live cell ratios for groups with and without recorder expression at the indicated days, expressed in per mille (‰). Not significant (ns), $P \geq 0.05$. Bars: mean; error bars: s.d..

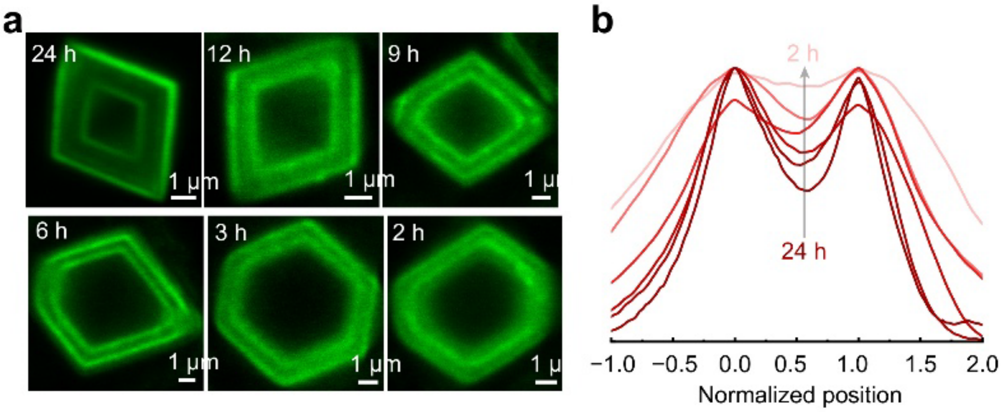


**Fig. S19| mSPLITR-PKA (2×PKAsub) reporting two PKA stimulation events with various intervals. a,** Representative fluorescence images of mSPLITR-PKA reporting two PKA stimulation events at the indicated intervals of 24, 12, 9, 6, 3, or 2 h. Scale bars, 1 µm. **b,** Mean normalized fluorescence profiles showing the trend of peak separability at various intervals. The color gradient indicates the interval between stimulation events, from 24 h to 2 h.

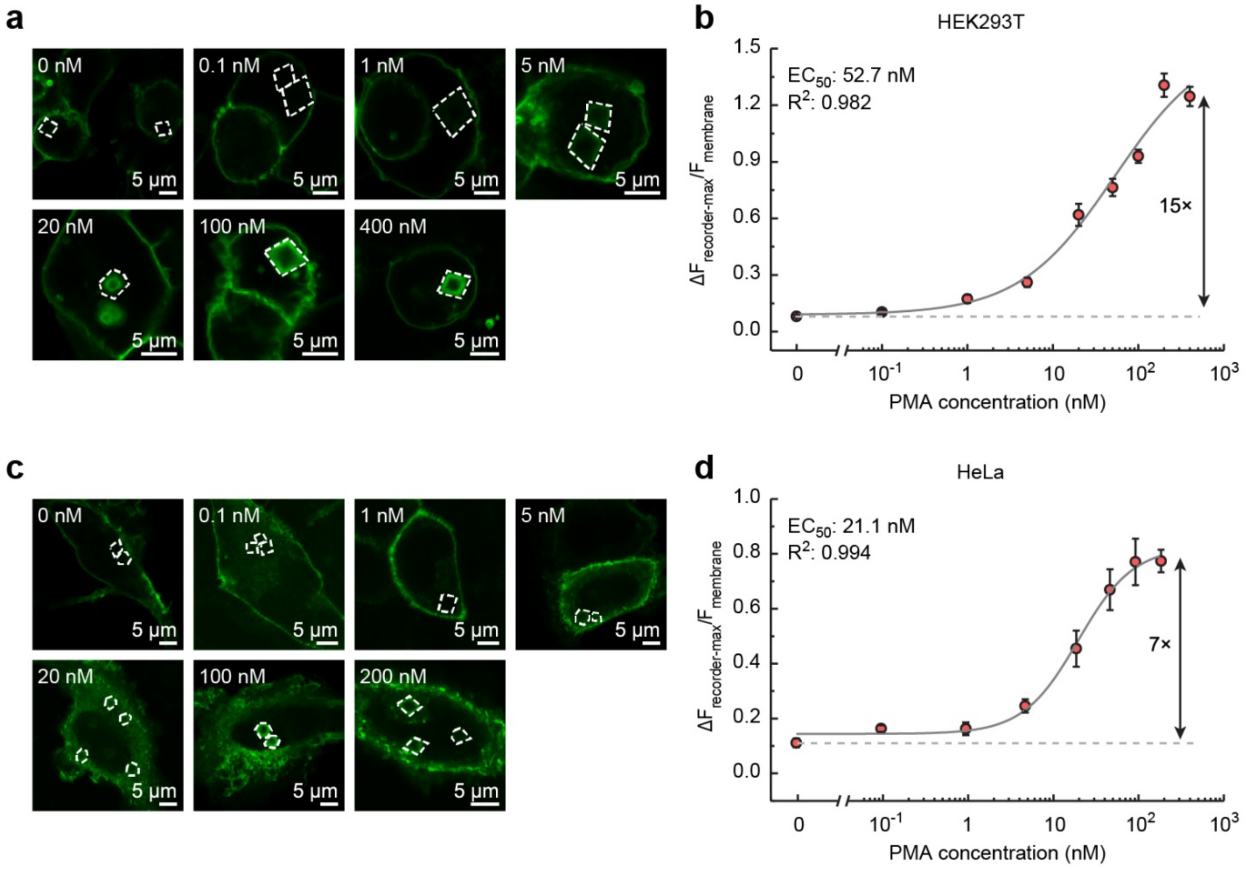


**Fig. S20| PMA dose responses of mSPLITR-PKC (2×PKCsub) using a 14-3-3τ PPBD.** **a,c,** Representative fluorescence images of mSPLITR-PKC constructed using a 14-3-3τ PPBD at various PMA concentrations in HEK293T (a) and HeLa (c) cells. Dashed outlines indicate recorders. Scale bars, 5 μm. **b,d,** PMA dose responses of the recorded GFP signal in HEK293T (**b**) and HeLa (**d**) cells, with fitted $EC_{50}$ of 52.7 nM and 21.1 nM and dynamic ranges of 15-fold and 7-fold, respectively. Circles: mean; error bars: SEM.

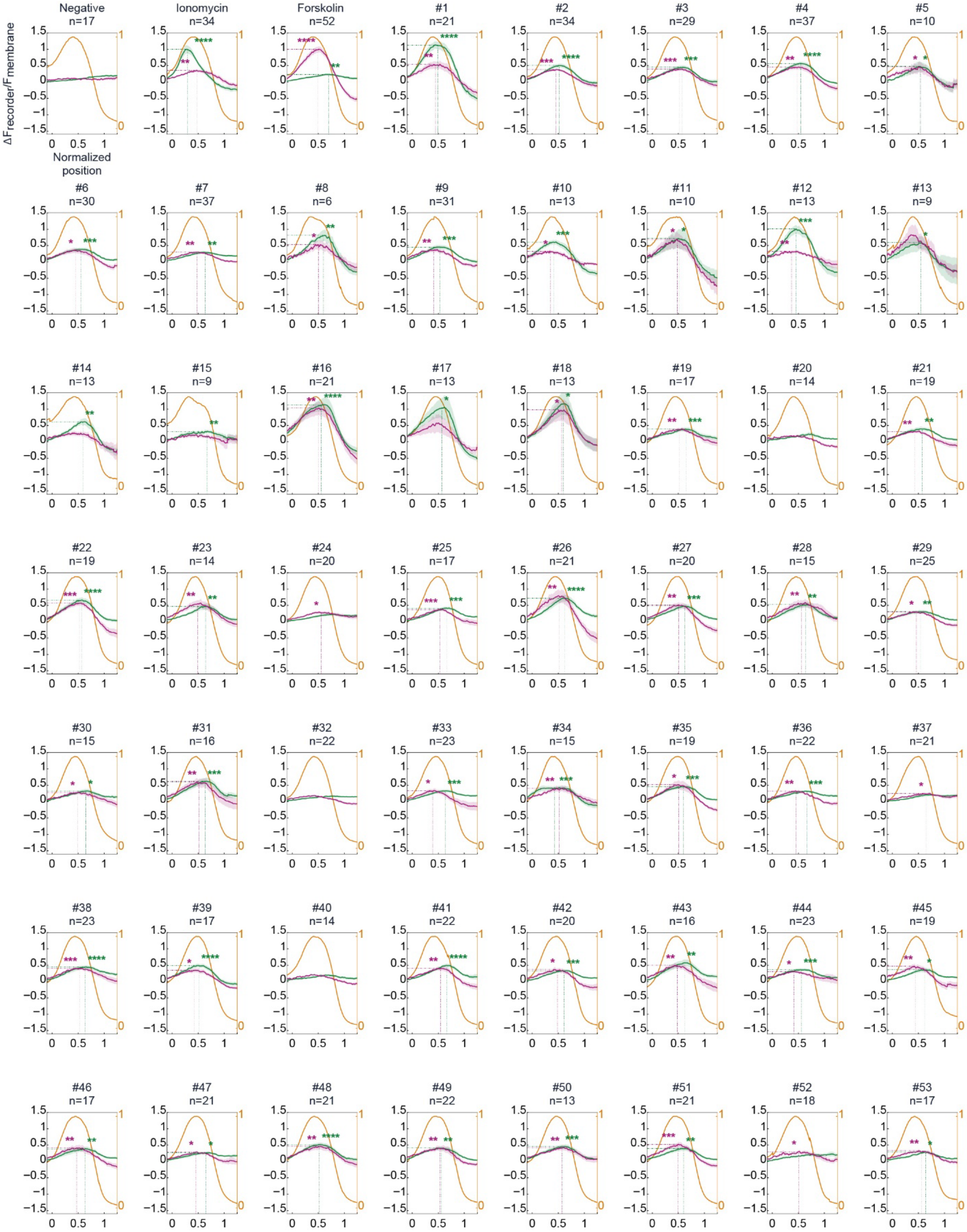


**Fig. S21| Mean normalized profiles of scalable compound screening using mSPLITR-Ca/PKA.** Profiles of negative control, positive controls, and compounds 1-53 are shown. Orange: timestamp; Green: $Ca^{2+}$ recording; Magenta: PKA recording. The number of recorder particles included in obtaining the mean profiles are labeled on the top of each plot. Shaded areas: SEM. Solid lines: mean. Asterisks indicate responses greater than the negative control in the corresponding recording channel, with Benjamini–Hochberg-adjusted P values: *$P < 0.05$; **$P < 0.01$; ***$P < 0.001$; ****$P < 0.0001$. Non-significant responses are not marked.

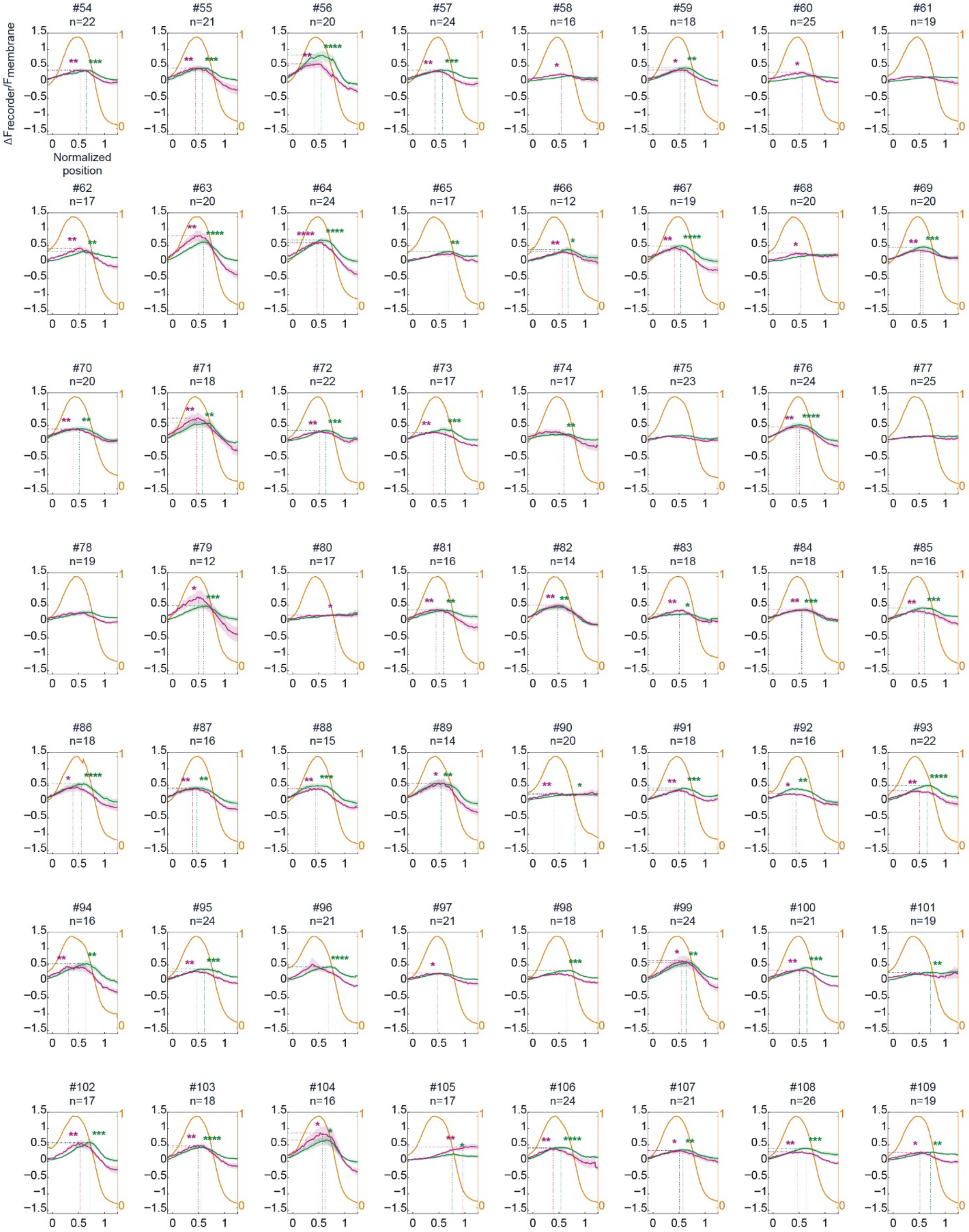


**Fig. S22| (Continued) Mean normalized profiles of scalable compound screening using mSPLITR-Ca/PKA.** Profiles of compounds 54-109 are shown. The number of recorder particles included in obtaining the mean profiles are labeled on the top of each plot. Orange: timestamp; Green: $Ca^{2+}$ recording; Magenta: PKA recording. Shaded areas: SEM. Solid lines: mean. Asterisks indicate responses greater than the negative control in the corresponding recording channel, with Benjamini–Hochberg-adjusted P values: *$P < 0.05$; **$P < 0.01$; ***$P < 0.001$; ****$P < 0.0001$. Non-significant responses are not marked.

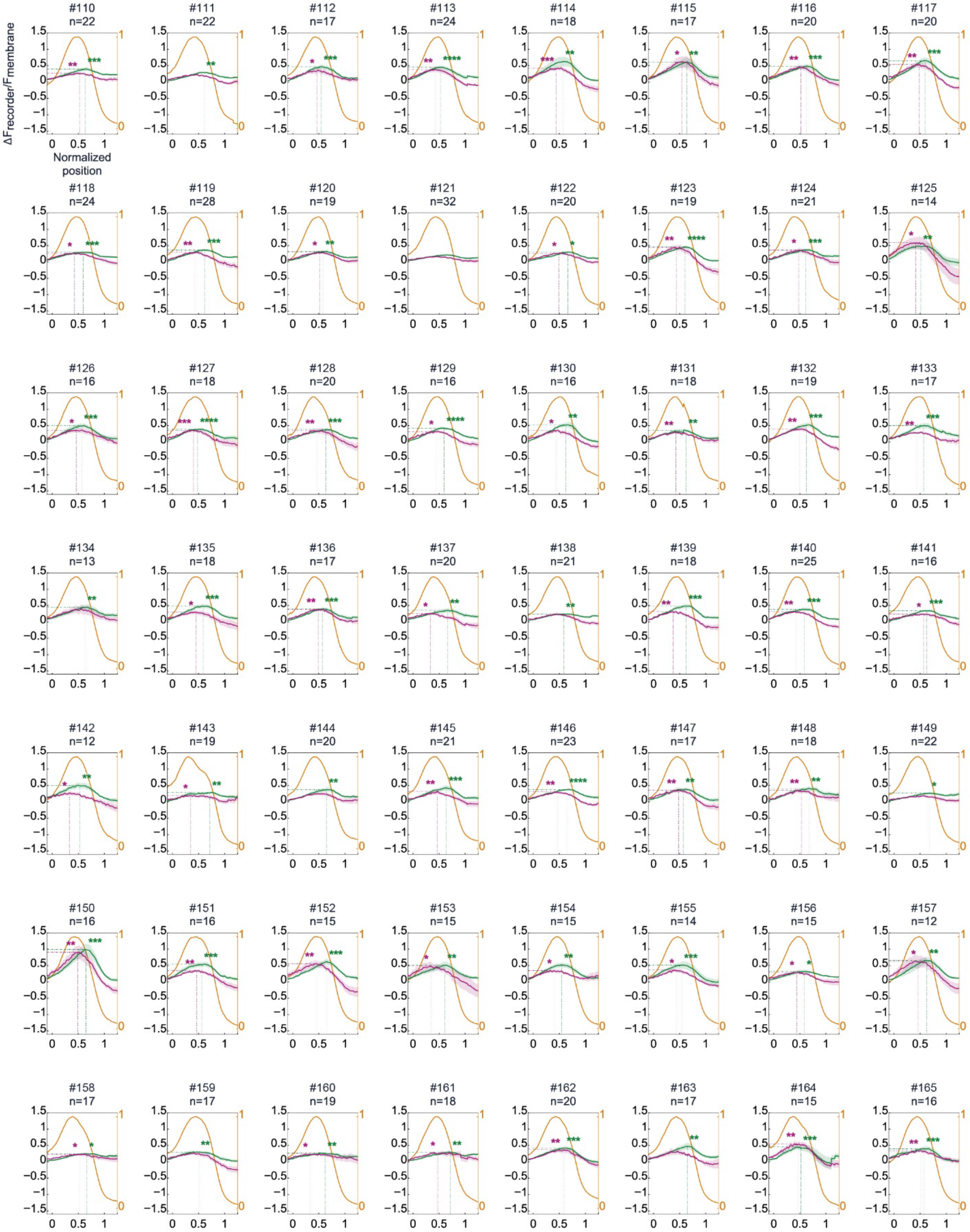


**Fig. S23| (Continued) Mean normalized profiles of scalable compound screening using mSPLITR-Ca/PKA.** Profiles of compounds 110-165 are shown. The number of recorder particles included in obtaining the mean profiles are labeled on the top of each plot. Orange: timestamp; Green: $Ca^{2+}$ recording; Magenta: PKA recording. Shaded areas: SEM. Solid lines: mean. Asterisks indicate responses greater than the negative control in the corresponding recording channel, with Benjamini–Hochberg-adjusted P values: $*P < 0.05$; $**P < 0.01$; $***P < 0.001$; $****P < 0.0001$. Non-significant responses are not marked.

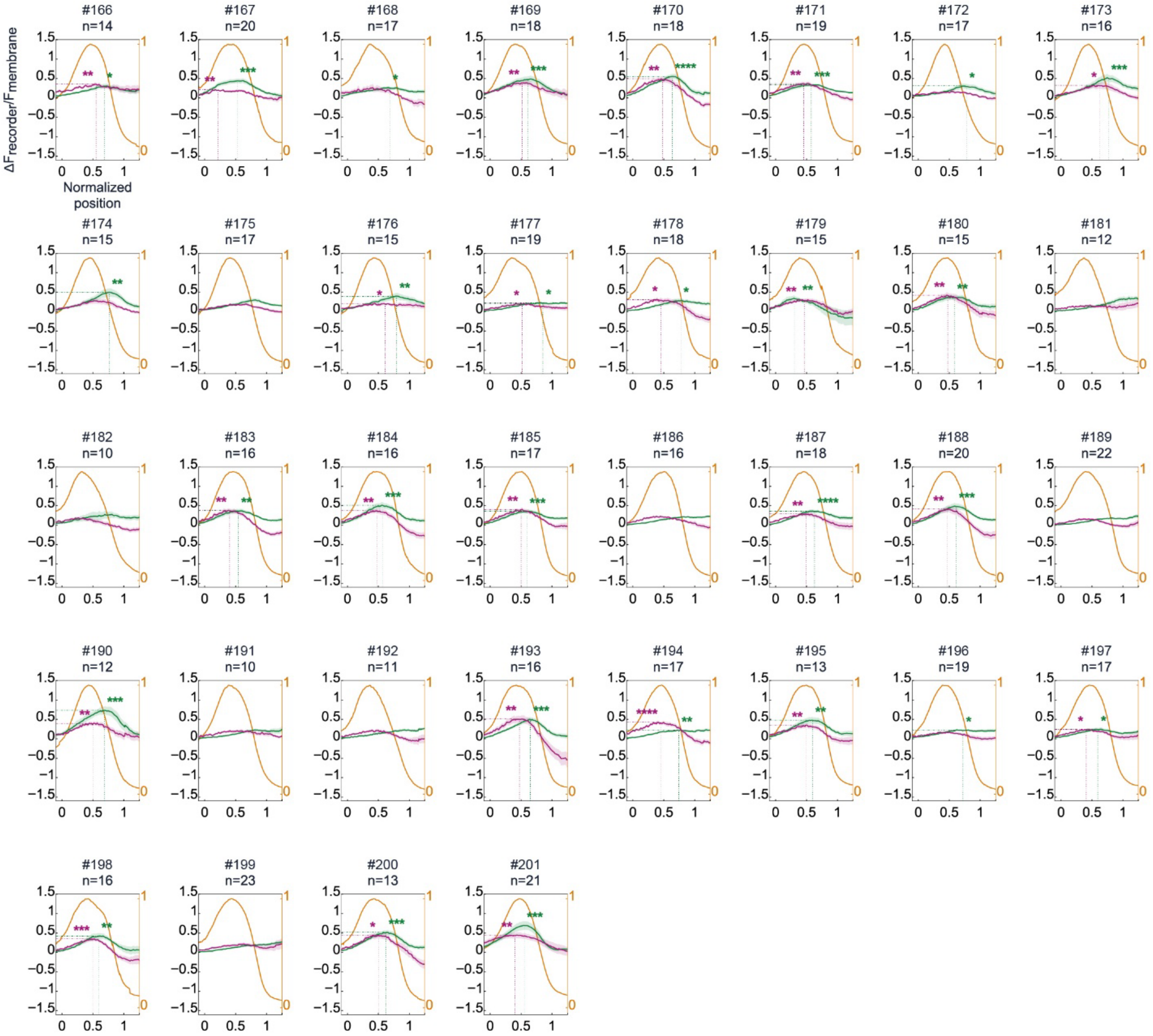


**Fig. S24| (Continued) Mean normalized profiles of scalable compound screening using mSPLITR-Ca/PKA.** Profiles of compounds 166-201 are shown. The number of recorder particles included in obtaining the mean profiles are labeled on the top of each plot. Orange: timestamp; Green: $Ca^{2+}$ recording; Magenta: PKA recording. Shaded areas: SEM. Solid lines: mean. Asterisks indicate responses greater than the negative control in the corresponding recording channel, with Benjamini–Hochberg-adjusted P values: $*P < 0.05$; $**P < 0.01$; $***P < 0.001$; $****P < 0.0001$. Non-significant responses are not marked.
